# Disentangling coevolutionary signals of alternative protein folds with Potts mixture models

**DOI:** 10.64898/2026.12.26.774657

**Authors:** John Drohan, Christine Wong, Xinqiang Ding

## Abstract

Direct coupling analysis fits a single Potts model to a protein family’s sequence alignment, presuming that one fold constrains every sequence. Fold-switching proteins, and families whose subfamilies adopt different folds, violate this premise because their alignments superimpose the couplings of multiple folds. Here we introduce the Potts mixture model, which disentangles superimposed couplings and ranks each sequence by its relative fit to the components. After validating the model on simulated alignments, where it separates components that differ only in their couplings, we apply it to two fold-switching proteins, KaiB and RfaH. For KaiB, the model disentangles the couplings of its two folds. Clusters of sequences ranked by their component preference drive the MSA Transformer and AlphaFold2 to the corresponding fold, a signal that random subsets of the same depth or sequences matched in similarity to the query do not reproduce. For RfaH, whose alignment also contains the single-fold NusG subfamily, the components separate the two subfamilies, and clusters of ranked sequences drive AlphaFold2 to multiple folds, including one that agrees with a transient state observed by NMR. Potts mixture models thus offer a coevolution-aware way to resolve alternative folds hidden in sequence alignments.

## Introduction

When two residues are in contact in a protein’s structure, a mutation at one is often compensated by a mutation at the other during evolution to maintain that contact, so their amino acid identities covary across the homologous sequences of the protein family. Such covariations between pairs of residues are called evolutionary couplings. These evolutionary couplings, recorded in the family’s multiple sequence alignment (MSA), are useful for predicting protein residue contacts and structures. Direct coupling analysis (DCA) infers them by fitting a Potts model to the MSA, with field parameters capturing the amino acid preferences at each position and coupling parameters capturing the dependencies between pairs of positions^1–8^. The most strongly coupled pairs have been shown to be reliable predictors of residue contacts.

DCA presumes that a single fold constrains every sequence in the family, so it fits a single set of fields and couplings to the entire alignment. However, there are cases where sequences in a protein family MSA adopt different folds, so the MSA superimposes the couplings of multiple folds, which violates this presumption. One example is fold-switching proteins. Within the MSA of a fold-switching protein family, different sequences can adopt different folds, and there are also sequences that can interconvert between distinct folds^9–15^. Their folds often differ by more than local unfolding or hinge motion and could have an entire segment change its secondary structure, so the contact maps of their folds differ significantly. In addition, different subfamilies of a protein family can adopt different folds^16^, so the MSA of the family also superimposes the couplings of multiple folds. In both cases, because each fold would impose its own contacts, their MSAs carry superimposed sets of couplings^17–23^. Fitting a single Potts model on such an MSA would average the couplings of multiple folds, which may obscure the couplings of each.

Fold-switching proteins also challenge structure prediction. AlphaFold2 (AF2)^24^ usually predicts a single fold from the full MSA of a protein^25^, and alternative folds have been obtained by supplying it with subsets of the MSA instead. Reducing the depth of the input MSA by random subsampling diversifies its predictions^26–28^, and AF-Cluster, which clusters the MSA by sequence similarity, yields alternative folds of fold-switching proteins such as KaiB from some of its clusters^29^. Because shallow random subsets can also yield these alternative folds, it has been debated whether such clusters carry coevolutionary signals of the alternative folds or mainly reduce the depth of the input^30,31^. Because clustering by sequence similarity alone does not consider couplings, it is not designed to separate sequences by the couplings they carry.

Here we present the Potts mixture model, which can separate the couplings of multiple folds from an MSA. It describes an MSA as a mixture of Potts models, each with its own fields and couplings, fitted to a protein family’s MSA without prior assignment of sequences to components. Each component is expected to capture the amino acid preferences and couplings of one fold. As a probabilistic generative model of sequences^32,33^, the Potts mixture model assigns to each sequence a component preference score that quantifies its relative fit to the two components based on both its site composition and its evolutionary coupling pattern. When the components correspond to different folds, this score can be used to cluster the sequences of an MSA into groups of sequences that are enriched in the couplings of specific folds. Although the Potts mixture model can be applied to any number of components, we focus on two-component models because most known fold-switching proteins interconvert between two folds. Potts mixture models were previously used to explore the sequence-fold relationship of the GA and GB binding domains of protein G^34,35^, but they were obtained by combining two Potts models fitted independently to sequences labelled by fold, and thus cannot be used to cluster sequences or to disentangle the couplings of multiple folds from an MSA without prior knowledge of the folds of its sequences.

We first validated the model on simulated MSAs that superimpose two sets of couplings. The validation shows that the model can separate the superimposed couplings, accurately recover the generating parameters and assign each sequence to its correct component. We then applied it to two fold-switching proteins, KaiB and RfaH. For KaiB, the two components separate the couplings of its two states, and clusters of sequences ranked by the component preference score drive both the MSA Transformer^36^ and AF2 to the corresponding state. Controls show that the signal of these clusters cannot be reproduced by random subsets of the same depth and is not explained by identity to the query. Compared with clustering by independent-site models, the couplings refine which sequences enter the clusters and keep the clusters informative at larger sizes. For RfaH, the two components instead separate the RfaH subfamily, whose C-terminal domain adopts two folds, from the NusG subfamily, whose C-terminal domain adopts only one of them. Clusters of the RfaH MSA also lead AF2 to a third fold that agrees in secondary structure and chemical shifts with a transient state of the isolated C-terminal domain observed by NMR. Together, these results show that the Potts mixture model can disentangle the coevolutionary signals of alternative folds when the alignment contains sequences that favor each fold.

## Results

### Potts mixture models

The Potts mixture model generalizes the Potts model by modeling the MSA of a protein family as a mixture of Potts models, so that different components can capture different folds. Here we first review the Potts model^37,38^ and then introduce the mixture. Let **x** = (*x*_1_, *x*_2_, …, *x*_*L*_) denote an aligned sequence of length *L*, where each residue *x*_*i*_ is drawn from an alphabet *A* of *q* = 21 symbols (20 amino acids and a gap). The Potts model assigns each sequence the energy

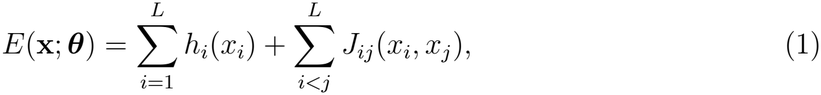

where the fields *h*_*i*_(*x*_*i*_) capture the amino acid preferences at position *i*, the couplings *J*_*ij*_(*x*_*i*_, *x*_*j*_) capture the evolutionary coupling between positions *i* and *j*, and ***θ*** = {*h*_*i*_, *J*_*ij*_} collects all parameters. The probability of a sequence then follows the Boltzmann distribution

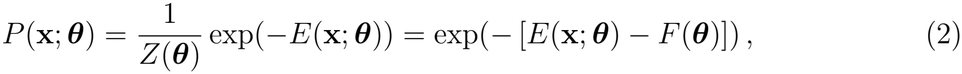

where *Z*(***θ***) = ∑_**x**_ exp(−*E*(**x**; ***θ***)) is the partition function and *F* (***θ***) = − log *Z*(***θ***) is the free energy. The Potts mixture model assigns a probability to each sequence **x** as a weighted sum of the probabilities assigned by its component Potts models,

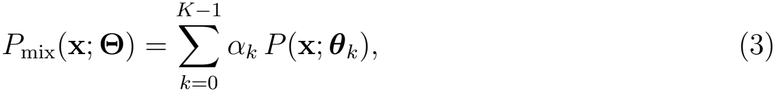

where *K* is the number of components, the mixture weights *α*_*k*_ ≥ 0 sum to one, and each component *k* is a Potts model with its own fields and couplings 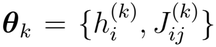, so that 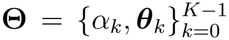 collects all parameters. Throughout this work we use two components (*K* = 2), labelled 0 and 1. We infer **Θ** from the MSA without prior assignment of sequences to components using the expectation–maximization (EM) gradient algorithm^39,40^, which maximizes the likelihood of the MSA (Methods). After fitting, the two-component Potts mixture model yields two sets of coupling matrices, 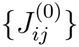 and 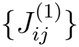, which are intended to capture the couplings of two folds.

### Coevolution-aware sequence clustering

Besides yielding two sets of couplings, the fitted mixture model provides a principled basis for clustering sequences by their relative fit to the two components. By Bayes’ rule, the posterior probabilities that sequence **x** is generated by components 0 and 1 are

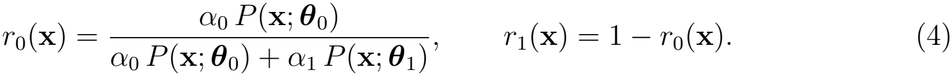

We define the effective energy of **x** under component *k* as

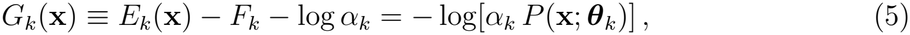

where *E*_*k*_(**x**) ≡ *E*(**x**; ***θ***_*k*_) and *F*_*k*_ ≡ *F* (***θ***_*k*_). Unlike the energy *E*_*k*_(**x**), *G*_*k*_(**x**) includes the free energy and the mixture weight, which makes it directly comparable across components. The posterior probabilities of a sequence **x** then depend only on the difference Δ(**x**) in effective energy between the two components,

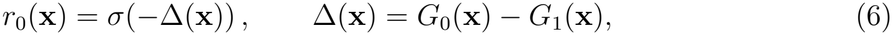

where *σ*(*t*) = 1*/*(1 + *e*^−*t*^) is the logistic function. This difference Δ(**x**) is the log posterior odds log(*r*_1_(**x**)*/r*_0_(**x**)), and measures the relative fit of **x** to the two components. The larger Δ(**x**), the better **x** matches the site composition and couplings of component 1 relative to those of component 0. We call Δ(**x**) the component preference score and use it to cluster the sequences of an MSA. When the two components correspond to different folds, Δ(**x**) measures how much more closely a sequence matches the site composition and couplings of one fold than those of the other.

The simplest way to use the component preference score for clustering is to assign each sequence to a cluster based on whether its score is above or below the decision boundary Δ(**x**) = 0, which corresponds to equal posterior probabilities of the two components. Such a hard assignment, however, may not be the most useful way to form clusters for downstream analysis because sequences whose posterior probabilities lie near 0.5 are not strongly characteristic of either fold. Including them could dilute the fold-specific evolutionary coupling signal of whichever cluster they fall into. We therefore use the full range of Δ(**x**) rather than thresholding it for clustering. We first rank the sequences of an MSA by Δ(**x**) and take the *n* lowest-scoring sequences as cluster 0, enriched in component 0, and the *n* highest-scoring sequences as cluster 1, enriched in component 1. The cluster size *n* trades component specificity against alignment depth. A small *n* retains only sequences with strong component preferences, whereas a large *n* adds depth by including sequences with weaker or ambiguous preferences, so we sweep *n* over a range of values to explore this trade-off. Each cluster, with the query sequence prepended, is then supplied to AF2 and the MSA Transformer to test whether it drives their predictions toward the fold of its component (Fig. 1a).

**Fig. 1:**
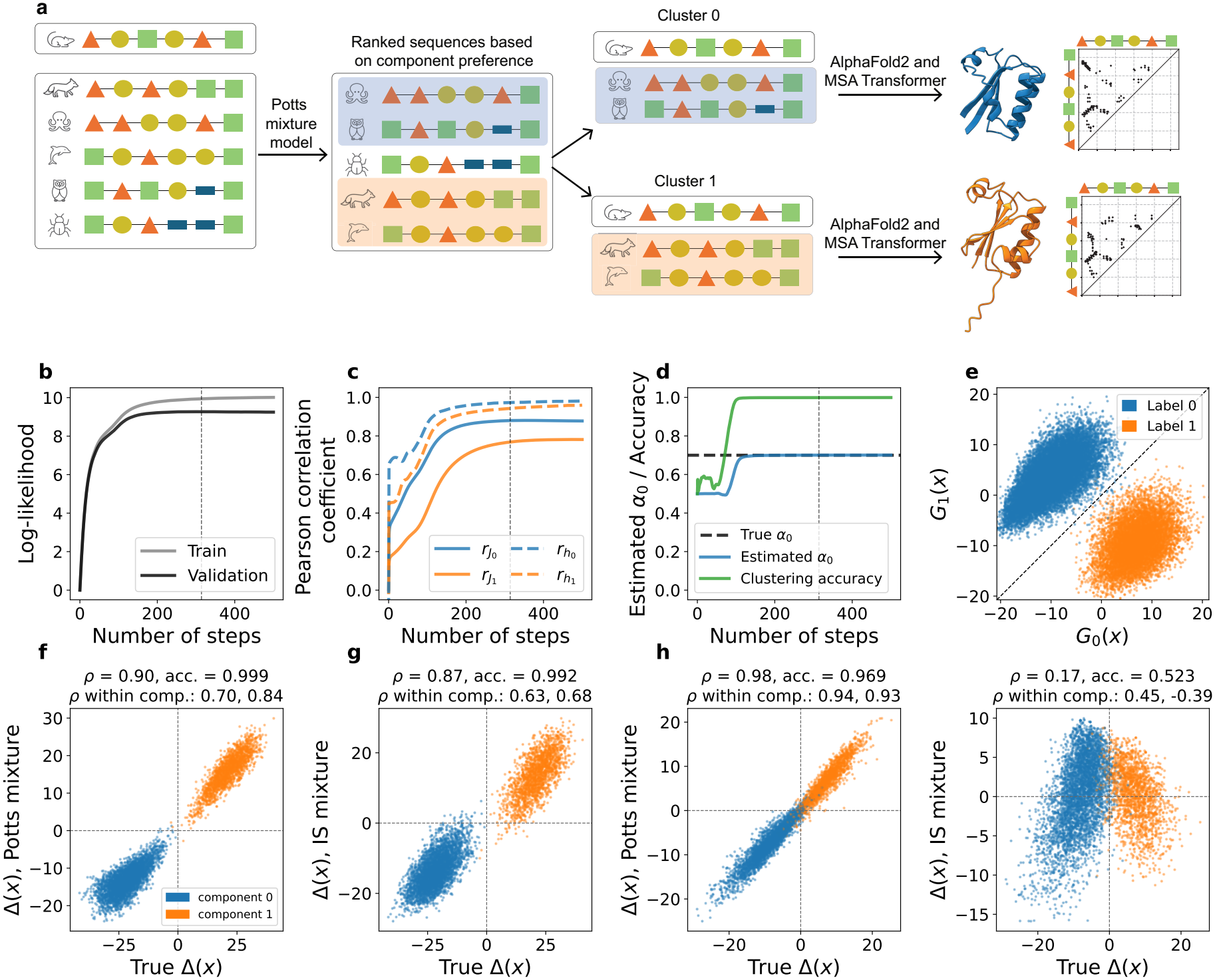
Workflow of the Potts mixture model and its validation on MSAs simulated from two-component mixtures. (a) Workflow. A two-component Potts mixture model is fitted to the MSA of a protein family; each sequence is assigned a component preference score Δ(x), the sequences are ranked by it, and the sequences at either end of the ranking form two clusters, which are supplied, with the query sequence, to AF2 and the MSA Transformer. (b–g) An MSA simulated from a two-component Potts mixture model whose components differ in both fields and couplings (standard simulation). (b) Training and validation log-likelihoods, relative to their values at initialization, over training steps. The dashed vertical line marks the model that has the maximum validation log-likelihood and is evaluated in e–g; it is also shown in c and d. (c) Pearson correlation coefficients between learned and true parameters 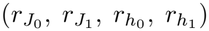 over training steps, with both sets of parameters in the zero-sum gauge (Methods); the learned parameters of the selected model are plotted against the true ones in Supplementary Fig. 1. (d) Estimated mixture weight 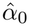 (blue) and clustering accuracy (green); the horizontal dashed line marks the true weight, *α*_0_ = 0.7. (e) Effective energies *G*_0_(x) and *G*_1_(x) assigned by the two learned Potts components to each sequence in the training and validation sets. Each point represents a sequence and the colors denote the ground-truth generating component (blue: component 0, orange: component 1). The dashed line is the decision boundary *G*_0_(x) = *G*_1_(x). (f–h) Component preference Δ(x) of each validation sequence under a fitted model against its true value, the energy difference *E*_0_(x) − *E*_1_(x) under the generating parameters, shifted so that zero is the Bayes-optimal boundary. Colors are as in (e), and dashed lines mark Δ = 0. The fitted models are the Potts mixture model and the independent-site (IS) mixture.). (f, g) The standard simulation of (b–e), fitted by the Potts mixture (f) and the IS mixture (g). (h) A second simulation whose two components have the same site frequencies and differ only in their couplings (coupling-only simulation), fitted by the Potts mixture (left) and the IS mixture (right). Above each plot: *ρ*, the Spearman correlation between the fitted and the true Δ(x) over all sequences and within each true component (comp.); acc., the clustering accuracy.

### Validation on simulated MSAs

We first validated the Potts mixture model on a simulated MSA, for which the generating parameters and component assignments are known. We sampled 30,000 sequences of length *L* = 10 over an alphabet of *q* = 21 symbols from a two-component Potts mixture model with random fields and couplings and with *α*_0_ = 0.7 and *α*_1_ = 0.3. We fitted the model with the EM gradient algorithm to 80% of the sequences without their component labels, and selected the model with the highest log-likelihood on the remaining 20%. As with other types of mixture models, the Potts mixture model has local optima, and the EM algorithm could converge to different solutions from different initializations. Therefore, we repeated the fitting procedure for 5 independent random initializations, each of which started with random fields and couplings and with *α*_0_ = *α*_1_ = 0.5. Because the simulated MSA has a small length and a large number of sequences, all five fits converged to similar parameters and log-likelihoods. Here we report the results of the fit with the highest validation log-likelihood.

The training log-likelihood rises monotonically, whereas the validation log-likelihood peaks and then declines (Fig. 1b). Parameter recovery peaks around the step that maximizes the validation log-likelihood (Fig. 1c), which supports using the validation log-likelihood for selecting training steps. The estimated mixture weight 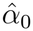 converges to the true value of 0.7 (Fig. 1d). The effective energies *G*_0_(**x**) and *G*_1_(**x**) separate the sequences into two distinct groups on either side of the decision boundary Δ(**x**) = 0, and these groups correspond to the ground-truth generating components (Fig. 1e). Classifying sequences by this boundary achieves an accuracy of 0.999 (Fig. 1d), so the model recovers the latent component of nearly every sequence. The selected model also recovers the field and coupling parameters with high correlation to their true values (Supplementary Fig. 1).

As a control, we also fitted a single Potts model to the same two-component alignment. It reaches a lower validation log-likelihood than the mixture (Supplementary Fig. 2a) and recovers both sets of parameters less accurately, especially those of the minority component 1 (Supplementary Fig. 2b,c). Its couplings more closely resemble those of component 0, which contributes more sequences to the alignment. As a second control, we fitted both a single Potts model and a two-component Potts mixture model to an MSA generated from a single Potts model. Their validation log-likelihoods are similar and the Potts mixture model recovers the parameters slightly less accurately than the single Potts model, but the gap is small (Supplementary Fig. 2d–f). The two learned mixture components converge to highly correlated parameters and their effective energies are highly correlated rather than separated into two groups (Supplementary Fig. 3). Validation log-likelihood therefore favors the mixture only when the alignment was generated by a two-component Potts mixture model, and the mixture does not impose a spurious second component on an alignment generated by a single Potts model.

To test whether considering the coupling is necessary for the Potts mixture to separate the two components, we fitted an independent-site (IS) mixture model, a mixture of the independent-site models commonly used as a baseline for Potts models^41^, to the alignment generated from the two-component Potts mixture model. The Potts mixture reaches a higher validation log-likelihood than the IS mixture (−21.18 against −25.05 per sequence) and recovers the fields of both components more accurately (Supplementary Fig. 4a–d). Because the two components of the simulated MSA differ in their site frequencies as well as in their couplings, the IS mixture also separates them, with a clustering accuracy of 0.992 (Fig. 1g). However, it ranks the sequences less accurately than the Potts mixture in terms of their true component preference. Across all sequences, the Spearman correlation between the fitted and the true component preference is 0.87 for the IS mixture, compared with 0.90 for the Potts mixture (Fig. 1f,g). Within each component, the correlation is 0.63 and 0.68 for the IS mixture, compared with 0.70 and 0.84 for the Potts mixture (Fig. 1f,g). Clustering accuracy thus hides a difference in ranking, which determines the sequences that enter a cluster of a given size.

To make the clustering task more challenging, we simulated a second two-component alignment whose components have the same site frequencies and differ only in their couplings, so that neither the IS mixture nor any other independent-site model can distinguish the two components. Fitted to this alignment, the IS mixture assigns the sequences at chance (accuracy 0.523), and its component preference is nearly unrelated to the true one (*ρ* = 0.17; Fig. 1h, right). In contrast, the Potts mixture recovers the two components with a clustering accuracy of 0.969 (Supplementary Fig. 5). It estimates the mixture weight as 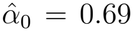, against a true value of 0.70, and ranks the sequences within each component with *ρ* = 0.94 and 0.93 (Fig. 1h, left). Its validation log-likelihood is also higher than that of the IS mixture (−19.19 against −21.80 per sequence; Supplementary Fig. 4f). The Potts mixture model therefore separates components that are defined only by coevolution, which independent-site models cannot do.

### Separating evolutionary couplings in KaiB

We next tested whether the Potts mixture model can separate fold-specific couplings in a natural protein family, KaiB. KaiB is a regulatory protein of the cyanobacterial circadian clock that switches between a ground state (GS) and a fold-switched state (FS), and the structures of both states have been determined^42,43^ (Fig. 2a). The two states differ mainly at the C-terminus, which changes both its secondary structure and how it packs against the rest of the protein. We fitted a two-component Potts mixture model to the KaiB MSA (3,666 sequences of length *L* = 108) with the EM gradient algorithm, from ten random initializations with equal mixture weights. Unlike for the simulated MSAs, the fits reached different solutions, as expected for a mixture whose components each have about 1.3 million parameters fitted to a few thousand sequences. Based on the correlation of their component preference scores, the ten fits fall into five sets of similar solutions (Supplementary Table 2). We analyzed the clusters of every fit with the MSA Transformer and AF2 and compared all ten fits (Supplementary Figs. 10 and 11 and Supplementary Table 3). Here we report the fit from seed 3 (Supplementary Fig. 6), whose clusters separate the two states most cleanly and drive the MSA Transformer and AF2 to the corresponding states. In this selected fit, the estimated weight 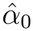 stays near 0.5 for the first ∼24 steps and then converges to ≈ 0.38 (Supplementary Fig. 6b), so about 38% of the sequences are assigned to component 0 and the rest to component 1.

**Fig. 2:**
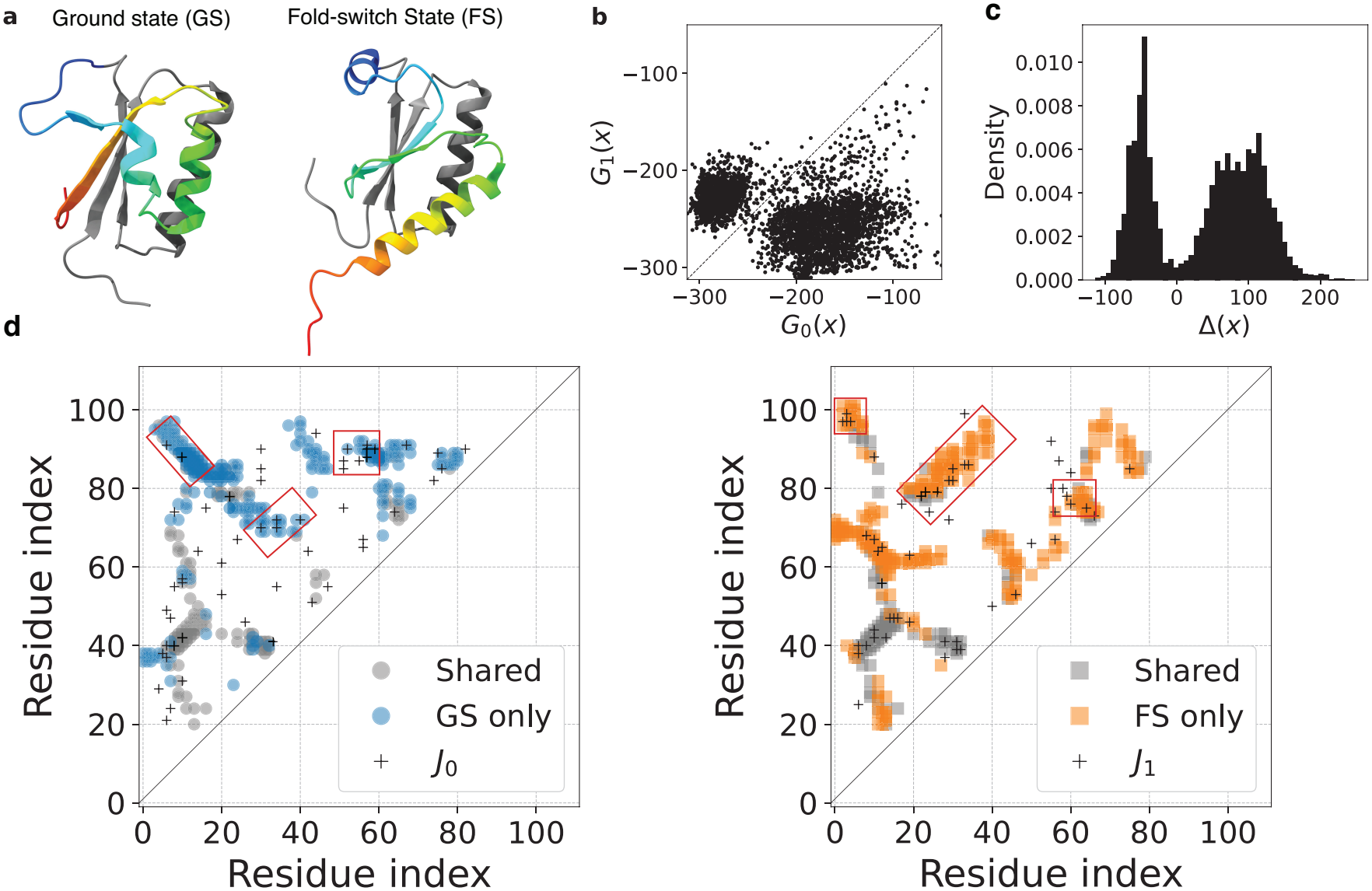
Potts mixture model learned from the KaiB MSA. (a) Cartoon representations of KaiB in the ground state (GS; left; PDB: 2QKE) and fold-switched state (FS; right; PDB: 5JYT). Fold-switching regions are colored from blue (N-terminus) to red (C-terminus); all other regions are shown in gray. (b) Effective energies *G*_0_(x) and *G*_1_(x) (Eq. 5) assigned by the two learned Potts components to sequences in the training and validation sets. Each point represents one sequence. The dashed line marks *y* = *x*. (c) Histogram of the component preference score Δ(x) for all sequences in the MSA. (d) Predicted contacts from the coupling matrices of the two components (black pluses) overlaid on the reference contact maps of the ground state (left, *J*_0_) and the fold-switched state (right, *J*_1_). Contacts that are unique to each state are highlighted in blue (GS only) and orange (FS only), and those present in both states are shown in gray. Red boxes highlight state-specific contacts that are captured by the top-scoring pairs of each component.

To test whether the two coupling matrices correspond to the two KaiB folds, we scored each residue pair’s evolutionary coupling using their coupling matrices (Methods) and compared the top *L/*2 = 54 pairs with |*i* − *j*| *>* 6 against the contact maps of both experimental structures. The two components divide the state-specific contacts between them (Fig. 2d). Only component 0 is enriched in contacts specific to the ground state, with 7 among its top 54 pairs, compared with 2.4 expected by chance and 2 for component 1. Component 1 is instead strongly enriched in contacts specific to the fold-switched state, with 16 compared with 2.6 expected, whereas component 0 has 8. In contrast, a single Potts model fitted to the same MSA mixes contacts from both states and is biased toward the fold-switched state that corresponds to component 1 and dominates the alignment. It recovers 3 ground-state-specific and 13 fold-switched-specific contacts among its top 54 pairs (Supplementary Fig. 7). The effective energies *G*_0_(**x**) and *G*_1_(**x**) obtained from the fitted Potts mixture model place the KaiB sequences in two groups on opposite sides of the decision boundary (Fig. 2b), so the component preference score Δ(**x**) is bimodal (Fig. 2c). Sequences in the smaller left mode favor component 0 and those in the right mode favor component 1, consistent with 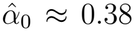. The Potts mixture model therefore separates the evolutionary couplings of the two KaiB states, which a single Potts model conflates, and assigns each sequence a component preference score that reflects its relative fit to the two components.

### Clusters predict both KaiB states

To test whether the fold-specific couplings captured by the Potts mixture model can guide contact prediction and structure prediction, we formed clusters of a range of sizes *n* from the two ends of the Δ(**x**) ranking of the KaiB MSA (Fig. 1a), supplied them to the MSA Transformer and AF2, and asked whether their predictions recovered the corresponding state (Fig. 3). As a control, we also analyzed random subsets of matched depth, because shallow MSAs alone can diversify AF2 predictions for KaiB^26,30^. We used the MSA Transformer to predict contacts from clusters with *n* ranging geometrically from 8 to 1,024, and measured the precision of the top-ranked *L* contacts against both KaiB states (Fig. 3a–f). Because the memory required by the MSA Transformer grows with the number of input sequences and its contact precision saturates at around 128 sequences^36^, we supplied at most 128 sequences to it. Clusters larger than 128 were reduced to 128 by greedy diversity selection^36^ (Methods). At *n* = 32, the two clusters yield clearly different predictions. Cluster 0 recovers the contacts specific to the ground state (Fig. 3a) and cluster 1 those specific to the fold-switched state (Fig. 3d), and each is more precise against its own state than against the other (Fig. 3b,e).

**Fig. 3:**
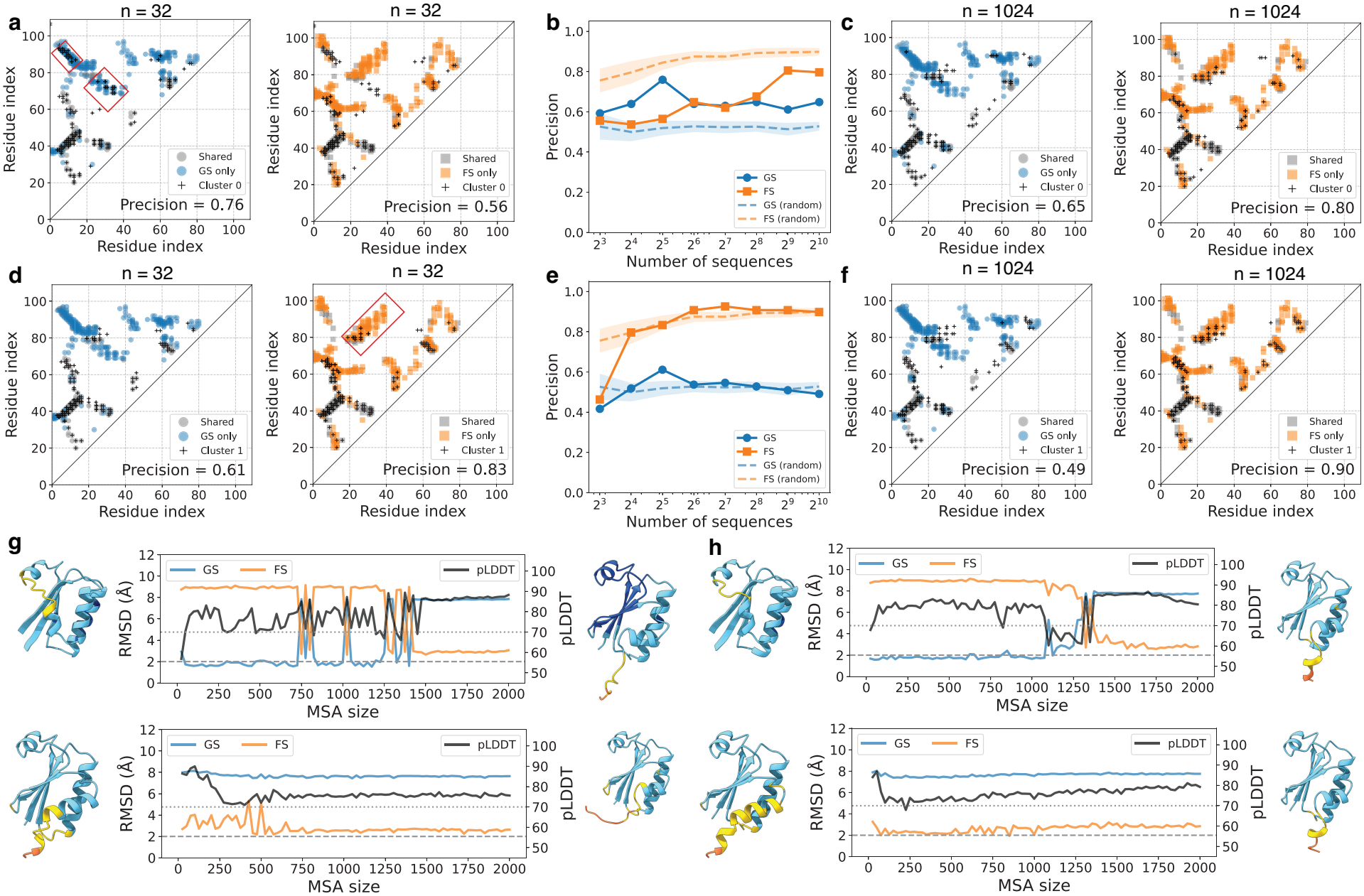
Potts mixture model clusters guide the MSA Transformer and AF2 to both KaiB states. Clusters of size *n* are taken from the two ends of the Δ(x) ranking as in Fig. 1a, with the query sequence prepended to each. (a) Top-ranked *L* contacts predicted by the MSA Transformer from cluster 0 at *n* = 32 (black pluses), overlaid on the reference contact map of the ground state (left) and of the fold-switched state (right). Contacts shared by the two states are gray, and those specific to the state shown are blue circles (GS only) or orange squares (FS only); the precision against the reference shown is given in each panel. Red boxes highlight contacts specific to the ground state that are captured by the top-scoring pairs of cluster 0 but not by those of cluster 1. (b) Precision of the predicted contacts against the ground state (blue) and the fold-switched state (orange) as a function of *n*, for cluster 0 (solid) and for random subsets of the same size drawn from the full MSA (dashed, mean over 30 draws, with shaded bands showing one standard deviation). (c) Same as (a) but at *n* = 1,024. (d, e, f) Same as (a, b, c), respectively, but for cluster 1. Red boxes in (d) highlight contacts specific to the fold-switched state that are captured by the top-scoring pairs of cluster 1 but not by those of cluster 0. (g) AF2 predictions from the clusters of the natural KaiB MSA, with cluster 0 in the top row and cluster 1 in the bottom row. Center: RMSD of the top-ranked prediction to the ground state (blue) and the fold-switched state (orange) as a function of *n*, together with its mean pLDDT (gray, right axis); the dashed and dotted gray lines mark 2 Å RMSD and pLDDT = 70, respectively. Left and right: predicted structures colored by pLDDT, at *n* = 175 and *n* = 2,000 for cluster 0 and at *n* = 575 and *n* = 2,000 for cluster 1. (h) Same as (g) but for a simulated MSA from the learned component Potts models, with structures shown at *n* = 400 and *n* = 2,000 for cluster 0 and at *n* = 850 and *n* = 2,000 for cluster 1.

As *n* increases beyond 32, cluster 0 loses its ground-state specificity and converges to the fold-switched state, whereas cluster 1 remains specific to the fold-switched state throughout (Fig. 3b,c,e,f). Random subsets favor the fold-switched state at every *n* tested, and none recovers the ground state as precisely as cluster 0 at *n* = 32 on average (Fig. 3b,e).

We next supplied clusters with *n* from 25 to 2,000 to AF2 and measured the RMSD of the top-ranked prediction of each to both KaiB states (Methods). Cluster 0 yields the ground state for *n* ≤ 1,250, apart from three switches to the fold-switched state at *n* = 750, 800, and 1,025, alternates between the two states for 1,275 ≤ *n* ≤ 1,400, and yields the fold-switched state for *n* ≥ 1,425 (Fig. 3g, upper panels). Cluster 1 yields the fold-switched state at every *n* (Fig. 3g, lower panels). AF2 therefore recapitulates the MSA Transformer result, with the two clusters favoring different states at small *n* and only cluster 0 switching as *n* increases. To help identify the source of this asymmetry, we repeated the AF2 analysis on a simulated MSA constructed by sampling 1,000 sequences from each component of the fitted KaiB model. Sequences in the simulated MSA are ranked by Δ(**x**) in the same way as the natural MSA, and clusters of size *n* are formed from the two ends of the ranking and supplied to AF2. The simulated MSA reproduces the pattern of the natural alignment (Fig. 3h). For *n* ≤ 1,000, when each cluster contains sequences from only one component, cluster 0 yields the ground state and cluster 1 the fold-switched state. Once the clusters begin to mix components, cluster 0 switches to the fold-switched state after admitting about 325 component-1 sequences (*n* = 1,325), whereas cluster 1 yields the fold-switched state at every *n*, even as its composition approaches equal numbers of sequences from the two components at *n* = 2,000. Because the component of every simulated sequence is known, this asymmetry arises from AF2 favoring the fold-switched signal when the two are mixed. Mixing simulated sequences from the two components also lowers AF2 confidence: the mean pLDDT of the cluster-0 predictions of the simulated MSA falls from about 80 to 60–70 once the cluster admits about 100 component-1 sequences (*n* = 1,100), and stays there while the predictions remain in the ground state, until they switch to the fold-switched state with a mean pLDDT of about 85 (Fig. 3h, upper panels). For the natural MSA, the cluster-0 predictions’ confidence also drops when the cluster admits sequences that carry more of the fold-switched signal at around *n* = 1,200 (Fig. 3g, upper panels). Random subsets of the KaiB MSA lead AF2 to the ground state only when they are very shallow, in 10, 3, and 1 of 30 draws at *n* = 5, 10, and 15 (Supplementary Fig. 8), respectively. This is consistent with the known ability of shallow MSAs to diversify AF2 predictions^26,30^. No random subset of 20 or more sequences yields the ground state in those 30 draws, whereas clusters of about 1,000 sequences based on the Potts mixture model still yield the ground state. The MSA therefore contains large sets of sequences that could drive AF2 to the ground state, which ranking by Δ(**x**) recovers but random sampling does not.

Together, the MSA Transformer and AF2 results show that clusters from opposite ends of the Δ(**x**) ranking drive both methods toward their respective states. As *n* increases, cluster 0 loses its ground-state specificity, whereas cluster 1 continues to favor the fold-switched state for both methods. This asymmetry as *n* grows may reflect a stronger fold-switched signal in the MSA, a bias of AF2 and the MSA Transformer toward the fold-switched state, or both.

### Controls for the KaiB clusters

Because AF2 was trained on the PDB, it may have learned to associate the ground state of KaiB with sequences closely related to the query^44^. Therefore, the ground-state predictions of cluster 0 may reflect this bias rather than a signal in its MSA. The MSA Transformer, by contrast, was trained on a large dataset of MSAs, and only its contact head was fitted to a small set of structures^36^, so it is less likely to have memorized the ground state of KaiB. The random subsets of the previous section show that cluster 0 differs from a random sample of the MSA, but do not show which features of its sequences make the difference. To further determine what features of the sequences in cluster 0 drive the ground-state predictions of the MSA Transformer and AF2, we compared cluster 0 with sets of sequences that match it in identity to the query, in lineage, or in site composition, but are not selected by the Potts mixture model, and kept random sets of the same size as a baseline (Fig. 4a,b).

**Fig. 4:**
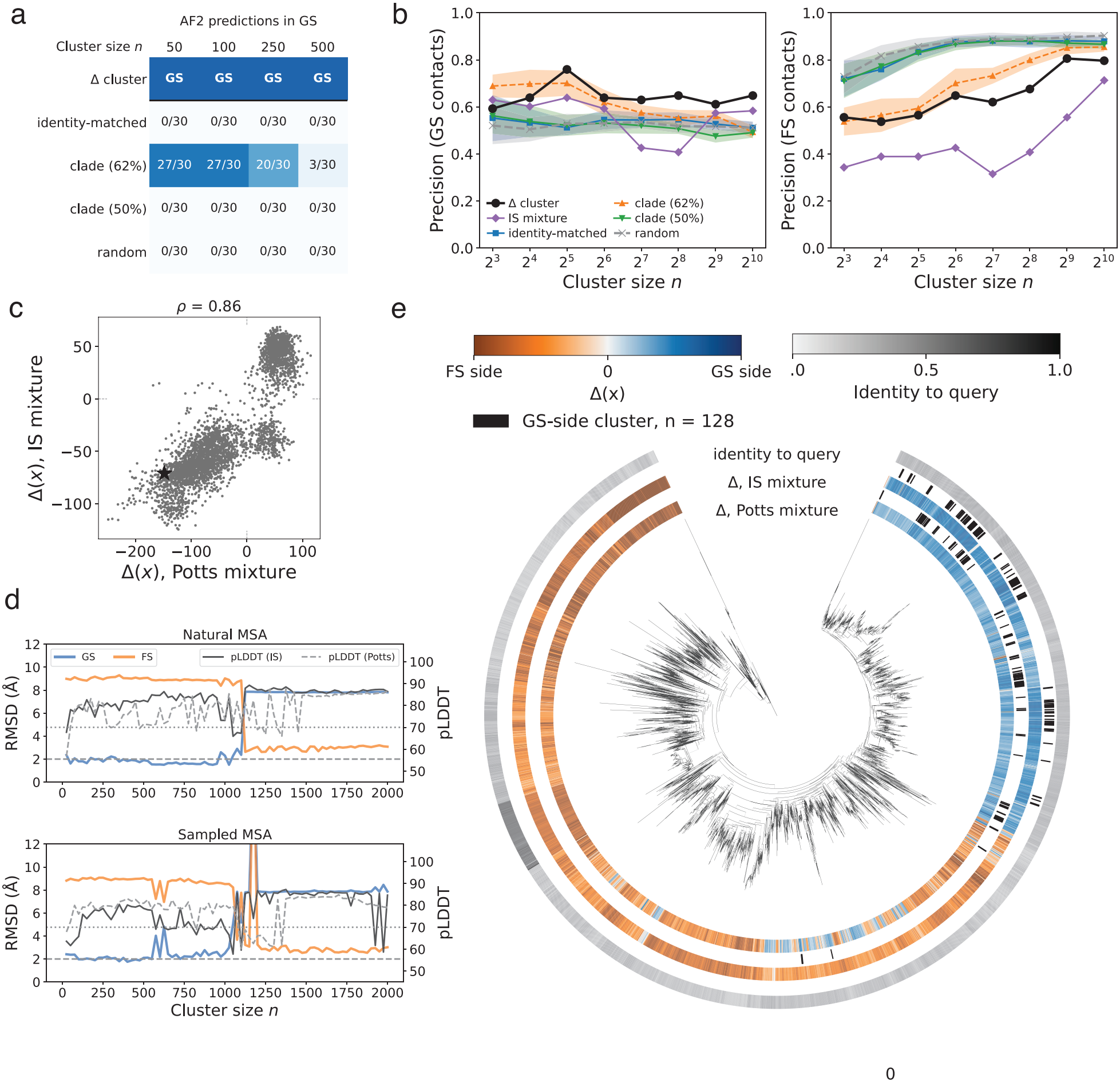
Controls for the KaiB clusters. The Δ cluster and the IS-mixture cluster of size *n* are the ground-state clusters of the Potts mixture and the IS mixture, respectively. (a) AF2 predictions at *n* = 50, 100, 250, and 500. For each control, the number of 30 draws whose top-ranked prediction is within 3 Å of the ground state; for the Δ cluster, the state of its single prediction. (b) Precision of the top-*L* contacts predicted by the MSA Transformer against the ground state (left) and the fold-switched state (right), from the Δ cluster, the IS-mixture cluster, and the control sets; lines and bands show the mean and ±1 standard deviation over 30 draws. (c) Δ(x) under the IS mixture against that under the Potts mixture, both oriented so that positive values are on the ground-state side; the star marks the query and *ρ* is the Spearman correlation. (d) AF2 predictions from the ground-state cluster of the IS mixture as a function of *n*, for the natural MSA (top) and for an MSA sampled from the IS mixture (bottom): RMSD of the top-ranked prediction to the ground state (blue) and the fold-switched state (orange), and its mean pLDDT (black, right axis), with the mean pLDDT from the Δ cluster for comparison (gray dashed). Dashed and dotted gray lines mark 2 Å RMSD and pLDDT = 70. (e) Maximum-likelihood tree of the KaiB MSA (IQ-TREE, midpoint-rooted). Rings show, from the inside, Δ(x) under the Potts mixture and under the IS mixture (blue, ground-state side; orange, fold-switched side), each followed by a thin ring marking that model’s cluster 0 at *n* = 128, and identity to the query.

We first tested whether identity to the query explains these predictions. At *n* = 32, the sequences of cluster 0 have a mean identity to the query of 0.40, the same as the MSA as a whole, and none exceeds 0.46. There are 156 sequences in the MSA that are at least 70% identical to the query, but they all lie at the fold-switched end of the ranking and none of them enters cluster 0 at any size we tested (Supplementary Fig. 13a). As a control, we drew sets of the same size as cluster 0 from outside it with the same distribution of identity to the query. We call such control sets identity-matched sets. For the MSA Transformer, we drew 30 identity-matched sets at each of the eight cluster sizes from *n* = 8 to 1,024, and for AF2, 30 at each of *n* = 50, 100, 250, and 500, together with the same numbers of random sets for comparison. The contacts predicted by the MSA Transformer from identity-matched sets are no more precise against the ground state than those from random sets (0.51–0.55 and 0.51–0.54, respectively, for *n* from 8 to 1,024), compared with 0.76 for cluster 0 at *n* = 32 (Fig. 4b). Nor does any of the identity-matched sets lead AF2 to the ground state, whereas cluster 0 does at every one of these sizes (Fig. 4a). This control shows that the ground-state predictions of cluster 0 are not explained by its members’ identity to the query.

We next asked whether the ground-state signal belongs to particular lineages of the family. We replaced every member of cluster 0 by a random sequence of its own clade from outside the cluster (clade-matched sets; Methods). With clades cut at 62% identity, the replacements reproduce the cluster at smaller *n* but lose the signal at larger *n*. Their contacts predicted by the MSA Transformer are about as precise against the ground state as those of cluster 0 for *n* ≤ 32 (0.69–0.70; Fig. 4b), and they lead AF2 to the ground state in more than half of the draws when *n* ≤ 250 (Fig. 4a). As *n* increases, however, the replacements lose the signal and become indistinguishable from random sets in recovering ground-state contacts and in leading AF2 to the ground state (Fig. 4a,b). With clades cut at 50% identity, the replacements lose the signal at almost every *n* and are similar to random sets in both the MSA Transformer and AF2 tests (Fig. 4a,b). To identify the threshold at which the signal is lost, we drew clade-matched sets with clades cut at 80%, 70%, 62%, 55%, and 40% identity, and tested them with the MSA Transformer. The contacts of clade-matched sets keep the ground-state signal at 80%, 70%, and 62% and lose it at 55% and below (Supplementary Fig. 9). Thus the ground-state signal of cluster 0 (when *n* is small) is shared with close relatives of its members, but not with more distant ones, which indicates that it is carried by particular lineages of the family.

Finally, we tested whether the ground-state signal is carried by site composition alone and whether couplings are necessary for building the clusters. To do so, we fitted a two-component IS mixture model to the KaiB MSA starting from 50 random initializations. Like the Potts mixture, it converged to different solutions from different initializations. However, some of the IS mixture fits are highly correlated with each other, and they can be grouped into three sets of similar solutions (Supplementary Table 1). Here we analyze the one whose component preference Δ(**x**) has a high Spearman correlation with that of the Potts mixture (*ρ* = 0.86; Fig. 4c). If we were to classify sequences by the sign of Δ(**x**) under the IS mixture, we would achieve an accuracy of 0.91 against the Potts mixture classification. The division of the KaiB family into the two groups of sequences is therefore largely recoverable from site composition alone. Nevertheless, the two models rank the sequences differently on a finer scale and the clusters of the IS mixture are less effective at guiding the MSA Transformer to the ground state (Fig. 4b). For example, the two models differ in which sequences they rank at the ground-state end. Their clusters share none of the 31 sequences at *n* = 32, the query excluded. At *n* ≤ 64, the MSA Transformer contacts of the two clusters are similarly precise against the ground state (0.59–0.64 for the IS mixture and 0.59–0.76 for the Potts mixture), but at *n* = 128 and 256 those of the IS mixture fall below those of random sets (0.43 and 0.41), whereas those of the Potts mixture remain above them (0.63 and 0.65; Fig. 4b and Supplementary Table 1). In addition, the MSA Transformer contacts of the IS mixture cluster 1 are much less precise against the fold-switched state than those of the Potts mixture cluster 1 (Fig. 4b).

Although the MSA Transformer contacts of the IS mixture cluster 0 become less precise against the ground state than those of random sets at *n* = 128 and 256, its ground-state-side cluster still leads AF2 to the ground state, for *n* ≤ 1,100 on the natural MSA and for most *n* ≤ 1,025 on an MSA sampled from the model (Fig. 4d). Because there are no couplings in the sampled MSA of the IS mixture, this shows that site composition alone can drive AF2 to the ground state, which suggests that AF2 may have learned to associate the ground state with a particular site composition instead of relying on the evolutionary couplings. The AF2 predictions of the IS mixture cluster 0 of the sampled MSA have lower mean pLDDT than those of the Potts mixture cluster 0 (Fig. 4d), which suggests that the couplings within the Potts mixture cluster 0 might still be used by AF2 to refine its predictions even when site composition alone is sufficient to drive it to the ground state.

To see how the two divisions of the family relate to its phylogeny, we mapped Δ(**x**) of both models onto a maximum-likelihood tree of the KaiB MSA (Fig. 4e). Under both models, the ground-state side is dominated by a single large clade: 1,078 of the 1,088 sequences that both models place on the ground-state side belong to it. The sequences closely related to the query lie in another part of the tree and are on the fold-switched side under both models. Although both models place this clade on the ground-state side, they rank its sequences differently. Over the 1,078 sequences of the clade on the ground-state side under both models, the Spearman correlation between the two component preferences is −0.02, and of the 127 sequences ranked closest to the ground-state end by each model, the query excluded, only 9 are shared (Fig. 4e, thin rings). The two models also differ outside this clade. The Potts mixture places 305 further sequences on the ground-state side that the IS mixture places on the fold-switched side, and 300 of them lie outside the large clade, interspersed with sequences on the fold-switched side.

### Application to RfaH

We next applied the Potts mixture model to RfaH, another fold-switching protein. RfaH is a bacterial transcription factor that activates a small set of operons and is a specialized paralog of the general transcription factor NusG. Its C-terminal domain (CTD) adopts two different folds, whereas its N-terminal domain (NTD) keeps the same fold (Fig. 5a). In free RfaH, the CTD folds into an *α*-helical hairpin that packs against the NTD and masks its binding site for RNA polymerase, which keeps RfaH in an autoinhibited state^45,46^. When RNA polymerase pauses at an *ops* element of an RfaH-controlled operon, RfaH binds the elongation complex, and its CTD is released from the NTD and refolds into an all-*β* barrel, the fold of the NusG CTD^46^. In this active state, the CTD recruits the ribosome and thereby couples transcription to translation^46^. Once RfaH is released after transcription, its CTD refolds into the *α*-helical hairpin, so that RfaH cycles reversibly between the two states^47^. Because the isolated CTD adopts the all-*β* fold on its own, the *α*-helical fold depends on its interface with the NTD^46,48,49^.

**Fig. 5:**
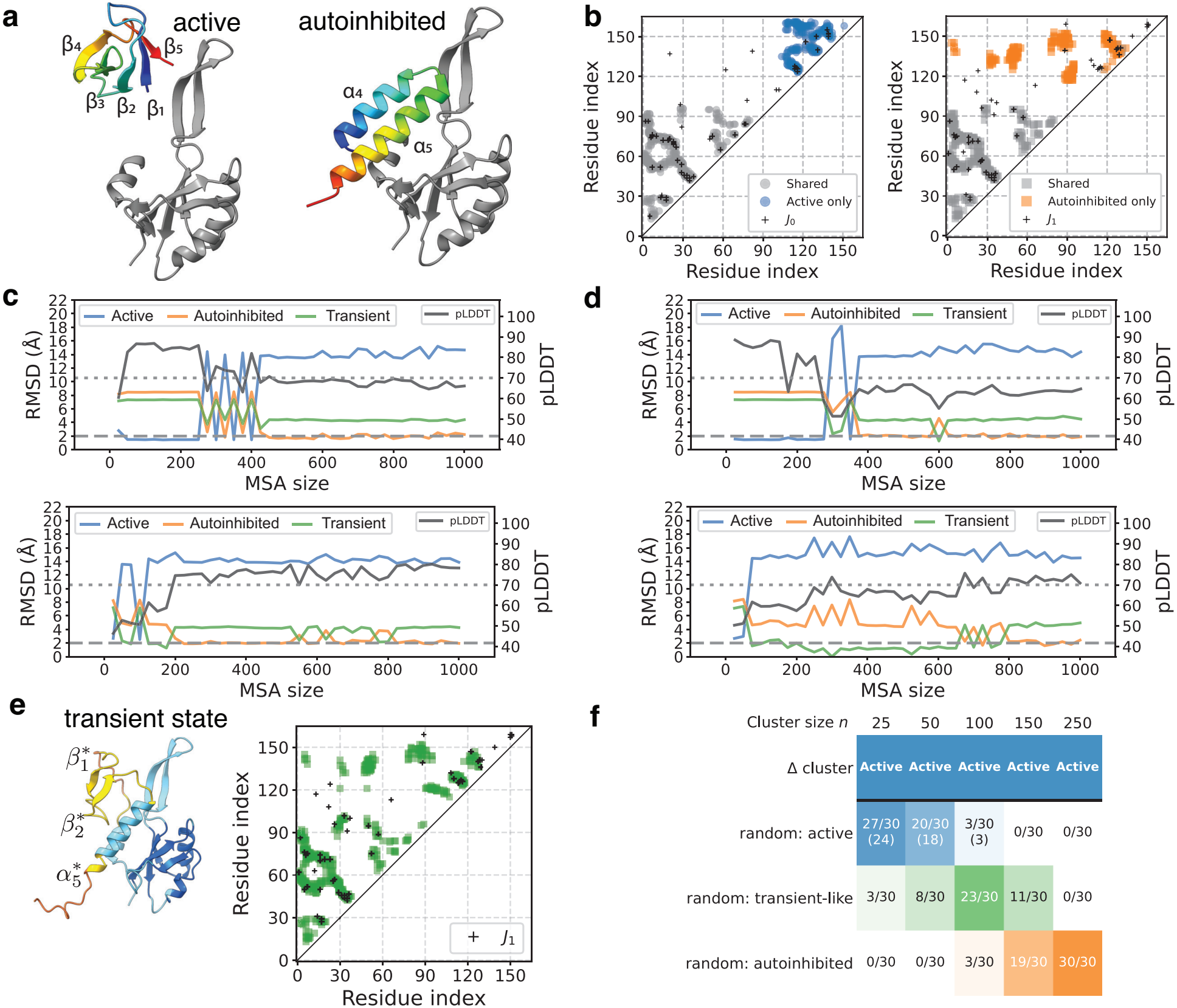
Potts mixture model of RfaH. Panels (b)–(f) show one of the ten fits (seed 9 in Supplementary Table 5); the others are compared in Supplementary Figs. 17 and 16. (a) Structures of RfaH in the active (left; PDB 2LCL) and autoinhibited state (right; PDB 5OND). The fold-switching CTD is colored from blue (N-terminus) to red (C-terminus), with its secondary-structure elements labelled; the NTD, which has the same fold in both states, is gray. (b) Top-ranked residue pairs of *J*_0_ (left) and *J*_1_ (right) (black pluses) on the contact maps of the active (left) and autoinhibited state (right), defined as in Fig. 2d. Shared contacts are gray and state-specific ones blue (active) or orange (autoinhibited); the NTD block of the active-state map is taken from the autoinhibited structure. (c) AF2 predictions from cluster 0 (top) and cluster 1 (bottom) of the natural MSA: RMSD of the top-ranked prediction to the active (blue), autoinhibited (orange), and transient (green) states and its mean pLDDT (gray, right axis) as a function of *n*. Dashed and dotted gray lines mark 2 Å RMSD and pLDDT = 70. (d) Same as (c) for an MSA sampled from the fitted model. The transient-state references are the top two predictions of cluster 1 at *n* = 475, so the green curve of cluster 1 is zero there by construction. (e) Left: the prediction from cluster 1 of (d) at *n* = 475, one of the two transient-state references (Supplementary Fig. 19), colored by pLDDT, with 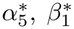, and 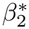 labelled. Right: its contacts (green squares) and the top-ranked pairs of *J*_1_ (black pluses). (f) State of the top-ranked AF2 prediction from cluster 0 of (c) (top row) and number of 30 random subsets of the natural MSA whose prediction is within 3 Å of each state (other rows), with the number of active predictions with pLDDT ≥ 70 in parentheses; cells are shaded by state and fraction.

As for KaiB, we fitted ten two-component models to the RfaH MSA each from a different random initialization. Based on the correlation of their component preference scores, the ten fits fall into six sets of similar solutions (Supplementary Table 4). No fit yields a component whose *J* couplings correspond to the autoinhibited state. In every fit, the top coupling pairs of both components include 5–10 contacts specific to the active state but at most 3 specific to the autoinhibited state (Fig. 5b; Supplementary Table 5), and no cluster leads the MSA Transformer to contacts more precise than those of random subsets (Supplementary Fig. 16).

When the full MSA is supplied to AF2, it predicts the autoinhibited state (mean pLDDT 74; Methods). In four fits (seeds 9, 8, 1, and 4), cluster 0 leads AF2 confidently to the active state up to *n* ≈ 175–400, compared with *n* = 50 for random subsets (Fig. 5f). Fig. 5 shows one of these four fits, the one whose cluster keeps AF2 in the active state up to the largest *n* (seed 9 in Supplementary Tables 5 and 4; its training and component preferences in Supplementary Fig. 15). On an MSA sampled from the two components of this fit, cluster 0 likewise leads AF2 confidently to the active state up to *n* = 250, whereas cluster 1 yields, at low confidence, a third fold described below at almost every size (Fig. 5d). For both the natural and the sampled MSA, both clusters yield the autoinhibited state at large *n* (Fig. 5c,d). Therefore, although AF2 predicts the autoinhibited state from the full MSA or larger clusters, there does not appear to be a component of the MSA that carries its unique evolutionary couplings.

The third fold, which AF2 predicts with low confidence, is not specific to the sampled MSA. Cluster 1 of the natural MSA also yields it at several sizes (Fig. 5c), and so do random subsets of 100–150 sequences (Fig. 5f). It also appeared in earlier AF-Cluster^29^ and CF-random^30^ predictions of RfaH, where it was regarded as an artifact of AF2. Recent exchange-based NMR experiments, however, show that the isolated CTD of RfaH transiently adopts a similar state^50^. Besides the all-*β* barrel of the active state (state A, about 77% of the population), the isolated CTD populates a largely unfolded state B (about 23%) with a transient helix 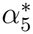 and strands 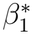 and 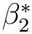, which correspond to *α*_5_ of the autoinhibited state and *β*_1_ and *β*_2_ of the active state. The third fold predicted by AF2 has the same secondary structure (Fig. 5e), so we refer to it as the transient state. Its predicted backbone chemical shifts also agree with those of state B. For the transient-state reference shown in Fig. 5e, the secondary shifts computed with SPARTA+^51^ correlate with the measured ones with *r* = 0.66 for ^13^C^*′*^ and 0.61 for ^13^C*α* (Supplementary Fig. 19). The predicted autoinhibited-state shifts agree less well with those of state B in ^13^C^*′*^ (*r* = 0.45), although comparably in ^13^C*α* (0.57). The predicted active-state shifts agree poorly with those of state B (*r* = −0.07 for ^13^C^*′*^ and 0.22 for ^13^C*α*) but reproduce those of state A (*r* = 0.79 and 0.85; Supplementary Table 6). For the transient-state reference, the residue-by-residue errors show that the predicted helix 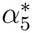 lies where state B has helical shifts but overestimates them, as expected for a helix that is only transiently formed (Supplementary Fig. 20). The top-ranked coupling pairs of *J*_1_ also include contacts of this fold, three between 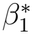 and 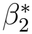 and one between 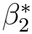 and 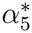, which suggests that component 1 carries part of the signal of the transient state.

Overall, in contrast to KaiB, the two components of the RfaH fits do not separate the evolutionary couplings of the active and autoinhibited states. Both components capture the specific couplings of the active state better than those of the autoinhibited state. This suggests that the MSA carries much less coevolutionary signal for the autoinhibited state than for the active state, which is consistent with its composition. The MSA consists of RfaH (64%), NusG (32%), and UpxY (4%) sequences. The CTD of most NusG sequences adopts only the active fold, whereas that of RfaH adopts both folds, so much more of the MSA carries the couplings of the active fold than of the autoinhibited fold. In addition, few if any sequences in the MSA adopt only the autoinhibited fold. The RfaH MSA therefore spans several subfamilies of the NusG family^16^, and it combines the two cases described in the Introduction. One subfamily, RfaH, switches between two folds, whereas another, NusG, adopts only one of them. Most sequences therefore carry the couplings of either the active fold alone or both folds, and when the Potts mixture model divides the sequences, it separates these two groups rather than the couplings of the two folds. Indeed, nine of the ten fits separate the NusG sequences from the RfaH sequences (area under the ROC curve 0.73–0.93), and fits with higher validation log-likelihood separate them more strongly (Supplementary Table 5).

The separation of RfaH from NusG also drives the AF2 predictions. Among the four fits whose cluster 0 leads AF2 to the active state, three (seeds 9, 8, and 4) have a cluster 0 made up mostly of NusG sequences (61–88% of its first 100 sequences, compared with 32% of the MSA; Supplementary Table 5). To test whether the active-state predictions of cluster 0 come only from its NusG sequences, we split the ranking of seed 9 by family (Supplementary Fig. 18; Methods). Without the NusG sequences, the top-ranked sequences lead AF2 to the active state only up to *n* = 100, and confidently only up to *n* = 50, and then to the transient state at *n* = 150 and 250 and to the autoinhibited state at *n* = 400. The NusG sequences of the ranking, by contrast, lead AF2 confidently to the active state up to *n* = 400, as cluster 0 does. The active-state signal of cluster 0 is therefore carried mainly by its NusG sequences. Nonetheless, within each family, the ranking by the Potts mixture model still selects sequences that favor the active state, keeping AF2 in the active state over a much wider range of sizes than random sets of the same family and size (Supplementary Fig. 18).

## Discussion

We have introduced the Potts mixture model, which describes the MSA of a protein family as a mixture of Potts models. It is fitted to an MSA without assigning sequences to components in advance, and ranks every sequence by its relative fit to the components. On simulated MSAs, the model recovers the generating fields, couplings, and component of each sequence. It does so even when the two components have the same site frequencies and differ only in their couplings, a case in which an IS mixture assigns the sequences at chance. The model can therefore separate groups of sequences that differ only in their coevolution.

For KaiB, the two components of the analyzed fit are enriched in contacts specific to the ground and the fold-switched state, respectively, and clusters from the two ends of the ranking lead the MSA Transformer and AF2 to the corresponding states. Clusters of about a thousand sequences still lead AF2 to the ground state, whereas random subsets do so only when they are very shallow. Controls show that the ground-state signal of these clusters is not explained by identity to the query but is shared with close relatives of their members. Although the division of the family into two groups is largely recoverable from site composition alone, the Potts mixture model fits the MSA far better than an IS mixture and its clusters remain informative at larger sizes, which shows that the couplings of the two states are necessary for ranking the sequences and for building the clusters.

For RfaH, whose MSA spans several subfamilies of the NusG family, no fit yields a component for the autoinhibited state, and the fits instead separate the RfaH subfamily from the NusG subfamily. In the RfaH MSA, sequences of the NusG subfamily adopt only the active fold, those of the RfaH subfamily adopt both, and few if any sequences adopt only the autoinhibited fold. The sequences that differ in fold are therefore the two subfamilies, and a model that separates them separates the active fold from both folds rather than from the autoinhibited fold. In an MSA that combines a fold-switching subfamily with subfamilies of a single fold, as for RfaH, the components may therefore follow the boundaries between subfamilies rather than those between folds. The RfaH predictions also include a low-confidence third fold that agrees in secondary structure and chemical shifts with the transient state B of the isolated CTD observed by NMR^50^. Similar predictions in earlier AF-Cluster and CF-random studies were regarded as artifacts of AF2^29,30^. Our analysis suggests that some of them may instead reflect sparsely populated states, although state B was observed for the isolated CTD rather than for full-length RfaH.

The main limitation of this work is the choice among fits. The likelihood of the Potts mixture model has local maxima, and fits from different initializations could reach different solutions. This issue is negligible for the simulated MSAs, which contain many sequences (30,000) relative to their length (*L* = 10). All fits converged to similar solutions, and the one with the highest validation log-likelihood recovers the generating model of the simulated MSA. Natural MSAs are often much smaller relative to the number of parameters, as for KaiB (3,666 sequences of length *L* = 108). The ten KaiB fits converge to five groups of similar solutions. One group (seeds 2 and 3) separates the two states most cleanly, but the validation log-likelihood does not single it out. Here we chose among the fits by the MSA Transformer and AF2 predictions of their clusters and by the agreement of their couplings with the known structures. This choice is not available for proteins whose alternative folds are unknown. A potential solution is to favor fits whose clusters yield predictions that differ from those of control sets of the same size, namely random subsets and sets matched to the clusters in identity to the query, in lineage, or in site composition, as we did for KaiB.

## Methods

### EM gradient algorithm

We fit the parameters 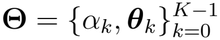 of the Potts mixture model to an MSA 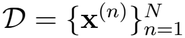 of *N* sequences by maximizing the log-likelihood

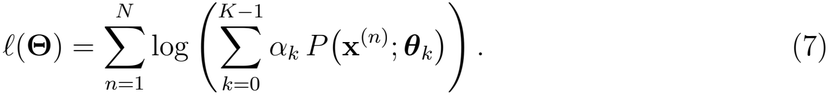

Each component density *P* (**x**; ***θ***_*k*_) is the Boltzmann distribution of a Potts model with its own fields 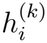 and couplings 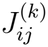 (Eqs. 1 and 2),

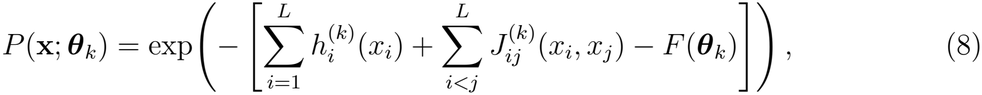

where the free energy *F* (***θ***_*k*_) = − log *Z*(***θ***_*k*_) normalizes the distribution. Throughout, we constrain each coupling block to be symmetric in its two positions and, separately, in its two amino acids, 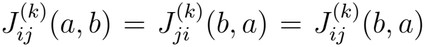, and initialize the fields and couplings with small random values (normally distributed with standard deviation 10^−5^, then symmetrized). The partition function *Z*(***θ***_*k*_) is a sum over all *q*^*L*^ possible sequences, which are too many to enumerate for a protein of realistic length. Neither the log-likelihood nor its gradient can therefore be computed exactly, and ℓ(**Θ**) cannot be maximized directly. We instead optimize it with the EM gradient algorithm^40^, a variant of the expectation–maximization (EM) algorithm^39^ for models whose M-step has no closed-form solution.

The EM algorithm exploits the fact that fitting a mixture becomes much easier once it is known which component generated each sequence. We encode this missing information with latent indicator variables *y*_*nk*_ ∈ {0, 1}, where *y*_*nk*_ = 1 if and only if sequence **x**^(*n*)^ was generated by component *k*, so that 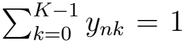 for every sequence. The values 0 and 1 of an indicator record membership only and should not be confused with the labels 0 and 1 that name the two components of the *K* = 2 models in this work. If the indicators were observed, we would maximize the complete-data log-likelihood

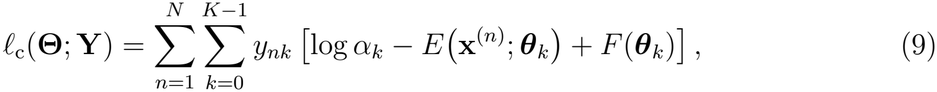

where **Y** = {*y*_*nk*_} collects the indicators and the bracketed term is log[*α*_*k*_*P* (**x**^(*n*)^; ***θ***_*k*_)] written out with Eq. 8. Because ℓ_c_ is linear in the indicators, it separates into one term per component, and each ***θ***_*k*_ could be fitted to the sequences assigned to component *k* alone, just as a single Potts model is fitted to an MSA.

The indicators are not observed, so EM alternates between two steps until convergence. The expectation step (E-step) replaces each indicator by its posterior expectation under the current parameters. The maximization step (M-step) then maximizes the resulting objective over the parameters. The EM gradient algorithm departs from standard EM only in the M-step. The expected complete-data log-likelihood has no closed-form maximizer with respect to the Potts parameters, so we replace exact maximization with a single gradient step. This step moves the parameters toward higher values of the objective rather than all the way to its maximum.

#### E-step

At step *t*, with current parameters 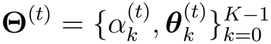, the E-step computes the posterior probability that each sequence was generated by each component,

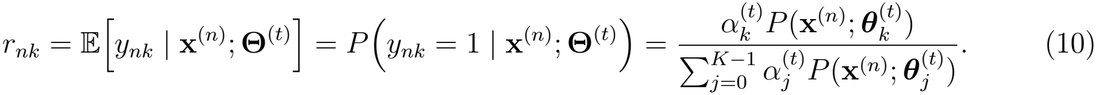

This is the posterior of Eq. 4 generalized to *K* components and evaluated at the current parameters. We call *r*_*nk*_ the partial membership of sequence **x**^(*n*)^ in component *k*. Because 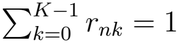, the partial memberships divide each sequence softly among the components. A sequence that fits one component far better than the others has a membership vector close to a one-hot assignment, whereas a sequence compatible with several components has its membership spread among them. Because ℓ_c_ is linear in the indicators, its expectation over their posterior distribution is obtained simply by replacing each *y*_*nk*_ with *r*_*nk*_,

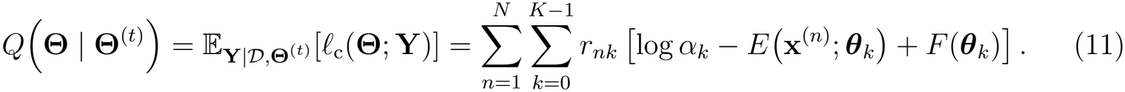

This function *Q* is the objective of the M-step.

Substituting the Boltzmann form of each component (Eq. 8) into Eq. 10 expresses the partial memberships as a softmax,

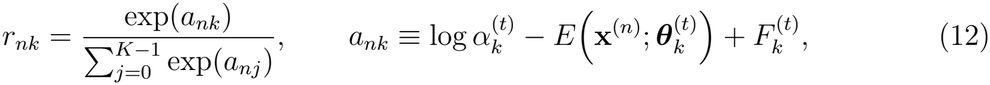

where 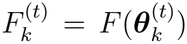 is the free energy of component *k* at step *t*. Each argument *a*_*nk*_ is the negative of the effective energy *G*_*k*_(**x**^(*n*)^) of Eq. 5, evaluated at the current parameters. Computing the partial memberships therefore requires the free energies, which cannot be computed exactly. The softmax, however, is unchanged when the same constant is added to all of its arguments, so the partial memberships depend on the free energies only through their differences across components. At every EM step, we estimate these differences with the multistate Bennett acceptance ratio (MBAR) method^52,53^ using sequences drawn from each component by Gibbs sampling.

Early in training, the components are still close to their random initialization, and small chance differences in how well they fit a sequence can lock groups of sequences into one component before its parameters have become informative. To prevent this, we flatten the partial memberships with a temperature *T* ≥ 1, dividing each argument *a*_*nk*_ in Eq. 12 by *T* before taking the softmax. This is equivalent to raising each posterior probability in Eq. 10 to the power 1*/T* and renormalizing. At high temperature, each sequence’s membership is therefore spread more evenly across the components. The temperature is annealed linearly from an initial value *T*_init_ = 5 to *T* = 1 over the first 50 EM steps. After that, the partial memberships are the exact posterior probabilities of Eq. 10. The E-step thus reduces to evaluating the *N* ×*K* partial memberships *r*_*nk*_, which are then held fixed while *Q* is increased over **Θ** in the M-step.

#### M-step

Given the partial memberships {*r*_*nk*_}, the M-step updates the parameters to increase *Q*(**Θ** | **Θ**^(*t*)^). The mixture weights and the Potts parameters are updated differently. Maximizing *Q* over the mixture weights subject to 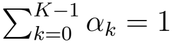 has the closed-form solution

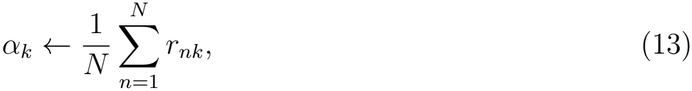

the average partial membership of component *k* over the MSA. The mixture weights are therefore updated exactly, as in standard EM.

The Potts parameters 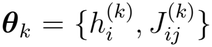, by contrast, have no closed-form maximizer, so we update them by gradient ascent. Writing *E*_*k*_(**x**) ≡ *E*(**x**; ***θ***_*k*_) for the energy that component *k* assigns to sequence **x**, the parameters ***θ***_*k*_ enter *Q* (Eq. 11) through two terms, the energies *E*_*k*_(**x**^(*n*)^) of the observed sequences and the free energy *F* (***θ***_*k*_). Because *F* (***θ***_*k*_) = − log *Z*(***θ***_*k*_), the gradient of the free energy is the expectation of the energy gradient under the component itself, 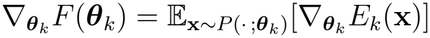. Differentiating Eq. 11 therefore gives the sum of a data term and a model term,

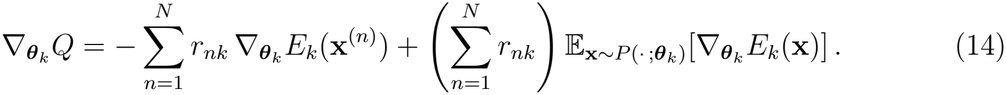

The data term is a sum of the energy gradients of the observed sequences, weighted by their partial memberships, and can be computed exactly. The model term involves an expectation under the component Potts model and cannot be computed exactly. As in other maximum-likelihood fits of Potts models^54,55^, we estimate this expectation by the sample average 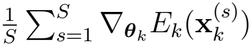, where 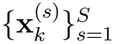 are the sequences drawn from *P* (· ; ***θ***_*k*_) by Gibbs sampling during the E-step. These are the same samples used to estimate the free-energy differences, so each round of sampling serves both an E-step and an M-step. The result is a stochastic estimate of the gradient of *Q* with respect to ***θ***_*k*_, and we update each ***θ***_*k*_ with a single step of the Adam optimizer^56^ at a learning rate of 0.01 for simulated MSAs and 0.002 for natural protein families. For the natural protein families, we also penalize large parameters to limit overfitting of the couplings to a finite alignment, ascending 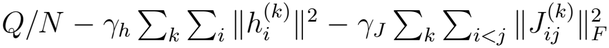 instead of *Q/N*, with *γ*_*h*_ = 10^−4^ and *γ*_*J*_ = 10^−3^. The simulated alignments are fitted without this penalty.

### Gibbs sampling from a Potts model

We draw sequences from a Potts model with a Gibbs sampler, which we describe here for a single Potts model with parameters ***θ*** = {*h*_*i*_, *J*_*ij*_}. A Gibbs sampler resamples a subset of positions from their conditional distribution given the remaining positions. We resample two positions jointly rather than one at a time, so that a pair strongly coupled through *J*_*ij*_ can change together in a single update. A single-site sampler would instead have to pass through intermediate states that the coupling may penalize. For a pair of positions (*i, j*) and a current sequence **x**, the conditional probability of assigning amino acids *a* and *b* to positions *i* and *j*, with all other positions held fixed, is

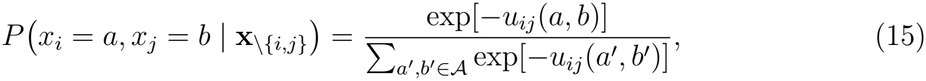

where

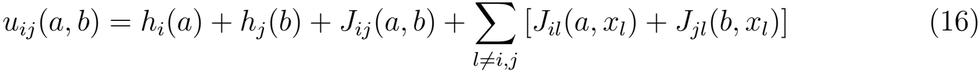

collects the terms of the energy in Eq. 1 that depend on *x*_*i*_ or *x*_*j*_, with the convention *J*_*il*_(*a, b*) = *J*_*li*_(*b, a*). All other terms of the energy involve neither position, so they are the same for all *q*^2^ candidate assignments and cancel in the normalization of Eq. 15. Only the partial energy *u*_*ij*_ therefore needs to be evaluated, at a cost of O(*q*^2^*L*) operations. Because Eq. 15 is the exact conditional distribution of the Potts model, each update leaves *P* (**x**; ***θ***) invariant.

We run the Gibbs sampler in sweeps, each of which visits every pair of positions once in a random order. A sweep thus comprises *L*(*L* − 1)*/*2 pair updates and resamples each position *L* −1 times. A sampling run first performs a number of burn-in sweeps, whose configurations are discarded, and then a number of production sweeps, during which configurations are recorded. To space the recorded configurations evenly, we divide the pair updates into intervals of *L* − 1 updates when *L* is even and *L* updates when *L* is odd, so that in both cases a sweep holds exactly ⌊*L/*2⌋ intervals. Over one interval, each position is resampled about twice on average.

### Sampling during EM fitting

Every step of the EM gradient algorithm draws sequences from each component Potts model, which supply both the MBAR estimate of the free-energy differences in the E-step (Eq. 12) and the model term of the gradient in the M-step (Eq. 14). We sample each component under its current parameters with *C* independent runs that proceed in parallel on a GPU, using *C* = 32 for the simulated alignments and *C* = 8 for the natural protein families. At every EM step, each run performs 2 burn-in sweeps followed by 512 production sweeps and records its configuration once every *C* intervals. Pooling the configurations recorded by the *C* runs of a component yields *S* = 512 ⌊*L/*2⌋ sequences per EM step regardless of *C*, so adding runs spreads the same number of sequences over more independent trajectories and spaces the configurations recorded by each run further apart. We used only two burn-in sweeps because every run starts close to equilibrium. For example, at the first EM step, each run starts from a sequence with every position drawn uniformly from A, and because the fields and couplings are initialized near zero, each component is then close to the uniform distribution from which this sequence is drawn. At every later step *t*, each run resumes from its final configuration at step *t* − 1, which remains close to equilibrium because the parameters change only slightly between consecutive EM steps.

To improve mixing for the natural protein families, we perform each of their runs with a ladder of replicas that differ in the scale of the couplings, and exchange configurations between them. Writing the energy of Eq. 1 as *E*(**x**) = *E*_*h*_(**x**) + *E*_*J*_ (**x**), where *E*_*h*_ collects the fields and *E*_*J*_ the couplings, replica *r* of a ladder samples *P*_*r*_(**x**) ∝ exp[− (*E*_*h*_(**x**) + *λ*_*r*_*E*_*J*_ (**x**))], with coupling scales 1 = *λ*_0_ *> λ*_1_ *>* … *> λ*_*R*−1_ spaced geometrically. The replica at *λ*_0_ = 1 samples the component itself, whereas replicas at smaller *λ* sample flatter distributions and move between regions of sequence space more easily. After every sweep, neighboring replicas *r* and *r* + 1 exchange their configurations **x**_*r*_ and **x**_*r*+1_ using the Metropolis criterion with probability min{1, exp[(*λ*_*r*_ − *λ*_*r*+1_) (*E*_*J*_ (**x**_*r*_) − *E*_*J*_ (**x**_*r*+1_))]}, which leaves every *P*_*r*_ invariant. The field terms cancel in the Metropolis ratio because they do not depend on *λ*. Exchanges are attempted between the pairs (0, 1), (2, 3), … and (1, 2), (3, 4), … in alternate sweeps. Only the configurations of the *λ*_0_ = 1 replica are recorded, so the sample count *S* is the same as without replica exchange. We use *R* = 8 replicas with *λ*_*R*−1_ = 0.7 for both KaiB and RfaH. We did not use replica exchange for the simulated alignments because their components are small enough to mix well without it.

### Estimating log-likelihoods

While fitting a Potts mixture model with the EM gradient algorithm, we track the log-likelihood (Eq. 7) at every EM step on both training and validation sequences. We use it to assess convergence and select the best model from each random initialization. The log-likelihood of a single sequence **x** at step *t* is

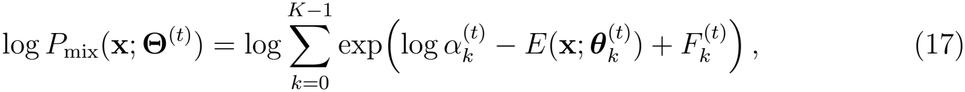

where 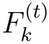 is the free energy of the Potts model of component *k* at that step. Unlike the partial memberships, Eq. 17 depends on the free energies themselves and not only on their differences within a step. MBAR, however, determines free energies only up to an additive constant shared by all states in the same calculation. If the free energies at different steps came from separate MBAR calculations, each step would carry its own constant, and log-likelihoods at different steps could not be compared to monitor convergence or to select the best model. To avoid this problem, at each step we estimate the free energies of all components ever visited in a single MBAR calculation, so that they share a single additive constant and the change in log-likelihood between consecutive steps is well defined. At EM step *t*, we pool samples from the *K*(*t* + 1) component Potts models obtained at steps 0 through *t* and solve the MBAR equations for the free energies of all these states. With these free energies, we evaluate Eq. 17 at every step for every sequence in the training and validation sets. At each step, we use the average over sequences as the log-likelihood of the set.

From each random initialization, we take the model at the step where its validation log-likelihood peaks. For the simulated alignments, fitted from five initializations, we report the initialization whose validation log-likelihood reaches the highest maximum. For KaiB and RfaH, we fitted ten initializations each for 300 EM steps. Their validation maxima lie within about one (KaiB) and two (RfaH) nats per sequence of each other, and they do not single out the initializations whose components separate the two folds: in only two of the ten KaiB initializations do the clusters of the two components drive AF2 and the MSA Transformer to the two different folds, and no RfaH initialization does so (Results and Supplementary Information). In six of the ten KaiB initializations, one cluster leads AF2 to the ground state (Supplementary Fig. 11), but in four of them this cluster consists of sequences closely related to the query (mean identity 0.75–0.78), sets of other sequences with the same identity to the query reproduce its ground-state predictions, and the MSA Transformer predicts few contacts of either state from it (Supplementary Figs. 10, 12, and 14). The two remaining initializations rank the sequences similarly (Spearman *ρ* = 0.96; Supplementary Table 2), and their ground-state clusters are no closer to the query than the MSA as a whole (Supplementary Fig. 12) and give MSA Transformer contacts more precise against the ground state than against the fold-switched state (Supplementary Table 3). We report the one whose clusters separate the folds most cleanly, judged from the AF2 and MSA Transformer predictions of its clusters, which ranks fourth of ten by validation log-likelihood.

As a control for the mixture, we also fitted a single Potts model to the KaiB and RfaH MSAs by maximum likelihood, using the gradient of Eq. 14 for a single component with every partial membership equal to one. We used the same learning rate, number of steps (300), and penalty on the fields and couplings as for the mixtures, and estimated the model term from a single Gibbs run per step without replica exchange, which records the same number of samples *S*. We analyzed each model at the step of maximum validation log-likelihood (step 295 for KaiB and 276 for RfaH) and scored its couplings as for the components of the mixture.

### Multiple sequence alignments

For KaiB and RfaH, we used the MSAs provided by the AlphaFold Protein Structure Database^57^ for UniProt entries Q79V61 (KaiB, 108 residues) and P0AFW0 (RfaH, 162 residues). We refer to MSAs from this database as AF2 MSAs. We converted each alignment to one symbol per query position by deleting insertions relative to the query, and replaced the ambiguous residue X with a gap. We then removed the sequences in which more than 25% of positions are gaps. This left 3,666 sequences of length *L* = 108 for KaiB and 6,427 sequences of length *L* = 162 for RfaH. We split each MSA at random into training (80%) and validation (20%) sets, and always placed the query sequence in the training set. All sequences were weighted equally.

### Simulated alignments

For the two-component alignment, we drew the fields 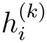 and couplings 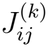 of each component *k* ∈ {0, 1} independently from *N* (0, 1), with *L* = 10 and *q* = 21. We then symmetrized each coupling matrix by replacing every entry 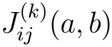 with the average of 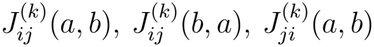, and 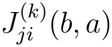, so that 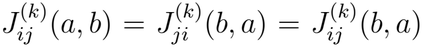. We sampled each component with the pairwise Gibbs sampler described above in a single run per component that starts from a random sequence, performs 10 burn-in sweeps, and then records one sequence per sweep. We took 21,000 sequences from component 0 and 9,000 from component 1, so that the alignment of *N* = 30,000 sequences contains the two components in the proportions *α*_0_ = 0.7 and *α*_1_ = 0.3. We split it at random into training (80%) and validation (20%) sets, so both sets contain the two components in similar proportions. Because a Potts model’s fields and couplings are determined by its distribution only up to a gauge transformation, which moves site-only terms between the couplings and the fields, we compare learned and true parameters after moving both to the zero-sum gauge, in which every coupling block *J*_*ij*_ averages to zero over the states of either site and the fields of every site average to zero: 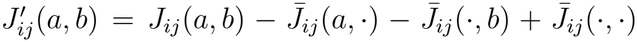 and 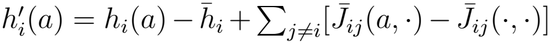, where a bar denotes the mean over the *q* states. We report the Pearson correlation between the learned and the true fields, and between the learned and the true couplings *J*_*ij*_(*a, b*) over *i < j* and *a* ≤ *b*. The single-component alignment of 30,000 sequences was generated in the same way but from one Potts model. For both alignments, we fitted two-component mixtures with the EM gradient algorithm from five random initializations for 500 EM steps each, sampling each component with 32 independent runs and without replica exchange. Because the simulated alignments are large enough to avoid overfitting, we fitted them without any penalty on the fields and couplings. We also fitted a single-component Potts model to both alignments by maximum likelihood with the same sampler, learning rate, and number of steps as for the mixture models.

For the coupling-only alignment, we drew the fields and couplings of both components as for the two-component alignment and then adjusted the fields of component 1, keeping its couplings fixed, until its single-site frequencies matched those of component 0. In each round, we sampled 20,000 sequences from component 1 and updated its fields as 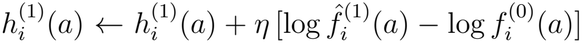, where 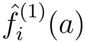 is the frequency of amino acid *a* at site *i* in the sample, 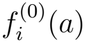 is the target frequency estimated from 200,000 sequences sampled from component 0, and *η* = 0.5. This raises the field of an amino acid that is too frequent, which lowers its frequency in the next sample, and vice versa. Every 10 rounds, we computed the mean total-variation distance between the site frequencies of the two components, 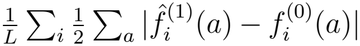, from 200,000 sequences of each, and stopped when it fell below 0.01. We then sampled the alignment, split it into training and validation sets, and fitted it exactly as for the two-component alignment.

### Independent-site mixture

As a control for the couplings, we fitted an independent-site (IS) mixture,

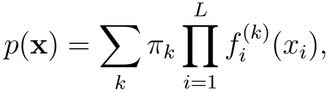

the Potts mixture with all couplings set to zero, in which each component *k* is a position-specific profile 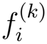 over the *q* = 21 states. We fitted it to the training sequences by the EM algorithm, which has closed-form updates for this model. The E-step computes the responsibility of each component for each sequence, and the M-step sets *π*_*k*_ to the mean responsibility and 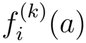 to the responsibility-weighted frequency of *a* at site *i*, with a pseudocount of 0.5 per state. Sequences were weighted uniformly, as for the Potts mixture. Each fit started from random responsibilities drawn from a uniform Dirichlet distribution and stopped when the relative change of the mean log-likelihood fell below 10^−10^ for the simulated alignments and 10^−9^ for KaiB (17 to 193 iterations). We ran 5 fits from independent initializations for the simulated alignments, which all converged to similar solutions; we used the one with the highest validation log-likelihood. We ran 50 fits for KaiB, which fall into three solutions by the Spearman correlation of their component preferences. The component preference under the IS mixture, Δ(**x**) = log[*π*_1_*p*_1_(**x**)] − log[*π*_0_*p*_0_(**x**)], takes the place of the Potts mixture’s in ranking sequences and building clusters.

### Scoring residue contacts

We score the coupling between positions *i* and *j* in a component from its coupling block *J*_*ij*_. We first restrict the block to the 20 amino acids, leaving out the gap symbol so that gaps do not contribute, and transform it to the zero-sum gauge,

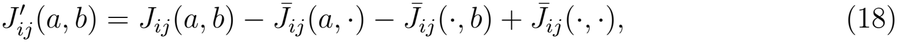

where 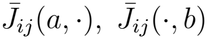, and 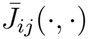 are the row, column, and overall means of the block over the 20 amino acids. We then summarize the block by its Frobenius norm 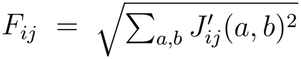, and set *F*_*ji*_ = *F*_*ij*_ and *F*_*ii*_ = 0. Finally, we apply the average-product correction (APC)^58^:

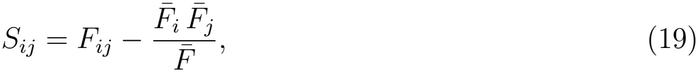

where 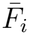 and 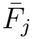 are the means of rows *i* and *j* of the *L* × *L* matrix *F* and 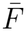 is the mean of all its entries. We rank residue pairs with |*i* − *j*| *>* 6 by *S*_*ij*_ and take the top-ranked pairs as the contacts predicted by the component.

We compare predicted contacts with reference contact maps derived from the experimental structures. A residue pair (*i, j*) with |*i* − *j*| *>* 6 is a reference contact if the distance between the *C*_*β*_ atoms of the two residues, or the *C*_*α*_ atom for glycine, is at most 10 Å. A contact is specific to a fold if it is a reference contact in that fold but not in the other, and shared if it is a reference contact in both folds. For KaiB, we compare the top *L/*2 = 54 pairs; 233 of the 5,151 pairs with |*i* − *j*| *>* 6 are contacts specific to the ground state and 252 to the fold-switched state, so 2.4 and 2.6 are expected by chance. For RfaH, we compare the top *L/*3 = 54 pairs, among which 0.8 contacts specific to each state are expected by chance. Because the RfaH NTD adopts the same fold in both states and the active-state structure (PDB 2LCL) contains only the CTD, we use the NTD block of the autoinhibited structure (PDB 5OND) as the reference for the NTD in both folds.

### Structure prediction with AlphaFold2

To form clusters, we ranked all sequences of the filtered alignment by the component preference score Δ(**x**) of the selected model. For AF2, a cluster of size *n* consists of the query sequence followed by the *n* lowest-scoring (cluster 0) or *n* highest-scoring (cluster 1) sequences other than the query. We swept *n* in increments of 25, from 25 to 2,000 for KaiB and from 25 to 1,000 for RfaH. We predicted structures from each cluster using the five `alphafold2_ptm` models of AlphaFold2 (AF2) via ColabFold 1.5.5^59^. The five predictions are ranked by their mean pLDDT. To test whether the components themselves encode the folds, we also formed clusters from MSAs simulated from the selected model. We took the sequences sampled by Gibbs sampling from each component at the selected EM step, thinned them evenly to 1,000 per component for KaiB and 500 per component for RfaH, pooled them, and ranked the pooled sequences by Δ(**x**). Clusters of size *n* were then taken from the two ends of this ranking as for the natural alignment, with the query sequence prepended, over the same range of *n*. A cluster therefore contains sequences from only one component as long as *n* does not exceed the number sampled from that component, and contains sequences from both components beyond it. We measured the RMSD between the *C*_*α*_ atoms of a prediction and an experimental structure after superposition, over residues 6–94 of the KaiB ground state (PDB 2QKE), 7–99 of the KaiB fold-switched state (PDB 5JYT), 115–162 of the RfaH active state (PDB 2LCL), and 119–153 of the RfaH autoinhibited state (PDB 5OND). For KaiB, these windows cover most of the protein and exclude only the disordered termini. For RfaH, these windows cover only the fold-switching CTD because the NTD adopts the same fold in both states and the active-state structure contains only the CTD. Because no experimental structure of the transient state of RfaH exists, we compared predictions with two AF2 predictions of that fold, the top two AF2 predictions from cluster 1 of the MSA sampled from seed 9 at *n* = 475, over residues 119–153, and report the smaller RMSD. The mean pLDDT reported for a prediction is the average over the residues of the RMSD window. For the random-subset control of KaiB, we drew *n* sequences without replacement from the filtered alignment 30 times for each *n* from 5 to 100 in increments of 5, prepended the query sequence, and predicted and analyzed their structures in the same way. For RfaH, we also predicted structures from the full MSA of the AlphaFold Protein Structure Database (7,759 sequences, before filtering) in the same way. All five predictions adopt the autoinhibited state, the top-ranked one at a *C*_*α*_ RMSD of 1.7 Å to it over the CTD window and 13.2 Å to the active state, with a mean pLDDT of 74.

### Contact prediction with the MSA Transformer

We predicted contacts from clusters of sequences with the MSA Transformer (ESM-MSA-1b, checkpoint `esm_msa1b_t12_100M_UR50S`)^36^, using its pretrained contact head. Because the memory required by the MSA Transformer grows with alignment depth, we reduced every cluster larger than 128 sequences to 128 by greedy diversity selection^36^, which keeps the query and then repeatedly adds the sequence with the largest mean Hamming distance to the sequences already selected. For the MSA Transformer, a cluster of size *n* consists of the query and the *n* −1 sequences at one end of the ranking, with *n* from 8 to 1,024 for KaiB and from 2 to 4,096 for RfaH. Clusters of up to 128 sequences were used in full, so for larger *n* the cluster size sets the pool of ranked sequences from which the 128 input sequences are chosen. From the predicted contact probabilities, we took the top *L* residue pairs with |*i* − *j*| *>* 6 as the predicted contacts and computed their precision against the reference contact maps of both folds. As a control, we formed random subsets of the same sizes by drawing sequences without replacement from the full alignment, prepended the query sequence, reduced them to 128 sequences in the same way, and report the mean and standard deviation of the precision over 30 independent draws.

### Control sequence sets for KaiB

Identity to the query is the fraction of the query’s non-gap positions at which a sequence has the same residue. Each control set of size *n* consists of the query and *n* − 1 other sequences, as do the clusters, and is compared with the ground-state-side cluster (the Δ cluster) of the same size. Identity-matched sets were drawn from outside the Δ cluster so that their identities to the query follow the distribution of the cluster’s, in bins of 0.02. For clade-matched sets, we grouped the sequences into clades by average-linkage clustering of their pairwise Hamming distances over all aligned positions, gaps included, cut at 62% or 50% identity, and replaced every member of the Δ cluster by a sequence drawn at random from its own clade outside the cluster. The two thresholds are conventional choices for closely related sequences, as used to construct the BLOSUM62 substitution matrix^60^, and for broad families, as used for UniRef50^61^. A sweep over thresholds from 80% to 40% is shown in Supplementary Fig. 9. If a member’s clade lay entirely inside the Δ cluster, so that no sequence of it remained to be drawn, we drew the replacement from the member’s clade at the next lower threshold (50% for the 62% clades), and if that clade also lay entirely inside the Δ cluster, from the rest of the MSA. Such replacements were rare for the 62% clades, 2–4 members per set for *n* ≤ 250 and 9 at *n* = 500, and never needed for the 50% clades. Random sets were drawn from the whole MSA, independently of the random subsets used as the control for the clusters, so their precisions differ slightly from those of the random subsets at the same *n*. The clusters, AF2 predictions, and sampled MSAs of the IS mixture were formed as for the Potts mixture, with Δ(**x**) of the IS mixture in place of that of the Potts mixture.

### Phylogenetic tree of KaiB

We built a maximum-likelihood tree of the filtered KaiB MSA with IQ-TREE 2^62^, with the substitution model selected by ModelFinder among LG, WAG, JTT, and Q.pfam^63^ by the Bayesian information criterion (Q.pfam+R9)^64^, and rooted it at its midpoint.

### Secondary chemical shifts

We compared AF2 predictions of RfaH with the backbone chemical shifts measured for the isolated RfaH CTD in its transient state B (BMRB entry 52719) and its major, all-*β* state A (BMRB entry 52718)^50^. Because the experimental shifts were measured on a construct of RfaH residues 101–162, we cut each full-length prediction to these residues when predicting its chemical shifts. We added hydrogen atoms to each predicted structure with Reduce^65^ and predicted its backbone chemical shifts with SPARTA+^51^. We converted both sets of shifts to secondary shifts Δ*δ* = *δ* − *δ*_rc_ by subtracting the same random-coil shift *δ*_rc_ of each residue type^66^. The experimental and predicted shifts were matched by residue number in the full-length RfaH numbering, and we report the Pearson correlation coefficient and the root-mean-square error between the experimental and predicted secondary shifts. We assigned the secondary structure of each predicted structure with DSSP^67^, reduced to helix, strand, and other. The prediction of the transient state shown in the main text is the top-ranked prediction from cluster 1 of the simulated MSA at *n* = 475, one of the two transient-state references defined in the AlphaFold2 subsection above. To assess the fold rather than a single prediction, we applied the same analysis to all predictions of the selected RfaH model, from both the natural and the simulated MSA and of all five AF2 ranks, that adopt this CTD fold (*C*_*α*_ RMSD ≤ 3 Å over residues 119–153 to either transient-state reference) with a mean pLDDT of at least 60 over those residues, 107 predictions in all. For comparison, we also applied the same analysis to the second-ranked prediction of the same cluster, which packs its CTD differently, and to the top-ranked predictions of the natural MSA from cluster 1 at *n* = 175 (transient state), cluster 0 at *n* = 50 (active state), and cluster 1 at *n* = 1,000 (autoinhibited state).

### Paralog families of RfaH

We labelled each sequence of the RfaH alignment as RfaH, NusG, or UpxY from the protein and gene names of its UniProtKB entry^68^, retrieved with the UniProt ID-mapping service. Entries whose name contains RfaH (or whose gene is *rfaH* ), UpxY, or NusG (or whose gene is *nusG* ) were labelled accordingly, which labelled 787 sequences (544 RfaH, 191 NusG, and 52 UpxY). Most of the rest are no longer in UniProtKB. Every other sequence took the label of its most identical labelled sequence, identity being computed over the positions at which both are non-gap. This rule recovers the labels of the labelled sequences with a leave-one-out accuracy of 0.84. To measure how well a fit separates RfaH from NusG, we computed the area under the ROC curve of Δ(**x**) for the sequences labelled from UniProt (543 RfaH and 191 NusG, the query excluded), taking the sign of Δ(**x**) that gives the larger value. For the family controls of cluster 0 of seed 9 (Supplementary Fig. 18), we formed, at each size *n* = 25, 50, 100, 150, 250, and 400, two ranked sets, from the *n* top-ranked NusG sequences of its ranking and from the *n* top-ranked sequences that are not NusG, and two kinds of randomly drawn sets, ten drawn at random from the NusG sequences only and ten from the RfaH sequences only.

### Grouping and labelling the ten fits

To compare the ten fits of KaiB and of RfaH, we grouped the fits of each protein by average-linkage clustering of the absolute Spearman correlations of their component preferences Δ(**x**) over all sequences, with a cutoff of 0.8, so that fits in the same group rank the sequences with an average absolute correlation of at least 0.8. Because the labels of the two components are arbitrary, we then labelled the components of every fit. For KaiB, every fit was labelled so that its ranking correlates positively with that of the fit analyzed in the main text. For RfaH, we labelled the fits group by group: for the first fit of each group, cluster 0 is the end of the ranking with more NusG sequences among its first 100, and every other fit of a group is labelled so that its ranking correlates positively with that of the first fit of its group.

## Acknowledgements

This work was supported by the National Institutes of Health (R35GM159878). The authors acknowledge the Tufts University High Performance Compute Cluster, which was utilized for the research reported in this paper.

## Supplementary Information

For the simulated MSAs: parameters learned from the standard simulated MSA, comparison of a single Potts model and the Potts mixture model, the Potts mixture model fitted to an MSA simulated from a single Potts model, the components of the simulated MSAs and their recovery by the Potts and the independent-site mixtures, and the Potts mixture model fitted to an MSA whose components differ only in their couplings. For KaiB: training of the analyzed fit, a single Potts model fitted to its MSA, AF2 predictions from random subsets, clade-matched sets over a range of clade thresholds, and the independent-site mixtures; a comparison of the ten fits, with the correlations of their component preferences and their grouping into sets of similar solutions, the MSA Transformer and AF2 predictions from their clusters and a summary of the fits, from which seeds 2 and 3 were selected, component preference against identity to the query, a comparison of seeds 3 and 9, and controls for the near-query cluster of seed 9. For RfaH: training of the analyzed fit, correlations between and a summary of the ten fits, MSA Transformer and AF2 predictions from the clusters of all ten fits, paralog-family controls, and chemical shifts of the predicted states, including the transient-state fold and its residue-by-residue errors.

## Code availability

The code for fitting Potts mixture models by the EM gradient algorithm and for ranking and clustering sequences by the component preference score is available at https://github.com/DingGroup/PottsMixtureModel.

## Data availability

The multiple sequence alignments analyzed in this study, obtained from the AlphaFold Protein Structure Database for UniProt entries Q79V61 (KaiB) and P0AFW0 (RfaH), are available at https://github.com/DingGroup/PottsMixtureModel, together with the code that generates the simulated alignments and reproduces all results. The reference structures are available from the Protein Data Bank under accession codes 2QKE, 5JYT, 2LCL, and 5OND, and the chemical shifts of the RfaH C-terminal domain from the Biological Magnetic Resonance Data Bank under entries 52718 and 52719.

## Author contributions

J.D. and X.D. conceived and designed the study and developed the Potts mixture model and its software. J.D., C.W., and X.D. performed the analyses. J.D. and X.D. wrote and edited the manuscript. X.D. supervised the project and acquired funding.

## Supplementary Information

### Validation on simulated MSAs

**Supplementary Figure 1:**
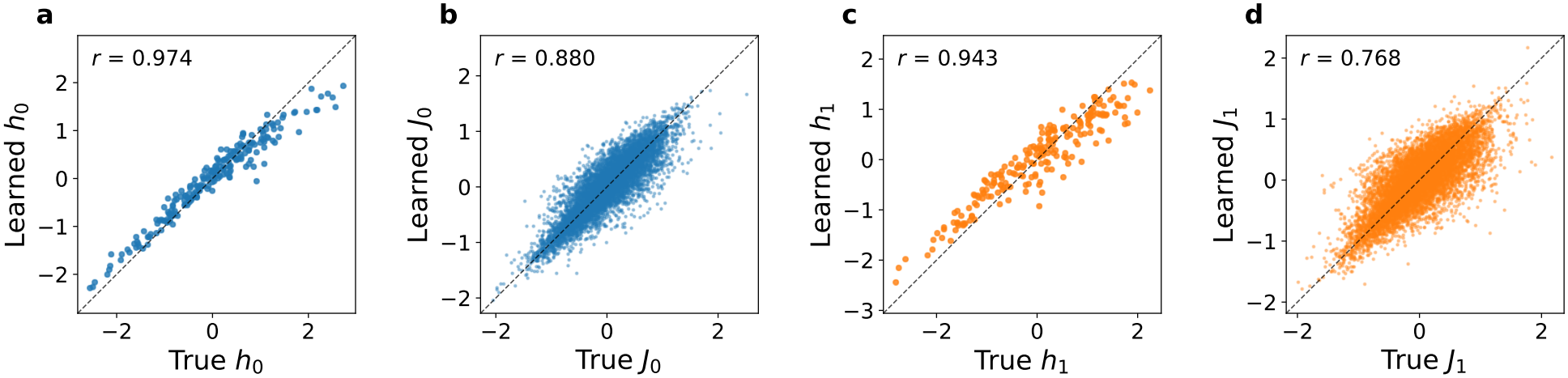
Parameters learned by the Potts mixture model from the simulated MSA (Fig. 1b–g) against the true parameters. (a–d) Learned versus true *h*_0_, *J*_0_, *h*_1_, and *J*_1_ of the selected model, in the zero-sum gauge (Methods), with Pearson correlation coefficients; the dashed line is *y* = *x*.

**Supplementary Figure 2:**
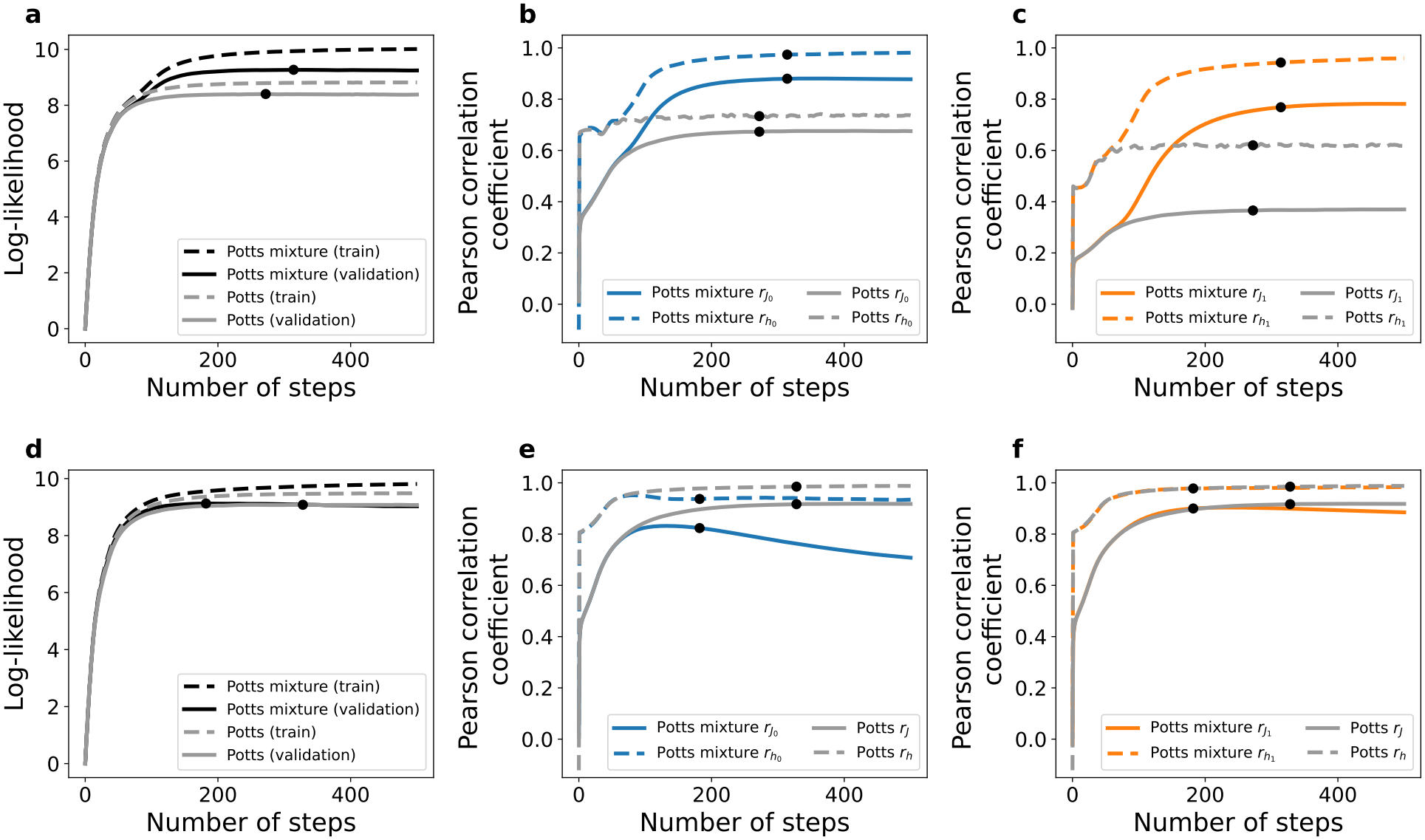
Comparison of a single Potts model and the Potts mixture model on simulated MSAs. In all panels the single Potts model is shown in gray and the Potts mixture model in color, with its two components in blue and orange. Black dots mark the values at the step of maximum validation log-likelihood, at which each model is selected. (a–c) Both models fitted to an MSA of *N* = 30,000 sequences of length *L* = 10 sampled from a two-component Potts mixture model. (a) Log-likelihood on the training (dashed) and validation (solid) sets as a function of training step, relative to its value at initialization. (b) Pearson correlation coefficients, in the zero-sum gauge (Methods), between the parameters learned by each model and the true parameters of component 0, for the couplings (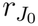, solid) and the fields (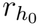, dashed). (c) Same as (b) but for the true parameters of component 1. (d– f ) Same as (a–c) but for an MSA of the same size sampled from a single Potts model, which has only one set of true parameters. In (e) and (f ), the single Potts model and each mixture component are compared with that set, i.e., 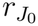 and 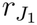 are the correlations of the two mixture components with the same true couplings, 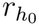 and 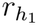 are the correlations of the two mixture components with the same true fields, and *r*_*J*_ and *r*_*h*_ are the correlations of the single Potts model with the same true couplings and fields, respectively.

**Supplementary Figure 3:**
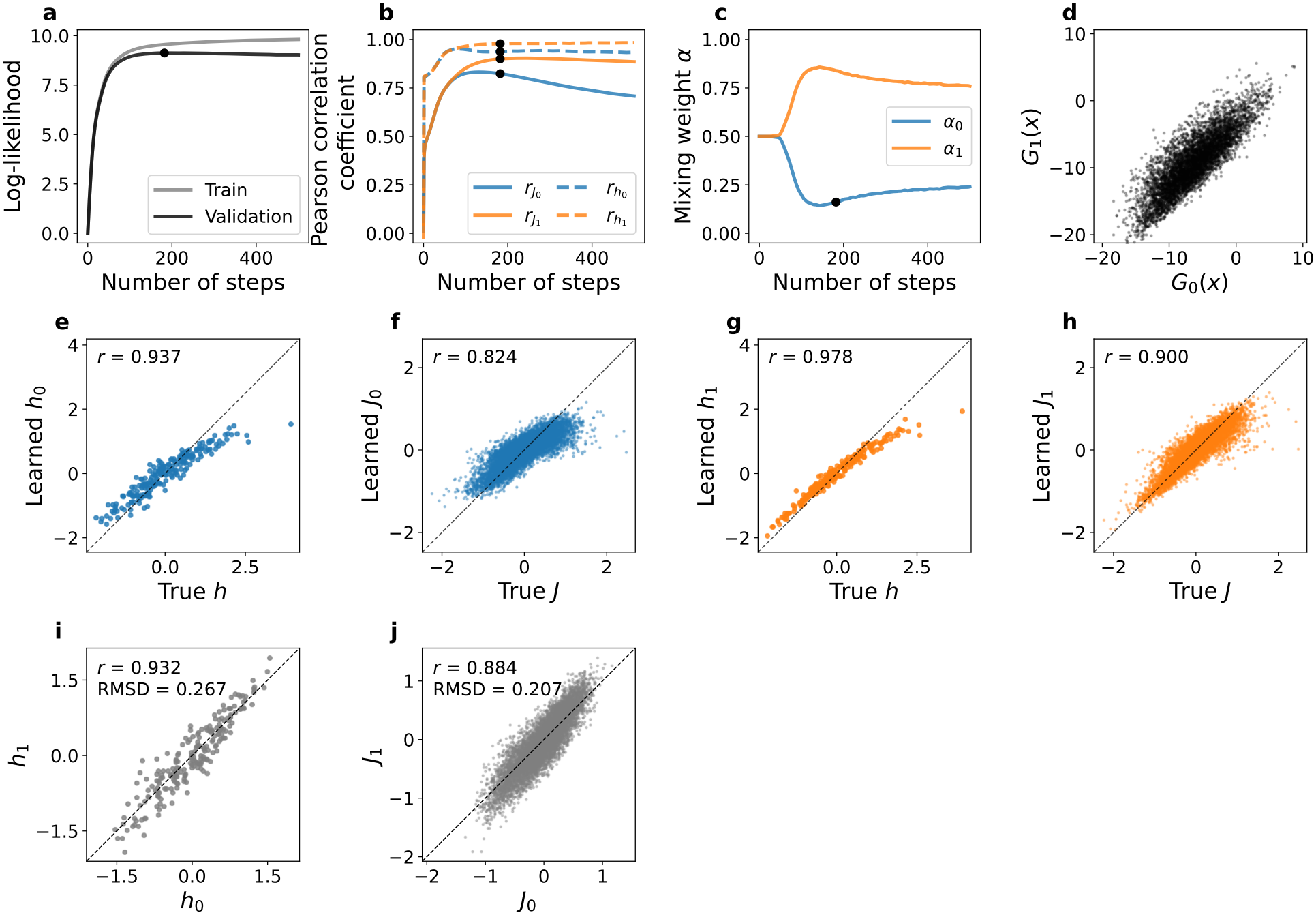
Potts mixture model fitted to an MSA simulated from a single Potts model. A two-component model was fitted to an MSA of *N* = 30,000 sequences of length *L* = 10, which therefore contains only one state. (a) Log-likelihood on the training (gray) and validation (black) sets as a function of training step, relative to its value at initialization. The black dot marks the step of maximum validation log-likelihood, at which the model is selected for panels (d–j). (b) Pearson correlation coefficients, in the zero-sum gauge (Methods), between the learned and the true parameters, for the couplings (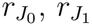; solid) and the fields (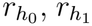; dashed) of the two components. (c) Estimated mixture weights 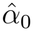 and 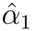 as a function of training step. (d) Effective energies *G*_0_(x) and *G*_1_(x) assigned by the two learned components to each sequence. All sequences come from the same Potts model, so there are no true component labels. (e–h) Learned versus true parameters for *h*_0_, *J*_0_, *h*_1_, and *J*_1_ in the zero-sum gauge, with Pearson correlation coefficients; the dashed line is *y* = *x*. (i, j) Fields (i) and couplings (j) of the two learned components plotted against each other in the zero-sum gauge, with the Pearson correlation coefficient and root-mean-square deviation. The dashed line is *y* = *x*, and only coupling elements with *i < j* are shown. The two components converge to similar parameters (i, j).

**Supplementary Figure 4:**
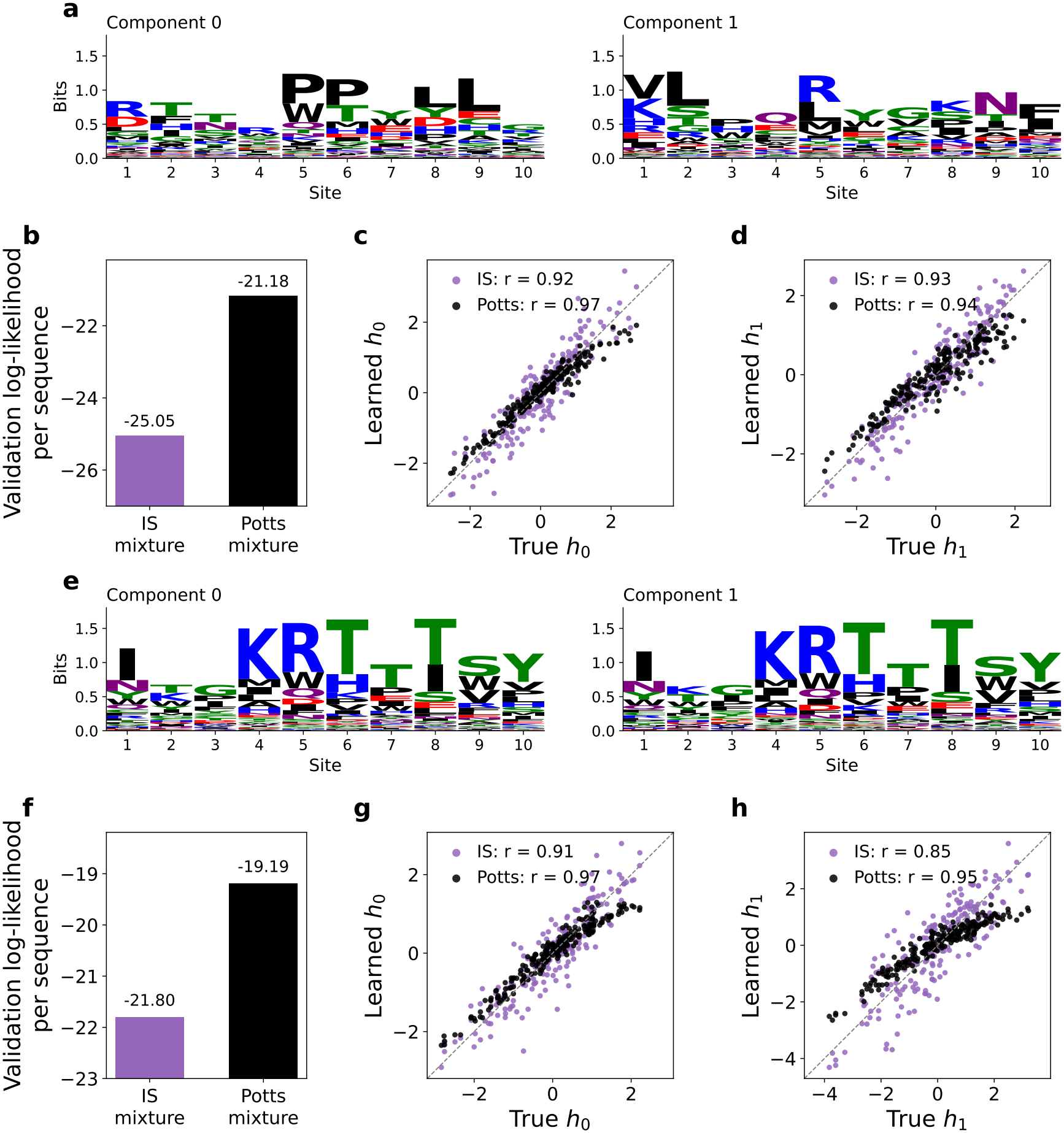
Components of the two simulated MSAs, as recovered by the Potts mixture and the independent-site (IS) mixture. Top (a–d): the standard simulation, whose components differ in fields and couplings. Bottom (e–h): the coupling-only simulation, whose components have the same site frequencies (Methods). (a, e) Sequence logos^1,2^ of components 0 (left) and 1 (right). (b, f ) Validation log-likelihood per sequence under the IS mixture (purple) and the Potts mixture (black). (c, d, g, h) Learned against true fields of components 0 (c, g) and 1 (d, h) in the zero-sum gauge (Methods), with Pearson correlation coefficients; the dashed line is *y* = *x*.

**Supplementary Figure 5:**
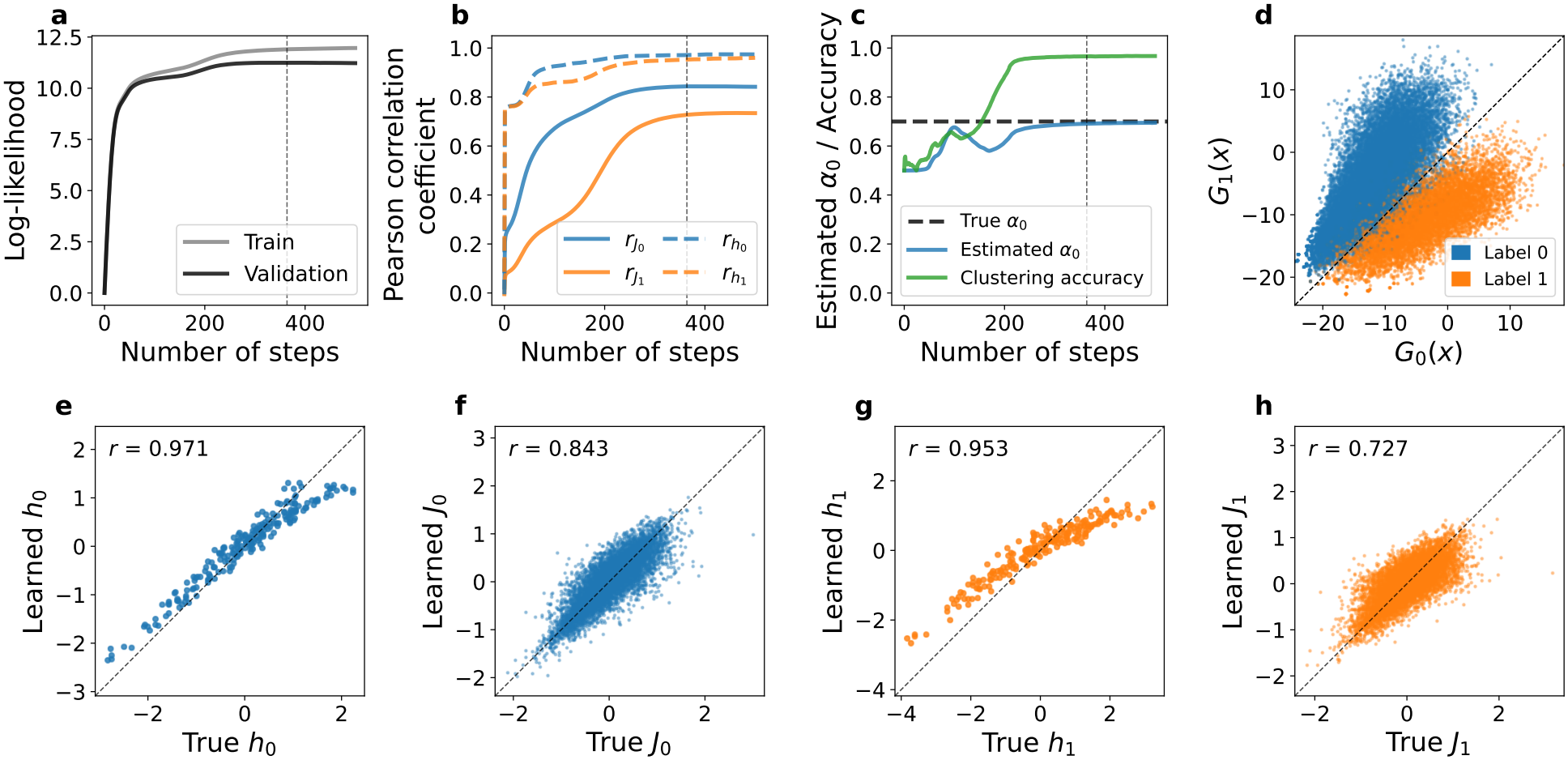
Potts mixture model fitted to an MSA simulated from a two-component mixture whose components differ only in their couplings. The MSA has *N* = 30,000 sequences of length *L* = 10 sampled from a two-component Potts mixture model with *α*_0_ = 0.7, in which the fields of component 1 were adjusted until its site frequencies matched those of component 0 (coupling-only simulation; Methods). (a) Log-likelihood on the training (gray) and validation (black) sets as a function of training step, relative to its value at initialization. The dashed vertical line marks the step of maximum validation log-likelihood, at which the model is selected for panels (d–h). (b) Pearson correlation coefficients, in the zero-sum gauge (Methods), between the learned and the true parameters, for the couplings (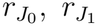; solid) and the fields (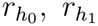; dashed) of the two components. (c) Estimated mixture weight 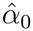 (blue) and clustering accuracy (green); the horizontal dashed line marks the true weight. The accuracy rises only as the couplings are recovered (b). (d) Effective energies *G*_0_(x) and *G*_1_(x) assigned by the two learned components to each sequence in the training and validation sets, colored by the generating component (blue, component 0; orange, component 1). The dashed line is the decision boundary *G*_0_(x) = *G*_1_(x). (e–h) Learned versus true parameters for *h*_0_, *J*_0_, *h*_1_, and *J*_1_ in the zero-sum gauge, with Pearson correlation coefficients; the dashed line is *y* = *x*.

### Application to KaiB

**Supplementary Figure 6:**
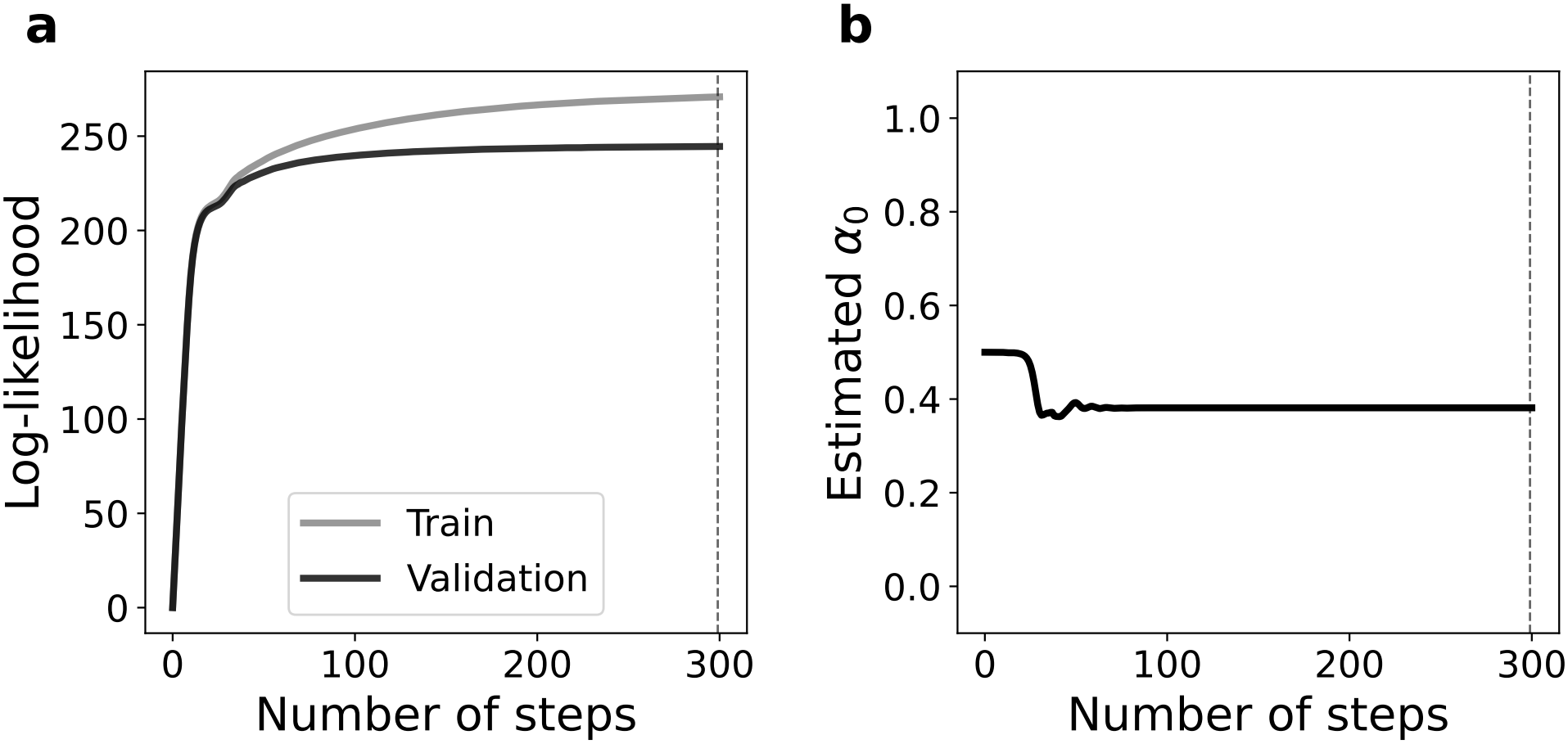
Training of the Potts mixture model analyzed for KaiB (Fig. 2). (a) Log-likelihood of the training (gray) and validation (black) sets, relative to its value at initialization, as a function of training steps. (b) Estimated mixture weight 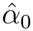 as a function of training steps; it stays near 0.5 for the first ∼24 steps and then converges to ≈ 0.38. The dashed vertical line marks the step at which the validation log-likelihood is maximized, where the model is selected for analysis.

**Supplementary Figure 7:**
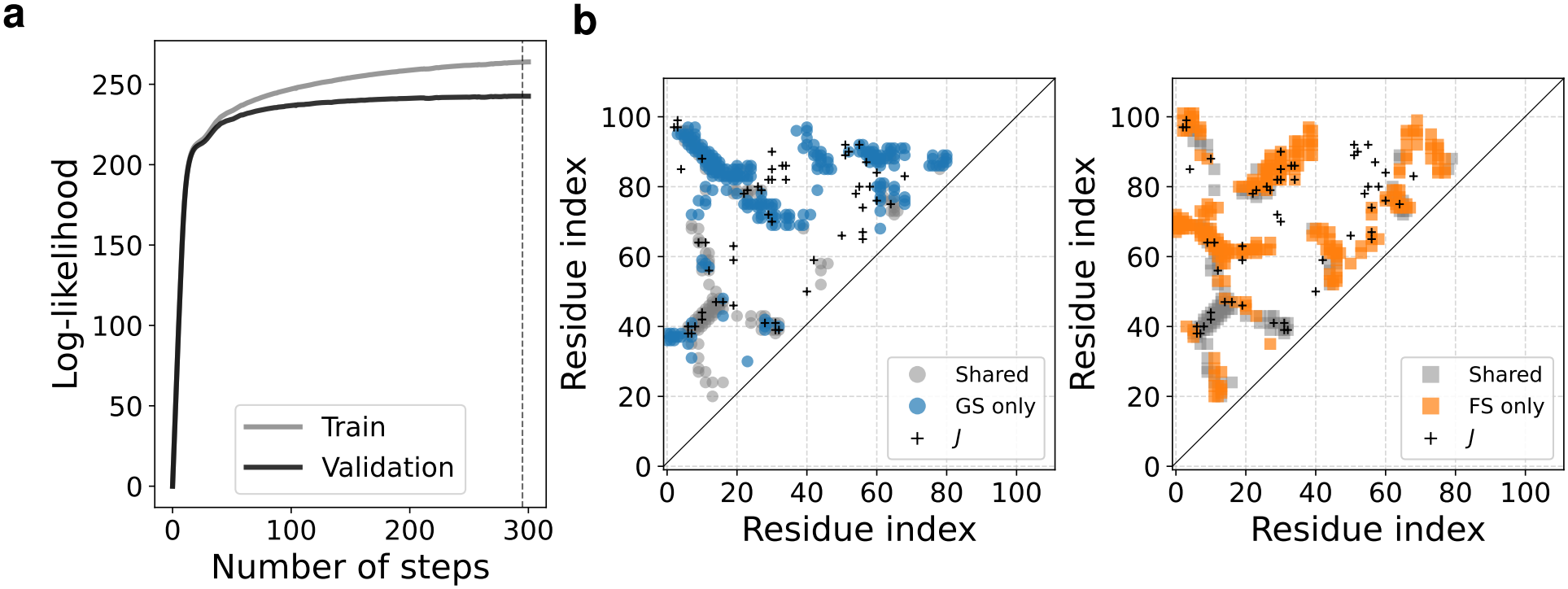
Single Potts model fitted to the KaiB MSA, with the same penalty on the fields and couplings as the Potts mixture (Methods). (a) Log-likelihood on the training (gray) and validation (black) sets as a function of training step, relative to its value at initialization. The dashed vertical line marks the step of maximum validation log-likelihood, at which the model is selected for panel (b). (b) Predicted contacts from the single coupling matrix *J* (black pluses) overlaid on the contact maps of the ground state (GS; blue circles) and the fold-switched state (FS; orange squares).

**Supplementary Figure 8:**
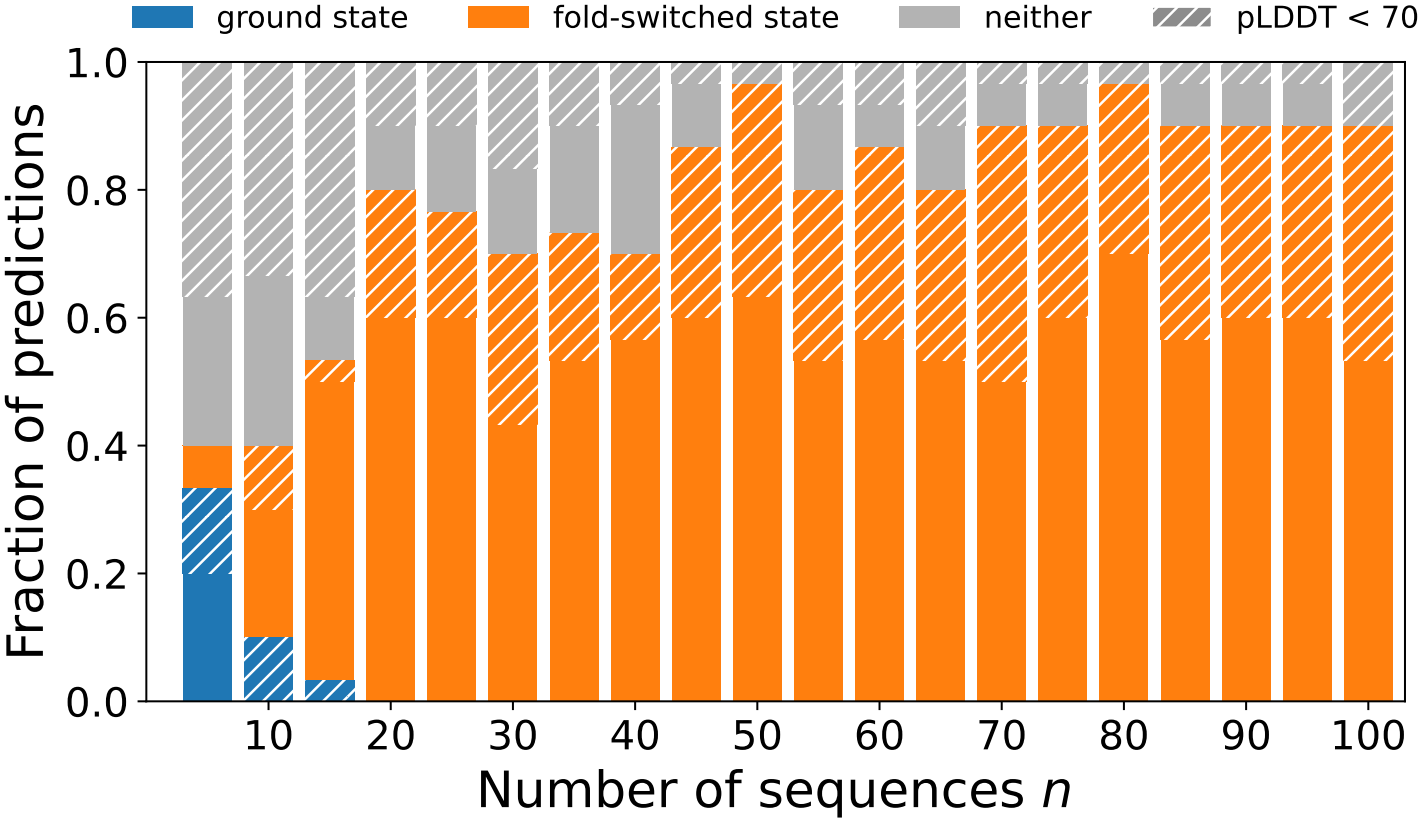
AF2 predictions from random subsets of the KaiB MSA. For each size *n* from 5 to 100 in increments of 5, *n* sequences were drawn at random from the MSA 30 times and supplied to AF2^3^ through ColabFold^4^ together with the query sequence (Methods). Each bar shows the fraction of the 30 top-ranked predictions within 3 Å *C*_*α*_ RMSD of the ground state (blue) or of the fold-switched state (orange), or of neither (gray); the hatched part of each color is the predictions with mean pLDDT below 70. Random subsets yield the ground state only for *n* ≤ 15 (10, 3, and 1 of 30 draws at *n* = 5, 10, and 15), mostly at low confidence, and the fold-switched state in most draws for *n* ≥ 20.

**Supplementary Figure 9:**
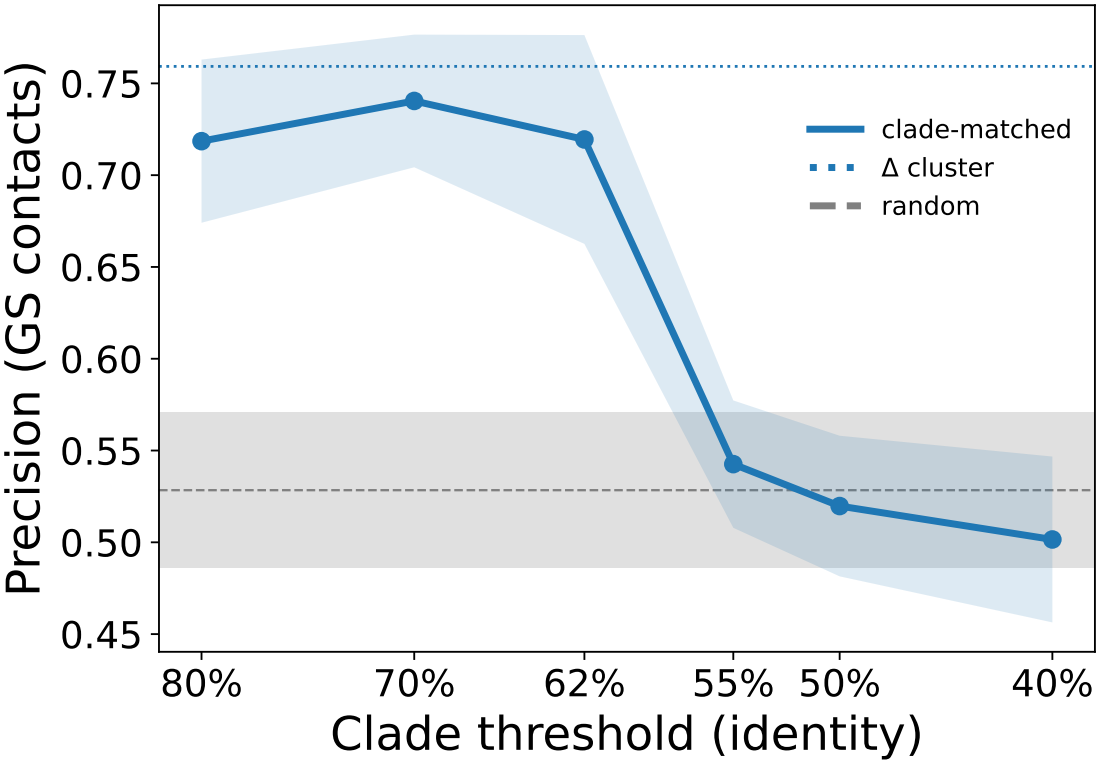
Clade-matched sets of the KaiB ground-state-side cluster over a range of clade thresholds, at cluster size *n* = 32. Every member of the Δ cluster (cluster 0 of Potts seed 3) was replaced by a random sequence of its own clade from outside the cluster, with clades cut from average-linkage clustering of the MSA at 80%, 70%, 62%, 55%, 50%, and 40% identity (1,818, 982, 498, 226, 108, and 7 clades), and the MSA Transformer^5^ predicted contacts from the resulting set. The solid line (clade-matched) shows the precision of the top-*L* contacts against all the contacts of the ground state, mean over 30 draws at each threshold, with a band of ±1 standard deviation. The dotted line marks the precision of the Δ cluster itself (0.76), and the gray dashed line and band the mean and standard deviation of 30 random sets of the same size (0.53 ± 0.04). At 80% and 70%, many clades lie entirely inside the cluster, so on average 11 and 4 members per set were replaced from a coarser clade (Methods). The ground-state signal survives replacement within clades down to 62% identity (0.72–0.74) and is lost at 55% and below (0.50–0.54).

**Supplementary Table 1:**
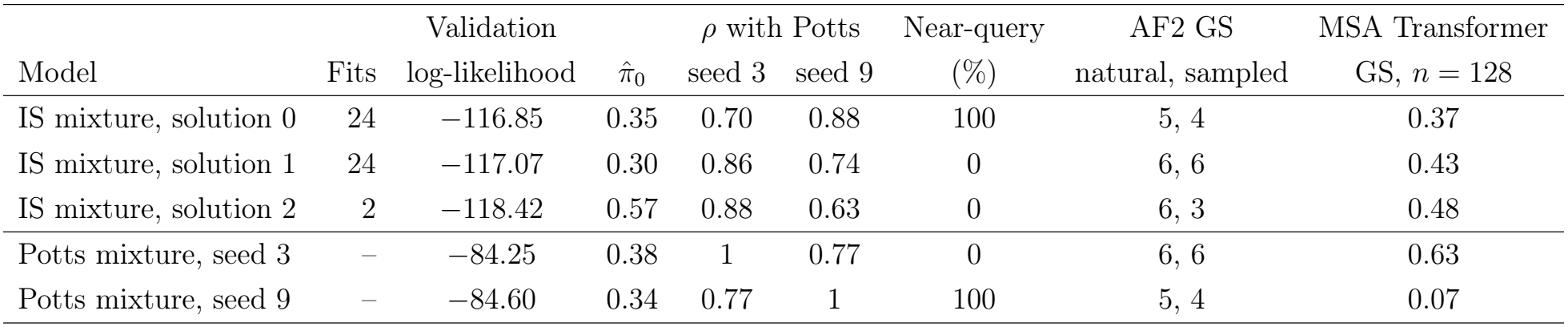
Independent-site (IS) mixtures fitted to the KaiB MSA. The IS mixture was fitted by expectation–maximization to the training sequences from 50 random initializations, which converged to three solutions (groups of fits whose component preferences Δ(**x**) agree with a Spearman correlation of at least 0.98), ordered by validation log-likelihood. The components of every model are labelled so that Δ(**x**) correlates positively with that of Potts seed 3, and the ground-state side is the side of its ground-state cluster. Fits: number of the 50 fits that converged to the solution. Validation log-likelihood: per sequence, on the validation set; for the Potts mixtures, the maximum over training of the log-likelihood estimated with MBAR^6,7^ relative to the initial model (Supplementary Table 3), placed on an absolute scale by adding the log-likelihood of the nearly uniform initial model, −*L* log *q* = −328.81. 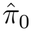: weight of the component on the ground-state side. *ρ*: Spearman correlation between Δ(**x**) and that of Potts seeds 3 and 9 over all sequences. Near-query: percentage of the 156 sequences with identity to the query of at least 0.7 on the ground-state side. AF2 GS: number of the six sizes *n* = 25, 50, 100, 250, 500, and 1,000 at which the top-ranked prediction from the ground-state-side cluster is within 3 Å of the ground state, for the natural MSA and for an MSA sampled from the model. MSA Transformer GS: precision of the top-*L* contacts predicted from the ground-state-side cluster of size 128 against the ground state; random subsets of the same size give 0.52. Potts seeds 3 and 9, which correspond to IS solutions 1 and 0, are listed for comparison; –, not applicable.

|  |  | Validation |  | *ρ* with Potts |  | Near-query | AF2 GS | MSA Transformer |
| Model | Fits | log-likelihood | *π̂*<sub>0</sub> | seed 3 | seed 9 | (%) | natural, sampled | GS, *n* = 128 |
|---|---|---|---|---|---|---|---|---|
| IS mixture, solution 0 | 24 | −116.85 | 0.35 | 0.70 | 0.88 | 100 | 5, 4 | 0.37 |
| IS mixture, solution 1 | 24 | −117.07 | 0.30 | 0.86 | 0.74 | 0 | 6, 6 | 0.43 |
| IS mixture, solution 2 | 2 | −118.42 | 0.57 | 0.88 | 0.63 | 0 | 6, 3 | 0.48 |
| Potts mixture, seed 3 | – | −84.25 | 0.38 | 1 | 0.77 | 0 | 6, 6 | 0.63 |
| Potts mixture, seed 9 | – | −84.60 | 0.34 | 0.77 | 1 | 100 | 5, 4 | 0.07 |

### Comparison of ten Potts mixture fits of KaiB

#### The ten fits fall into five sets of similar solutions

We fitted the Potts mixture model to the KaiB MSA with the EM gradient algorithm from ten random initializations (seeds 0–9). As is common for mixture models, the fits converged to different local optima of the log-likelihood, and their maximum validation log-likelihoods lie within about one nat per sequence of each other. For the simulated MSAs, the fit with the highest validation log-likelihood recovers the generating model, but for KaiB the validation log-likelihood is a less reliable guide for choosing a fit: the KaiB MSA is far smaller relative to the number of parameters and leaves fewer sequences for validation, and the fit with the highest validation log-likelihood, seed 1, does not separate the two states (below). Many of the fits, however, rank the sequences similarly. We therefore grouped them by the Spearman correlation of their component preferences Δ(**x**) over all sequences other than the query, using average-linkage clustering with a cutoff of 0.8 (Methods). This yields five sets: seeds 2 and 3, seeds 4, 5, 7, and 9, and seeds 6 and 8, whose rankings are nearly identical within each set (*ρ* ≥ 0.96), and seeds 0 and 1, each of which forms a set of its own (Supplementary Table 2).

**Supplementary Table 2:** Spearman correlation of the component preference Δ(**x**) between the ten Potts mixture models fitted to the KaiB MSA from different random initializations (seeds 0–9), over all 3,665 sequences other than the query. Because the labels of the two components are arbitrary, the components of every model are labelled so that its ranking correlates positively with that of seed 3, the model analyzed in the main text. A positive correlation therefore means that two models rank the sequences in the same direction. Lines separate the groups, and the correlations within each group are shaded. The same groups and labels are used in Supplementary Table 3 and Supplementary Figs. 11, 10, and 12.

| Seed | 2 | 3 | 4 | 5 | 7 | 9 | 6 | 8 | 0 | 1 |
|---|---|---|---|---|---|---|---|---|---|---|
| 2 | 1 |  |  |  |  |  |  |  |  |  |
| 3 | 0.96 | 1 |  |  |  |  |  |  |  |  |
| 4 | 0.73 | 0.78 | 1 |  |  |  |  |  |  |  |
| 5 | 0.78 | 0.81 | 0.96 | 1 |  |  |  |  |  |  |
| 7 | 0.72 | 0.77 | 1.00 | 0.96 | 1 |  |  |  |  |  |
| 9 | 0.72 | 0.77 | 1.00 | 0.96 | 1.00 | 1 |  |  |  |  |
| 6 | 0.50 | 0.54 | 0.78 | 0.74 | 0.80 | 0.78 | 1 |  |  |  |
| 8 | 0.52 | 0.56 | 0.80 | 0.76 | 0.82 | 0.80 | 0.98 | 1 |  |  |
| 0 | 0.43 | 0.43 | 0.20 | 0.23 | 0.19 | 0.20 | −0.03 | −0.01 | 1 |  |
| 1 | 0.81 | 0.76 | 0.49 | 0.55 | 0.47 | 0.48 | 0.25 | 0.28 | 0.49 | 1 |

#### Seeds 2 and 3 were selected by the MSA Transformer and AF2 predictions of their clusters

Because the validation log-likelihood is a less reliable guide for KaiB, we selected among the fits by what their clusters lead the MSA Transformer and AF2 to predict (Supplementary Table 3; Supplementary Figs. 10 and 11). We required a fit to have a cluster that meets all three of the following criteria: (i) the MSA Transformer predicts from the cluster contacts more precise against the ground state than against the fold-switched state, (ii) these contacts are also more precise against the ground state than those predicted from random subsets of the same size, and (iii) the cluster leads AF2 to the ground state.

Only seeds 2 and 3 have such a cluster. In both fits, the MSA Transformer contacts of cluster 0 at *n* = 32 are more precise against the ground state (0.75–0.76) than against the fold-switched state (0.56–0.66) and than those of random subsets against the ground state (0.50), and cluster 0 leads AF2 to the ground state at most of the ten sizes *n* ≤ 250 (7 for seed 2 and 10 for seed 3). In seeds 4, 5, 7, and 9, cluster 0 also leads AF2 to the ground state, but it fails criteria (i) and (ii): the MSA Transformer predicts from it few contacts of either state (precision 0.19–0.25 against the ground state and 0.26–0.40 against the fold-switched state). In seeds 6, 8, 0, and 1, no cluster meets criteria (i) and (iii): the MSA Transformer contacts of both clusters favor the fold-switched state, and the clusters rarely or never lead AF2 to the ground state. Of the two selected fits, the main text analyzes seed 3, whose clusters separate the two states most cleanly; seeds 2 and 3 rank second and fourth of the ten fits by validation log-likelihood.

**Supplementary Figure 10:**
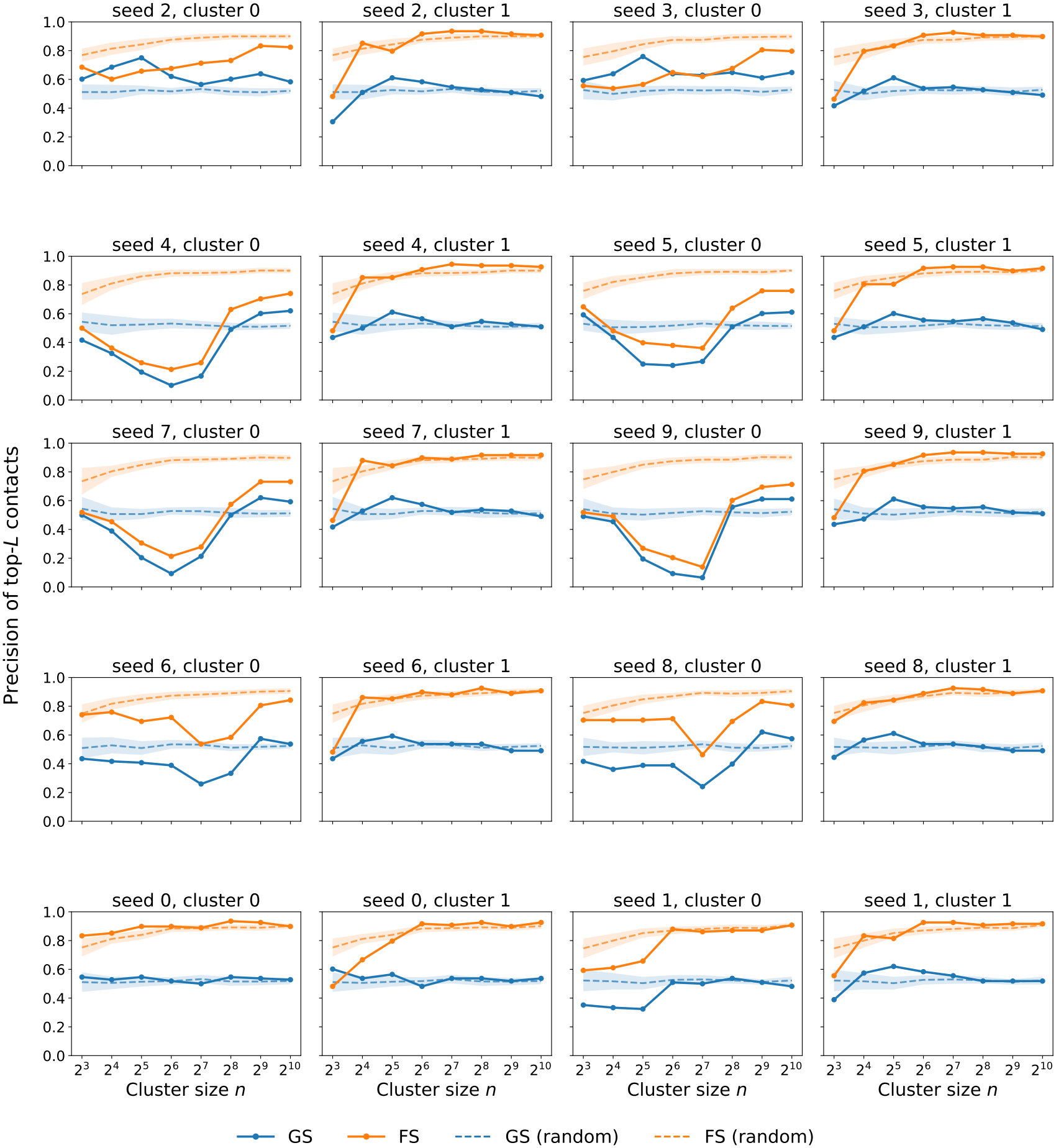
MSA Transformer contact predictions from the clusters of all ten Potts mixture models fitted to the KaiB MSA. For each model, clusters of size *n*, from 8 to 1,024, were taken from either end of the Δ(x) ranking (cluster 0, the lowest-scoring sequences; cluster 1, the highest-scoring), each consisting of the query sequence and the *n* − 1 sequences at that end, and reduced to 128 sequences by greedy diversity selection when larger (Methods). Components are relabelled as in Supplementary Fig. 11. Each panel shows the precision of the top-*L* predicted contacts against the contact maps of the ground state (GS, blue) and the fold-switched state (FS, orange) for one cluster of one model (solid), and the mean (dashed) and standard deviation (shaded) over 30 random subsets of the MSA of the same size. Rows group the models as in Supplementary Table 3; the panels of seed 3 are those of Fig. 3b,e. Only for seeds 2 and 3 does a cluster give contacts more precise against the ground state than against the fold-switched state at small *n*. For seeds 4, 5, 7, and 9, the cluster of sequences closely related to the query gives low precision against both states at intermediate *n*.

**Supplementary Figure 11:**
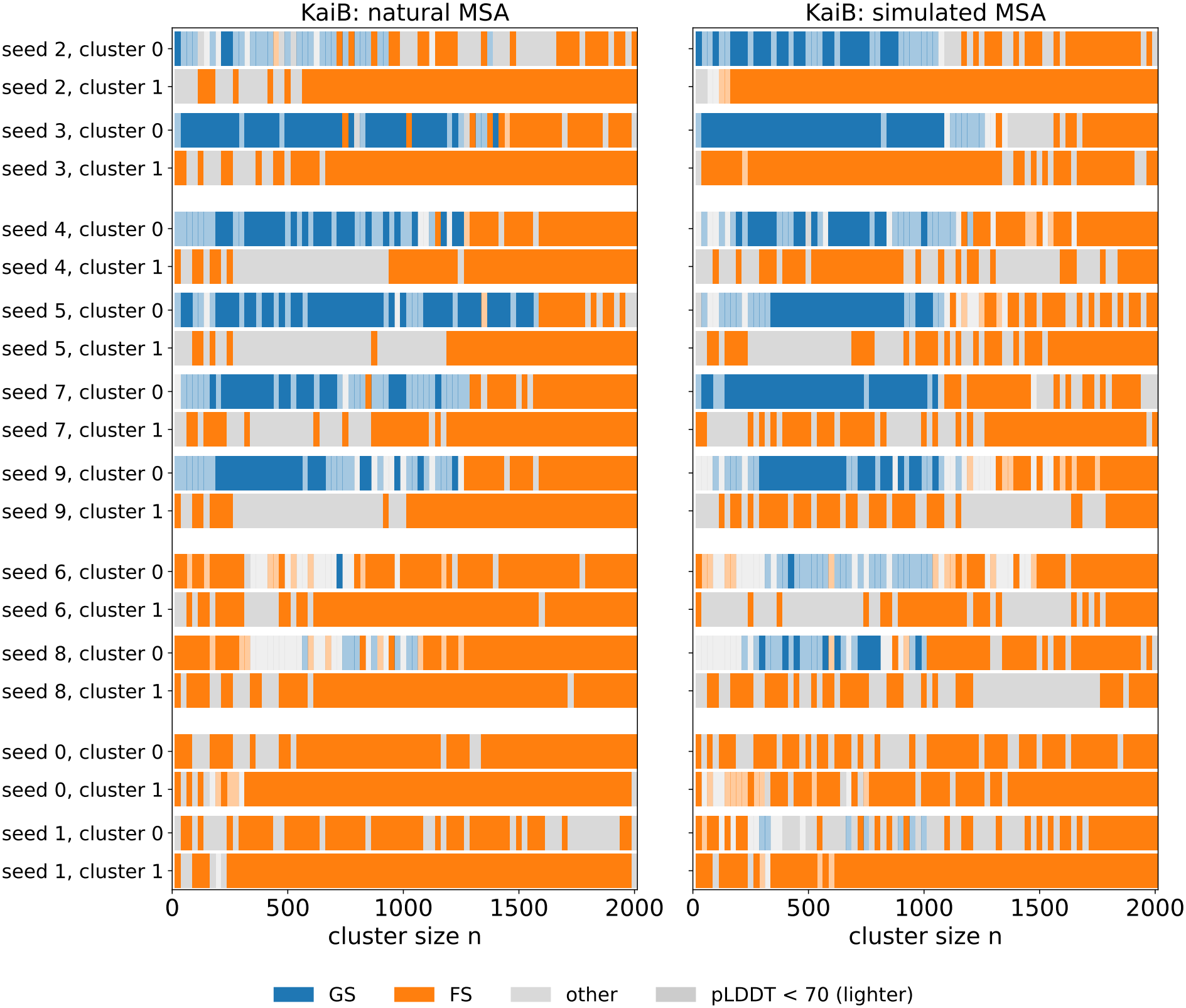
AF2 predictions from the clusters of all ten Potts mixture models fitted to the KaiB MSA (seeds 0–9). For each model, clusters of size *n*, from 25 to 2,000 in increments of 25, were taken from either end of the Δ(x) ranking, with the query sequence prepended; the components of each model are relabelled so that its ranking correlates positively with that of seed 3, so that cluster 0 is always the end corresponding to the ground-state cluster of seed 3. Left: the natural MSA. Right: an MSA of 1,000 sequences sampled from each component. Rows group the models as in Supplementary Table 3. Each cell is the top-ranked AF2 prediction at that size, colored by the reference within 3 Å *C*_*α*_ RMSD (blue, ground state; orange, fold-switched state) or gray if neither, and lighter when its mean pLDDT is below 70. Seeds 2, 3, 4, 5, 7, and 9 each have a cluster that yields the ground state, but only in seeds 2 and 3 is it not explained by identity to the query (Supplementary Figs. 12 and 14).

**Supplementary Table 3:**
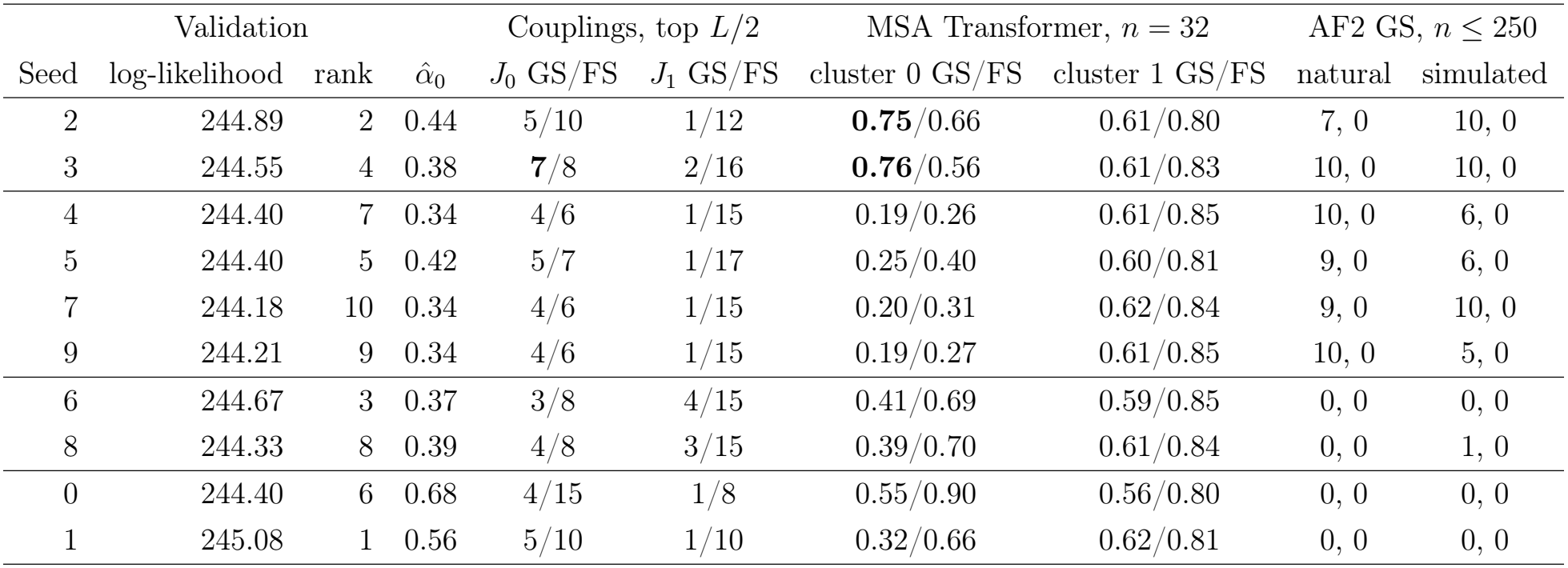
Summary of the ten Potts mixture models fitted to the KaiB MSA. Validation log-likelihood: maximum over training of the log-likelihood per sequence of the validation set, relative to its value at initialization; validation rank orders the models by it, and 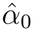 is the weight of component 0 at that step, with the components relabelled as in Supplementary Fig. 11. Couplings: number of the top *L/*2 = 54 coupling pairs of components 0 and 1 (scored as in Methods) that are contacts specific to the ground state (GS) and to the fold-switched state (FS); 2.4/2.6 are expected by chance, and the single Potts model gives 3/13. MSA Transformer: precision of the top-*L* contacts predicted from clusters 0 and 1 of size 32 against the ground state (GS) and the fold-switched state (FS); random subsets of the same size give 0.50/0.88. AF2: number of the ten cluster sizes *n* ≤ 250 at which the top-ranked prediction from clusters 0 and 1 is within 3 Å of the ground state, for the natural MSA and for the MSA simulated from the model.

|  | Validation |  |  | Couplings, top *L*/2 |  | MSA Transformer, *n* = 32 |  | AF2 GS, *n* ≤ 250 |  |
| Seed | log-likelihood | rank | α̂<sub>0</sub> | *J*<sub>0</sub> GS/FS | *J*<sub>1</sub> GS/FS | cluster 0 GS/FS | cluster 1 GS/FS | natural | simulated |
|---|---|---|---|---|---|---|---|---|---|
| 2 | 244.89 | 2 | 0.44 | 5/10 | 1/12 | **0.75**/0.66 | 0.61/0.80 | 7, 0 | 10, 0 |
| 3 | 244.55 | 4 | 0.38 | **7**/8 | 2/16 | **0.76**/0.56 | 0.61/0.83 | 10, 0 | 10, 0 |
| 4 | 244.40 | 7 | 0.34 | 4/6 | 1/15 | 0.19/0.26 | 0.61/0.85 | 10, 0 | 6, 0 |
| 5 | 244.40 | 5 | 0.42 | 5/7 | 1/17 | 0.25/0.40 | 0.60/0.81 | 9, 0 | 6, 0 |
| 7 | 244.18 | 10 | 0.34 | 4/6 | 1/15 | 0.20/0.31 | 0.62/0.84 | 9, 0 | 10, 0 |
| 9 | 244.21 | 9 | 0.34 | 4/6 | 1/15 | 0.19/0.27 | 0.61/0.85 | 10, 0 | 5, 0 |
| 6 | 244.67 | 3 | 0.37 | 3/8 | 4/15 | 0.41/0.69 | 0.59/0.85 | 0, 0 | 0, 0 |
| 8 | 244.33 | 8 | 0.39 | 4/8 | 3/15 | 0.39/0.70 | 0.61/0.84 | 0, 0 | 1, 0 |
| 0 | 244.40 | 6 | 0.68 | 4/15 | 1/8 | 0.55/0.90 | 0.56/0.80 | 0, 0 | 0, 0 |
| 1 | 245.08 | 1 | 0.56 | 5/10 | 1/10 | 0.32/0.66 | 0.62/0.81 | 0, 0 | 0, 0 |

#### Seeds 2 and 3 and seeds 4, 5, 7, and 9 differ in where they place the sequences closely related to the query

In both seeds 2 and 3 and seeds 4, 5, 7, and 9, cluster 0 leads AF2 to the ground state, but the two sets draw this cluster from different parts of the family (Supplementary Fig. 12). Because the rankings within each set are nearly identical (*ρ* ≥ 0.96; Supplementary Table 2), we compare the two sets through seeds 3 and 9 (Supplementary Fig. 13). These two fits rank the 3,509 sequences less than 70% identical to the query nearly identically (*ρ* = 0.94), but place the 156 sequences at least 70% identical to it, the query among them, on opposite sides (*ρ* = −0.73): on the fold-switched side under seed 3 and at the ground-state end under seed 9. Cluster 0 of seed 9 is therefore drawn from the clade closely related to the query (mean identity 0.78 at *n* = 32), whereas that of seed 3 is spread over the ground-state-side subfamily and is no closer to the query than the MSA as a whole (mean identity 0.40).

**Supplementary Figure 12:**
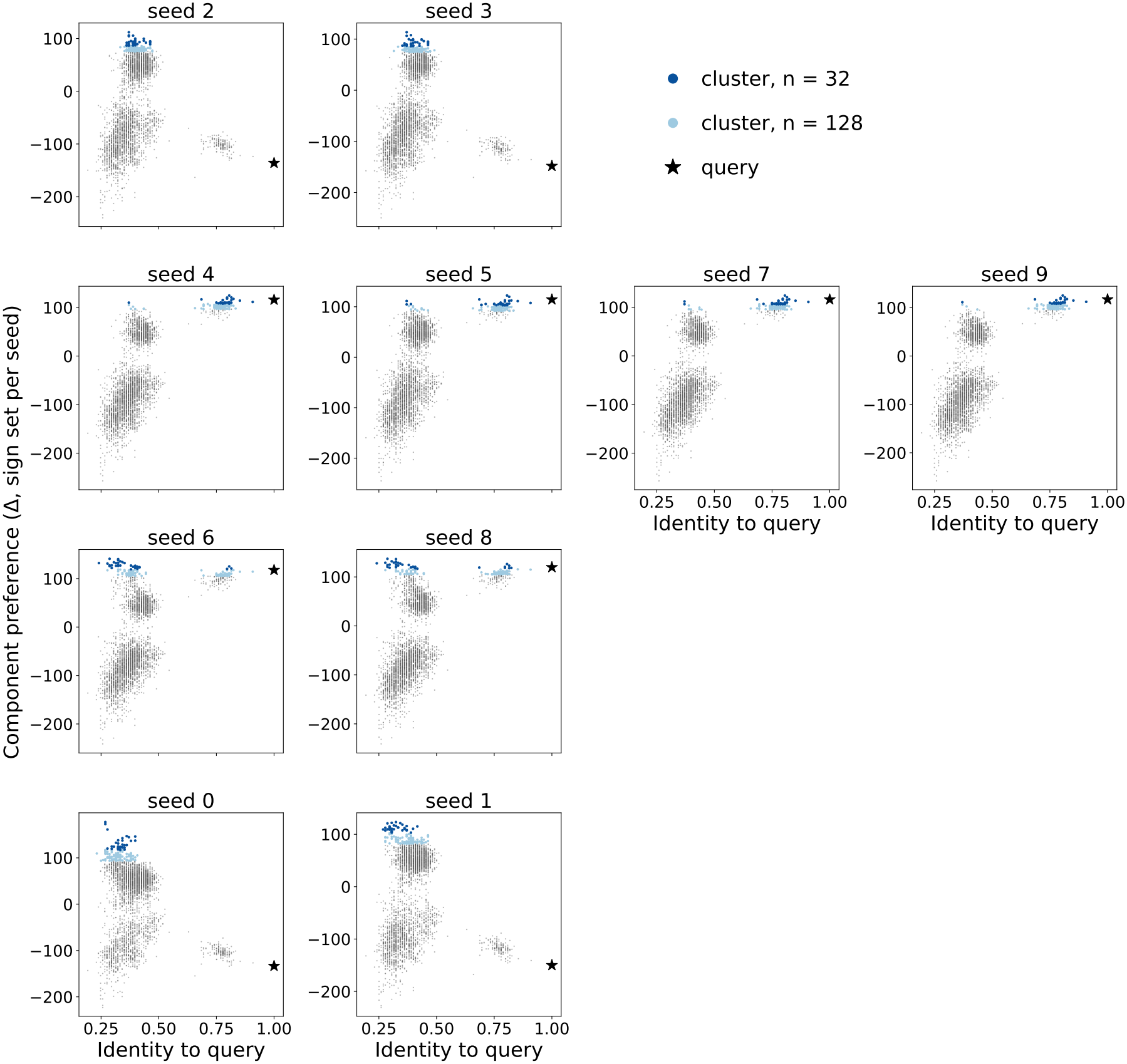
Component preference score against identity to the query for the ten Potts mixture models of KaiB. Each gray point is one sequence of the MSA, plotted at its identity to the query (the fraction of the query’s non-gap positions at which it has the same residue) and its component preference score Δ(x). With the components relabelled as in Supplementary Fig. 11, the sign of Δ(x) is set per model so that the end of cluster 0, which for seeds 2, 3, 4, 5, 7, and 9 is the end whose clusters yield the ground state, is at the top. The clusters of the 32 (dark blue) and 128 (light blue) sequences at the top are highlighted, and the query is marked by a star. Rows group the models as in Supplementary Table 3. The small group of sequences at identity ≈ 0.78 is closely related to the query: seeds 4, 5, 7, and 9 place it at the top, whereas seeds 2 and 3 draw their ground-state clusters from sequences at identity ≈ 0.4 and place the near-query group and the query on the fold-switched side.

**Supplementary Figure 13:**
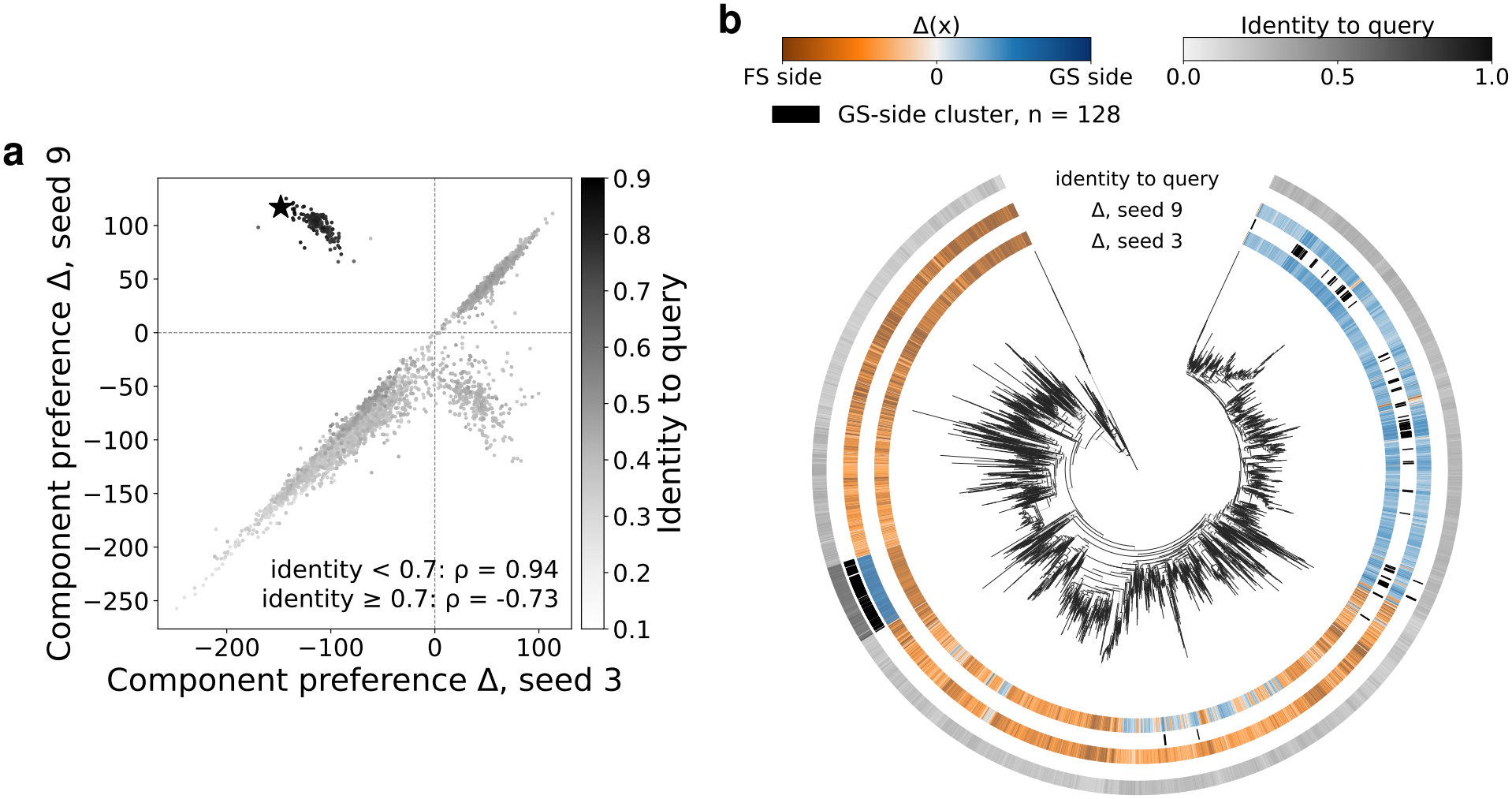
Component preference under Potts mixture seeds 3 and 9 for the KaiB MSA. Each Δ(x) is oriented so that positive values are on the ground-state side, with the components relabelled as in Supplementary Table 3. (a) Δ(x) under seed 9 against that under seed 3, colored by identity to the query; the star marks the query. The two models rank the 3,509 sequences less than 70% identical to the query nearly identically (Spearman *ρ* = 0.94), but place the 156 sequences at least 70% identical to it on opposite sides (*ρ* = −0.73). (b) Maximum-likelihood tree of the MSA (IQ-TREE 2^8^, midpoint-rooted) with rings showing, from the inside, Δ(x) under seeds 3 and 9 (blue, ground-state side; orange, fold-switched side), each followed by that model’s ground-state-side cluster of size 128 (thin ring), and identity to the query. The ground-state-side cluster of seed 9 comes from the clade closely related to the query, whereas that of seed 3 is spread over the ground-state-side subfamily.

#### The ground-state AF2 predictions of seed 9 likely reflect identity to the query

Clusters 0 of seeds 9 and 3 both lead AF2 to the ground state, but the MSA Transformer predicts from them very different contacts. For seed 3, the MSA Transformer predicts contacts more precise against the ground state than against the fold-switched state, and more precise than those predicted from random subsets of the same size, whereas for seed 9 its predictions are less precise against both states than those from random subsets (Supplementary Fig. 10). Therefore, the ground-state AF2 predictions of seed 9 are not explained by evolutionary couplings in the cluster.

Given that cluster 0 of seed 9 is drawn from the clade closely related to the query, we hypothesized that its ground-state AF2 predictions are due to identity to the query and memorization by AF2. To test it, we compared it with identity-matched sets, that is, sets of the same size drawn from outside the cluster with the same distribution of identity to the query (Methods). For seed 9, these sets reproduce the predictions of the cluster: they lead AF2 to the ground state in 6 and 8 of ten draws at *n* = 50 and 100 (Supplementary Fig. 14a). For seed 3, none of the 120 identity-matched sets, 30 at each of *n* = 50, 100, 250, and 500, leads AF2 to the ground state (Fig. 4a). In terms of the MSA Transformer predictions, cluster 0 of seed 9 predicts fewer contacts of either state than from its identity-matched sets or from random sets at *n* = 32–128 (Supplementary Fig. 14b), whereas from cluster 0 of seed 3, it predicts contacts more precise against the ground state than from its identity-matched sets (0.76 against 0.51–0.55 at *n* = 32; Fig. 4b). The ground-state AF2 predictions of seed 9 thus reflect identity to the query.

**Supplementary Figure 14:**
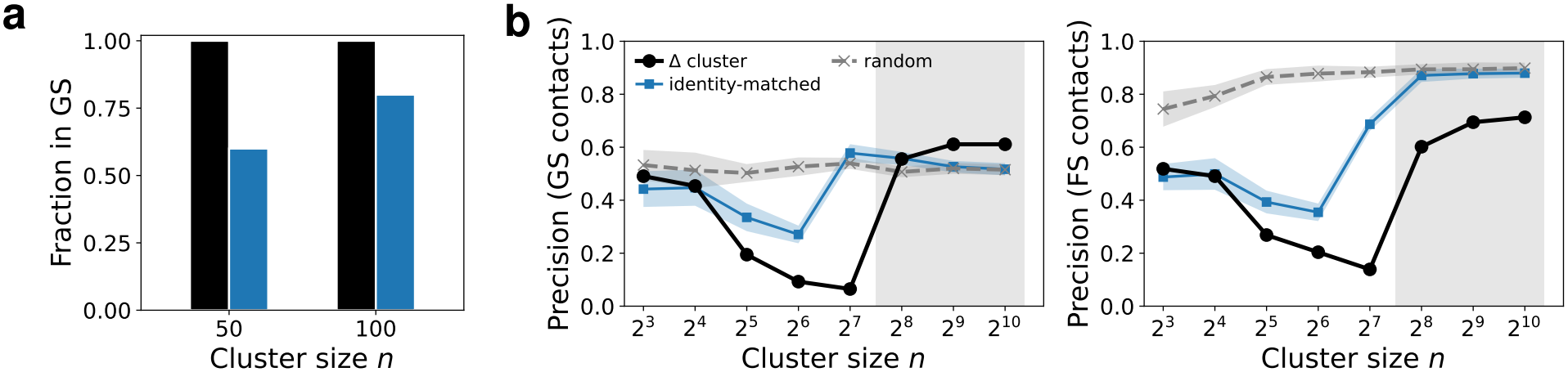
Controls for the ground-state-side cluster of Potts mixture seed 9, which consists of sequences closely related to the query (Supplementary Fig. 13). Identity-matched sets are drawn from outside the cluster with the same distribution of identity to the query, and random sets from the whole MSA; each has the size of the cluster. (a) Fraction of AF2 predictions in the ground state (within 3 Å of it) from the Δ cluster (black; one prediction per size) and from ten identity-matched sets (blue), at the sizes at which identity matching is possible. Unlike those of seed 3, which give no ground-state prediction (Fig. 4a), the identity-matched sets of seed 9 lead AF2 to the ground state in 6 and 8 of 10 draws: identity to the query alone accounts for the ground-state predictions of this cluster. (b) Precision of the top-*L* contacts predicted by the MSA Transformer against all the contacts of the ground state (left) and of the fold-switched state (right) as a function of *n*; bands show ±1 standard deviation over 30 draws. The gray region marks the sizes at which the cluster can no longer be identity-matched. At *n* = 32–128 the Δ cluster predicts fewer contacts of either state than its identity-matched sets or random sets.

### Application to RfaH

**Supplementary Figure 15:**
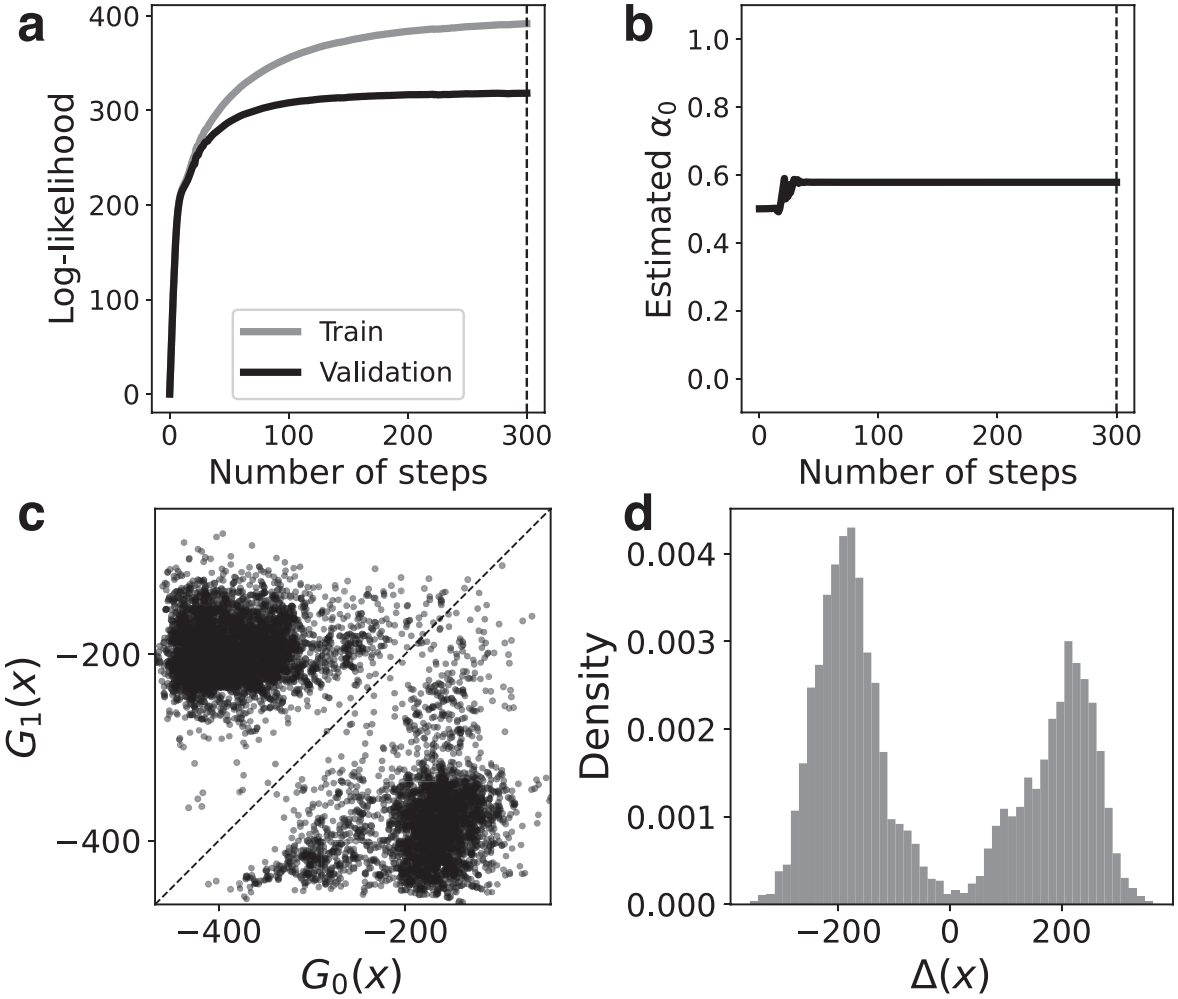
Potts mixture model fitted to the RfaH MSA. (a) Log-likelihood on the training (gray) and validation (black) sets as a function of training step, relative to its value at initialization. The dashed vertical line, also shown in (b), marks the step of maximum validation log-likelihood, at which the model is selected for panels (c) and (d). (b) Estimated mixture weight 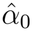 as a function of training step. (c) Effective energies *G*_0_(x) and *G*_1_(x) assigned by the two learned components to each sequence of the MSA. The dashed line marks the decision boundary *G*_0_(x) = *G*_1_(x), at which the posterior probabilities of the two components are equal. (d) Histogram of the component preference score Δ(x) over all sequences of the MSA. The sequences fall into two groups on opposite sides of the decision boundary (c), which appear as the two modes of Δ(x) (d).

**Supplementary Table 4:** Spearman correlation of the component preference Δ(**x**) between the ten Potts mixture models fitted to the RfaH MSA, over all 6,426 sequences other than the query. Because the labels of the two components are arbitrary, the components of every model are labelled so that cluster 0 is the NusG-rich end of the first model of each group and of every model in no group, and the other models of a group are labelled so that their rankings correlate positively with that of its first model. The fits are grouped by average-linkage clustering of the absolute correlations with a cutoff of 0.8 into seeds 9 and 1 and seeds 6, 0, 5, and 7, whereas seeds 8, 2, 3, and 4 belong to their own groups. Lines separate the groups, and the correlations within each group are shaded; each of seeds 8, 2, 3, and 4 forms a block of its own. The models of the first two groups rank the sequences in opposite directions, although cluster 0 of seed 9 and of every model of the second group is the NusG-rich end.

| Seed | 9 | 1 | 6 | 0 | 5 | 7 | 8 | 2 | 3 | 4 |
|---|---|---|---|---|---|---|---|---|---|---|
| 9 | 1 |  |  |  |  |  |  |  |  |  |
| 1 | 0.81 | 1 |  |  |  |  |  |  |  |  |
| 6 | −0.40 | −0.57 | 1 |  |  |  |  |  |  |  |
| 0 | −0.47 | −0.63 | 0.88 | 1 |  |  |  |  |  |  |
| 5 | −0.56 | −0.69 | 0.84 | 0.92 | 1 |  |  |  |  |  |
| 7 | −0.55 | −0.71 | 0.85 | 0.88 | 0.94 | 1 |  |  |  |  |
| 8 | 0.65 | 0.69 | −0.49 | −0.52 | −0.59 | −0.51 | 1 |  |  |  |
| 2 | 0.52 | 0.56 | −0.49 | −0.43 | −0.46 | −0.43 | 0.47 | 1 |  |  |
| 3 | 0.22 | 0.27 | −0.23 | −0.12 | −0.09 | −0.05 | 0.36 | 0.38 | 1 |  |
| 4 | 0.03 | 0.05 | 0.02 | 0.15 | 0.14 | 0.11 | 0.26 | 0.11 | 0.37 | 1 |

**Supplementary Table 5:**
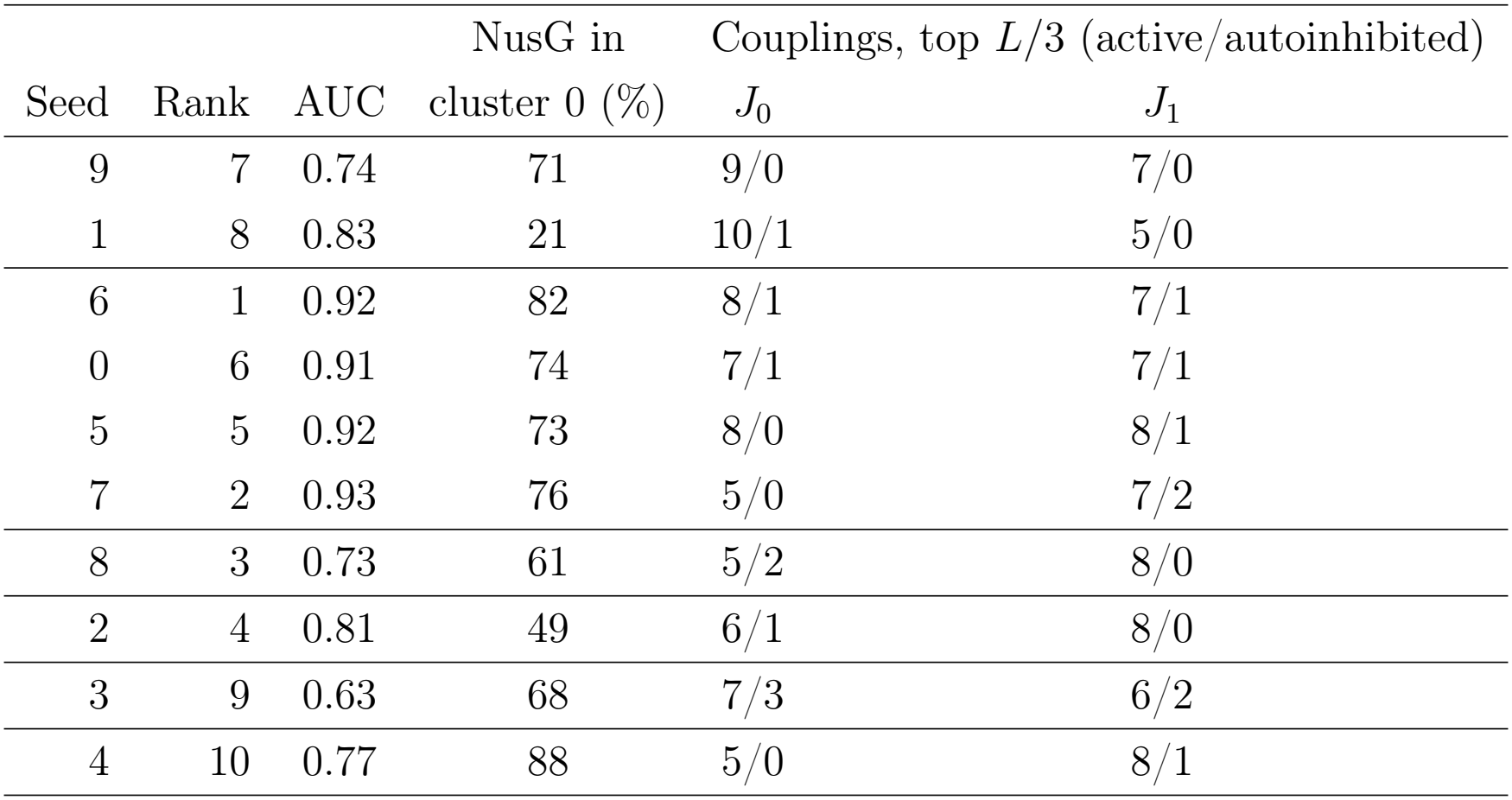
Summary of the ten Potts mixture models fitted to the RfaH MSA. Rows are grouped, and components labelled, as in Supplementary Table 4; cluster 0 is the NusG-rich end of every model except seed 1, whose cluster 0 holds mostly RfaH sequences. Rank: order of the maximum validation log-likelihood. AUC: area under the ROC curve of Δ(**x**) for separating the 191 NusG from the 543 RfaH sequences annotated in UniProt^9^ (Methods). NusG in cluster 0: percentage of NusG sequences among the first 100 sequences of cluster 0 (32% of the whole MSA). Couplings: number of the top *L/*3 = 54 coupling pairs of components 0 and 1 that are contacts specific to the active and to the autoinhibited state (active/autoinhibited); 0.8/0.8 are expected by chance, and the single Potts model gives 8/2.

|  |  |  | NusG in | Couplings, top *L*/3 (active/autoinhibited) |  |
| Seed | Rank | AUC | cluster 0 (%) | *J*<sub>0</sub> | *J*<sub>1</sub> |
|---|---|---|---|---|---|
| 9 | 7 | 0.74 | 71 | 9/0 | 7/0 |
| 1 | 8 | 0.83 | 21 | 10/1 | 5/0 |
| 6 | 1 | 0.92 | 82 | 8/1 | 7/1 |
| 0 | 6 | 0.91 | 74 | 7/1 | 7/1 |
| 5 | 5 | 0.92 | 73 | 8/0 | 8/1 |
| 7 | 2 | 0.93 | 76 | 5/0 | 7/2 |
| 8 | 3 | 0.73 | 61 | 5/2 | 8/0 |
| 2 | 4 | 0.81 | 49 | 6/1 | 8/0 |
| 3 | 9 | 0.63 | 68 | 7/3 | 6/2 |
| 4 | 10 | 0.77 | 88 | 5/0 | 8/1 |

**Supplementary Figure 16:**
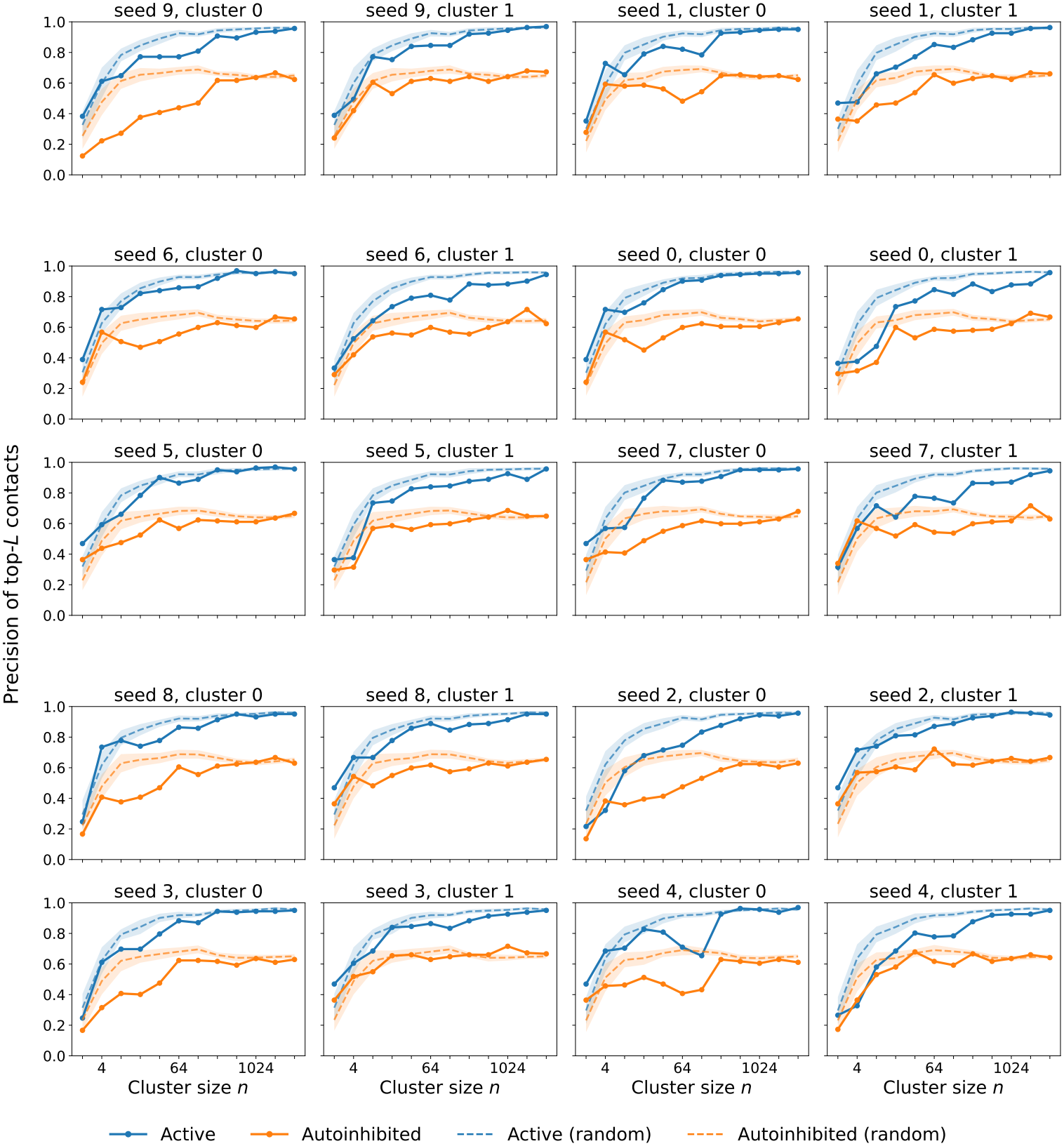
MSA Transformer contact predictions from the clusters of all ten Potts mixture models fitted to the RfaH MSA. For each model, clusters of size *n*, from 2 to 4,096 in powers of two, were taken from either end of the Δ(x) ranking, each consisting of the query sequence and the *n* − 1 sequences at that end, and reduced to 128 sequences by greedy diversity selection when larger (Methods); components are labelled and rows group the models as in Supplementary Table 5. Each panel shows the precision of the top-*L* predicted contacts against all the contacts of the active (blue) and the autoinhibited state (orange) for one cluster of one model (solid), and the mean (dashed) and standard deviation (shaded) over 30 random subsets of the MSA of the same size. No cluster gives contacts more precise than random subsets against either state, except at the smallest sizes.

**Supplementary Figure 17:**
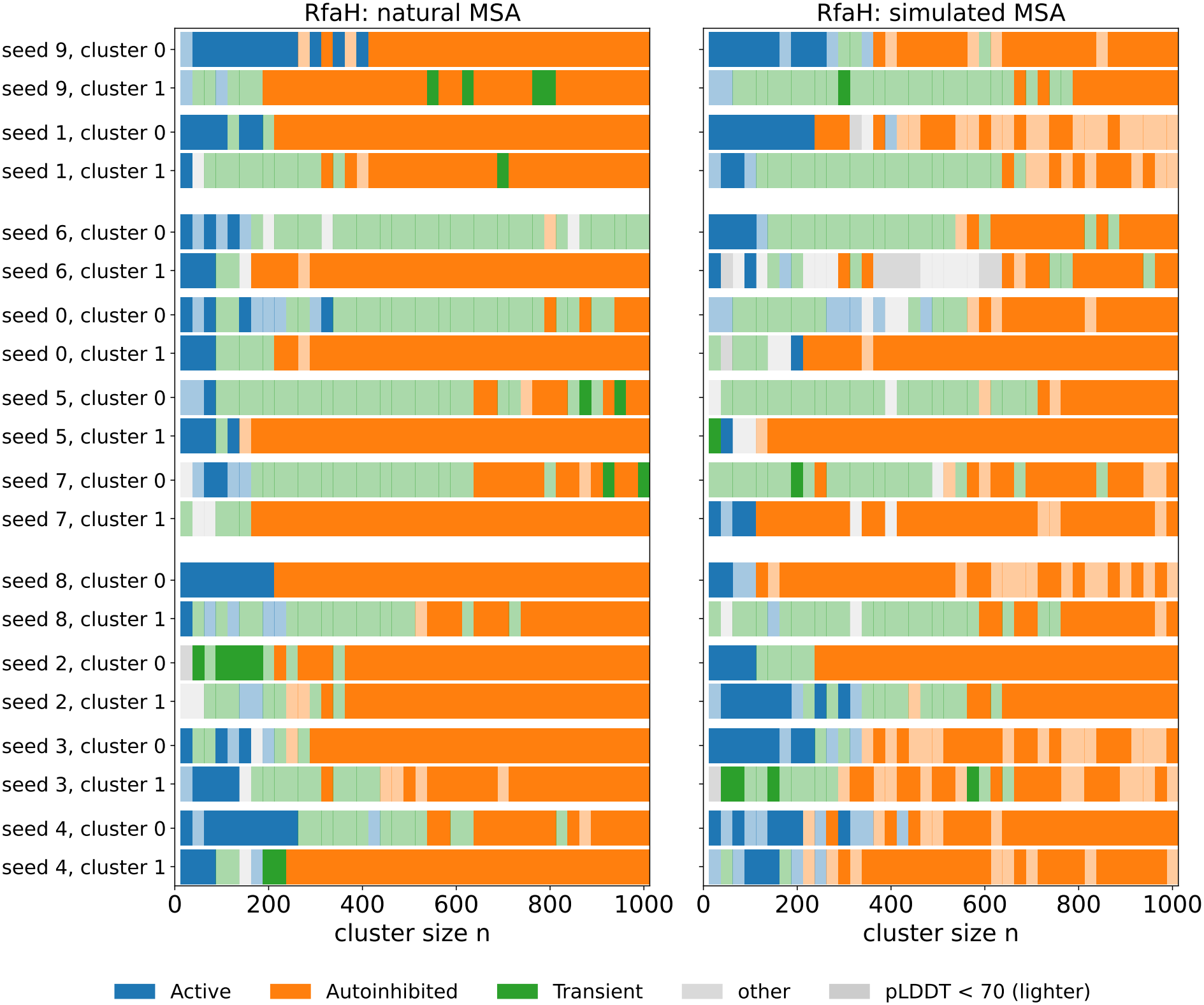
AF2 predictions from the clusters of all ten Potts mixture models fitted to the RfaH MSA (seeds 0–9). For each model, clusters of size *n*, from 25 to 1,000 in increments of 25, were taken from either end of the Δ(x) ranking, with the query sequence prepended; the components of each model are labelled as in Supplementary Table 5, so that cluster 0 of seed 9 is the cluster of Fig. 5c. Left: clusters of the natural MSA. Right: clusters of an MSA simulated by sampling 500 sequences from each component of the model. Each row is one cluster of one model, and each cell is the top-ranked AF2 prediction at that cluster size, colored by the reference to which its *C*_*α*_ RMSD over the CTD is below 3 Å (blue, active; orange, autoinhibited; green, transient) or gray if none; cells are lighter when the mean pLDDT of the prediction is below 70. Rows group the models as in Supplementary Table 5. In seeds 9, 8, 1, and 4, cluster 0 of the natural MSA leads AF2 confidently to the active state up to *n* ≈ 175–400; in seeds 6, 0, and 5, cluster 1, which holds at most 4% NusG sequences, does so up to *n* = 75–125.

**Supplementary Figure 18:**
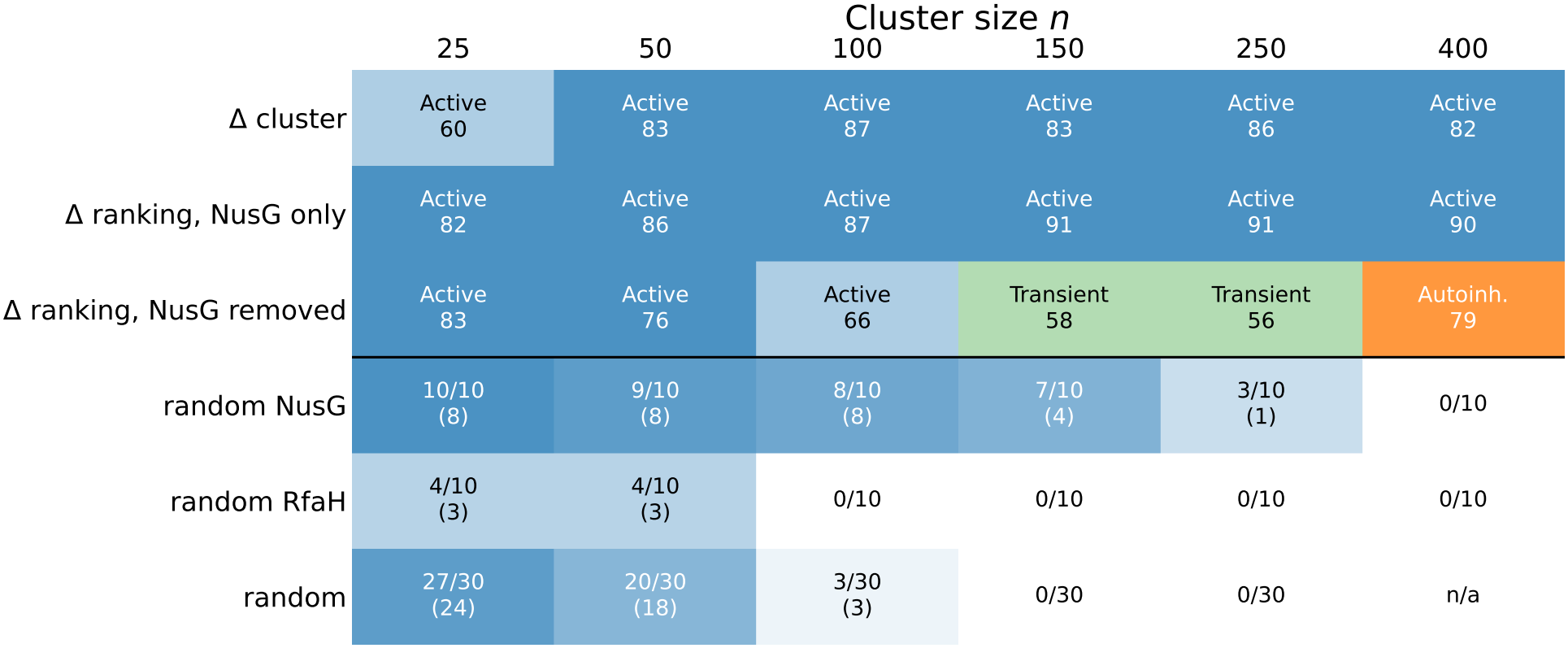
Sub-family controls for cluster 0 of RfaH seed 9, the cluster of Fig. 5c, which consists mostly of NusG sequences (23 of 25 sequences at *n* = 25, 71 of 100 at *n* = 100, and 225 of 400 at *n* = 400, compared with 32% of the MSA). Ranked sets take the first *n* sequences of the Δ(x) ranking: all of them (Δ cluster), only the NusG sequences (NusG only), or only those that are not NusG (NusG removed). Random sets are drawn at random from the NusG sequences or the RfaH sequences only, or from the whole MSA (random). Each cell summarizes AF2 predictions: for the ranked sets, the state of the top-ranked prediction (within 3 Å of a reference) and its mean pLDDT; cells are lighter when the pLDDT is below 70. For the random sets, the number of draws whose top-ranked prediction is in the active state, with the number of those with mean pLDDT ≥ 70 in parentheses.

**Supplementary Figure 19:**
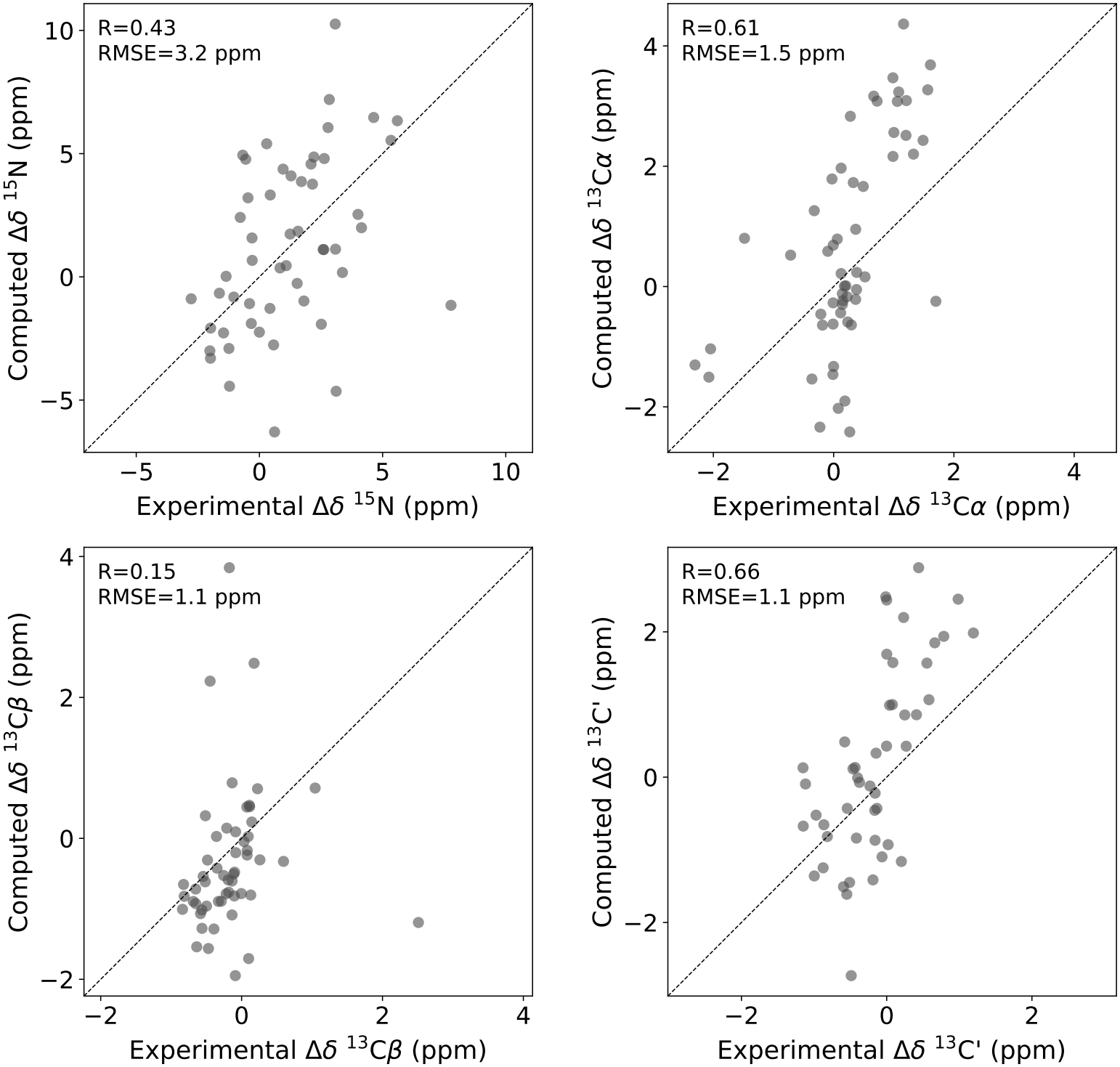
Chemical shifts of the transient-state fold predicted by AF2 for RfaH. Secondary chemical shifts of ^15^N (top left), ^13^C*α* (top right), ^13^C*β* (bottom left), and ^13^C^*′*^ (bottom right) computed with SPARTA+^10^ from the top-ranked AF2 prediction from cluster 1 of the simulated MSA at *n* = 475 (Fig. 5e), plotted against those measured for the transient state B of the isolated CTD (BMRB 52719)^11^. The dashed line is *y* = *x*, and the Pearson correlation coefficient and root-mean-square error are given in each panel.

**Supplementary Table 6:** Agreement between secondary chemical shifts computed from AF2 predictions of RfaH and those measured for the isolated CTD. Each prediction is identified by the fold it adopts, the MSA it was predicted from (natural, or simulated from the fitted Potts mixture model), its cluster, the cluster size *n*, and its AF2 rank. Each prediction was cut to RfaH residues 101–162, the construct whose shifts were measured, and its backbone shifts were computed with SPARTA+ (Methods). Each entry gives the Pearson correlation coefficient between the computed and measured secondary shifts Δ*δ* = *δ* − *δ*_rc_ (random-coil shifts^12^), with the root-mean-square error (ppm) in parentheses. For each state and nucleus, the entry with the lowest root-mean-square error is in bold. The predictions are compared with the minor transient state B (top; BMRB 52719) and the major, all-*β* active state A (bottom; BMRB 52718)^11^. The two predictions from the simulated MSA, the top two ranks of the same cluster, pack their CTD differently. The top-ranked one is the prediction of Fig. 5e, one of the two transient-state references; over all 107 predictions of the transient-state fold (Methods), *r* against state B ranges from 0.42 to 0.71 (median 0.56) for ^13^C^*′*^ and from 0.35 to 0.62 (median 0.45) for ^13^C*α*.

| Fold | MSA | Cluster | *n* | Rank | <sup>13</sup>C*α* | <sup>13</sup>C′ | <sup>13</sup>C*β* | <sup>15</sup>N |
|---|---|---|---|---|---|---|---|---|
| *State B (BMRB 52719)* |  |  |  |  |  |  |  |  |
| Transient | simulated | 1 | 475 | 1 | **0.61 (1.47)** | **0.66 (1.09)** | 0.15 (1.07) | 0.43 (3.23) |
| Transient | simulated | 1 | 475 | 2 | 0.57 (1.68) | 0.62 (1.23) | **0.16 (1.03)** | 0.45 (3.08) |
| Transient | natural | 1 | 175 | 1 | 0.42 (1.90) | 0.56 (1.31) | 0.14 (1.16) | 0.43 (3.11) |
| Active | natural | 0 | 50 | 1 | 0.22 (1.59) | −0.07 (1.41) | −0.30 (2.06) | 0.18 (4.17) |
| Autoinhibited | natural | 1 | 1,000 | 1 | 0.57 (2.09) | 0.45 (1.55) | **0.21 (1.03)** | **0.56 (2.96)** |
| *State A (BMRB 52718)* |  |  |  |  |  |  |  |  |
| Transient | simulated | 1 | 475 | 1 | 0.36 (1.99) | 0.08 (2.12) | 0.52 (2.02) | 0.43 (4.19) |
| Transient | simulated | 1 | 475 | 2 | 0.32 (2.22) | 0.11 (2.24) | 0.46 (2.10) | 0.37 (4.32) |
| Transient | natural | 1 | 175 | 1 | 0.24 (2.43) | 0.10 (2.29) | 0.49 (2.08) | 0.19 (4.90) |
| Active | natural | 0 | 50 | 1 | **0.85 (0.83)** | **0.79 (0.86)** | **0.79 (1.26)** | **0.81 (2.79)** |
| Autoinhibited | natural | 1 | 1,000 | 1 | 0.24 (2.75) | 0.07 (2.56) | 0.08 (2.54) | 0.16 (5.06) |

**Supplementary Figure 20:**
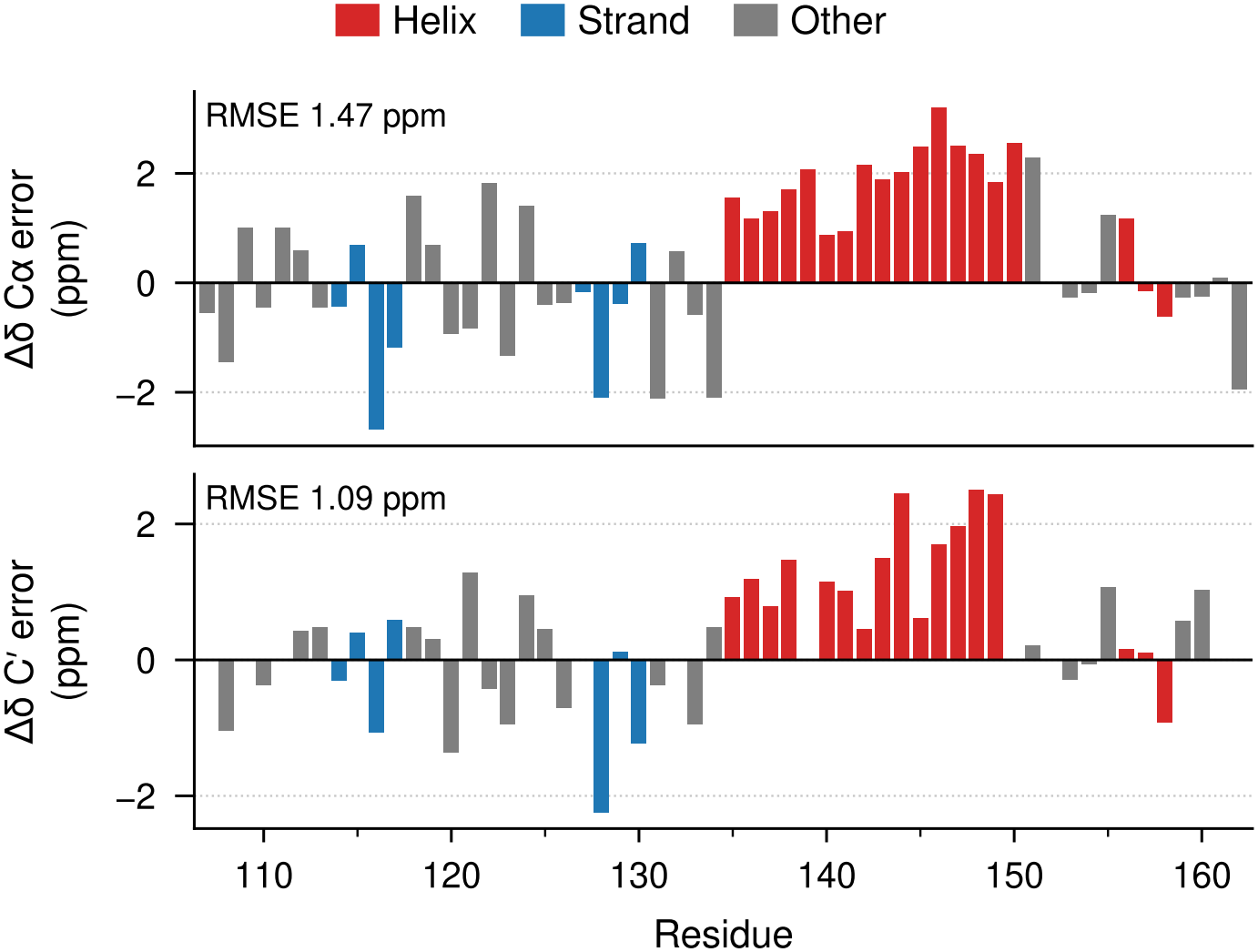
Residue-by-residue errors of the secondary chemical shifts of the transient-state fold predicted by AF2 for RfaH. For the prediction of Supplementary Fig. 19 (Fig. 5e), the error Δ*δ*_pred_ − Δ*δ*_exp_ of each residue’s secondary ^13^C*α* (top) and ^13^C^*′*^ (bottom) shift against state B of the isolated CTD (BMRB 52719), along the CTD construct. Bars are colored by the secondary structure of the residue in the prediction, assigned by DSSP^13^ (red, helix; blue, strand; gray, other); residues without a measured shift have no bar, and the root-mean-square error is given in each panel. Over the predicted helix (residues 135– 150, 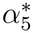, the errors of both nuclei are consistently positive. The prediction places the helix where state B has helical shifts but overestimates them, as expected for a helix that is only transiently formed in state B.

## References

1. Morcos, F. et al. Direct-Coupling Analysis of Residue Coevolution Captures Native Contacts across Many Protein Families. Proc. Natl Acad. Sci. USA 108, E1293–E1301 (2011).

2. Marks, D. S. et al. Protein 3D Structure Computed from Evolutionary Sequence Variation. PLoS ONE 6, e28766 (2011).

3. Cocco, S., Monasson, R. & Weigt, M. From Principal Component to Direct Coupling Analysis of Coevolution in Proteins: Low-Eigenvalue Modes Are Needed for Structure Prediction. PLoS Comput. Biol. 9, e1003176 (2013).

4. Hopf, T. A. et al. The EVcouplings Python Framework for Coevolutionary Sequence Analysis. Bioinformatics 35, 1582–1584 (2019).

5. Ekeberg, M., Hartonen, T. & Aurell, E. Fast Pseudolikelihood Maximization for Direct-Coupling Analysis of Protein Structure from Many Homologous Amino-Acid Sequences. J. Comput. Phys. 276, 341–356 (2014).

6. Seemayer, S., Gruber, M. & Söding, J. CCMpred—Fast and Precise Prediction of Protein Residue–Residue Contacts from Correlated Mutations. Bioinformatics 30, 3128–3130 (2014).

7. Jones, D. T., Buchan, D. W. A., Cozzetto, D. & Pontil, M. PSICOV: Precise Structural Contact Prediction Using Sparse Inverse Covariance Estimation on Large Multiple Sequence Alignments. Bioinformatics 28, 184–190 (2012).

8. Kamisetty, H., Ovchinnikov, S. & Baker, D. Assessing the Utility of Coevolution-Based Residue–Residue Contact Predictions in a Sequence- and Structure-Rich Era. Proc. Natl Acad. Sci. USA 110, 15674–15679 (2013).

9. Murzin, A. G. Metamorphic Proteins. Science 320, 1725–1726 (2008).

10. Luo, X. et al. The Mad2 Spindle Checkpoint Protein Has Two Distinct Natively Folded States. Nat. Struct. Mol. Biol. 11, 338–345 (2004).

11. Tuinstra, R. L. et al. Interconversion between Two Unrelated Protein Folds in the Lymphotactin Native State. Proc. Natl Acad. Sci. USA 105, 5057–5062 (2008).

12. Porter, L. L. & Looger, L. L. Extant Fold-Switching Proteins Are Widespread. Proc. Natl Acad. Sci. USA 115, 5968–5973 (2018).

13. Kim, A. K. & Porter, L. L. Functional and Regulatory Roles of Fold-Switching Proteins. Structure 29, 6–14 (2021).

14. Dishman, A. F. & Volkman, B. F. Metamorphic Protein Folding as Evolutionary Adaptation. Trends Biochem. Sci. 48, 665–672 (2023).

15. Chakravarty, D. & Porter, L. L. Fold-Switching Proteins. Annu. Rev. Biophys. 55, 17–37 (2026).

16. Porter, L. L. et al. Many Dissimilar NusG Protein Domains Switch between α-Helix and β-Sheet Folds. Nat. Commun. 13, 3802 (2022).

17. Morcos, F., Jana, B., Hwa, T. & Onuchic, J. N. Coevolutionary Signals across Protein Lineages Help Capture Multiple Protein Conformations. Proc. Natl Acad. Sci. USA 110, 20533–20538 (2013).

18. Sfriso, P. et al. Residues Coevolution Guides the Systematic Identification of Alternative Functional Conformations in Proteins. Structure 24, 116–126 (2016).

19. Malinverni, D., Marsili, S., Barducci, A. & De Los Rios, P. Large-Scale Conformational Transitions and Dimerization Are Encoded in the Amino-Acid Sequences of Hsp70 Chaperones. PLoS Comput. Biol. 11, e1004262 (2015).

20. Anishchenko, I., Ovchinnikov, S., Kamisetty, H. & Baker, D. Origins of Coevolution between Residues Distant in Protein 3D Structures. Proc. Natl Acad. Sci. USA 114, 9122–9127 (2017).

21. Toth-Petroczy, A. et al. Structured States of Disordered Proteins from Genomic Sequences. Cell 167, 158–170.e12 (2016).

22. Schafer, J. W. & Porter, L. L. Evolutionary Selection of Proteins with Two Folds. Nat. Commun. 14, 5478 (2023).

23. Galaz-Davison, P., Ferreiro, D. U. & Ramírez-Sarmiento, C. A. Coevolution-Derived Native and Non-Native Contacts Determine the Emergence of a Novel Fold in a Universally Conserved Family of Transcription Factors. Protein Sci. 31, e4337 (2022).

24. Jumper, J. et al. Highly Accurate Protein Structure Prediction with AlphaFold. Nature 596, 583–589 (2021).

25. Chakravarty, D. & Porter, L. L. AlphaFold2 Fails to Predict Protein Fold Switching. Protein Sci. 31, e4353 (2022).

26. del Alamo, D., Sala, D., Mchaourab, H. S. & Meiler, J. Sampling Alternative Conformational States of Transporters and Receptors with AlphaFold2. eLife 11, e75751 (2022).

27. Stein, R. A. & Mchaourab, H. S. SPEACH_AF: Sampling Protein Ensembles and Conformational Heterogeneity with Alphafold2. PLoS Comput. Biol. 18, e1010483 (2022).

28. Monteiro da Silva, G., Cui, J. Y., Dalgarno, D. C., Lisi, G. P. & Rubenstein, B. M. High-Throughput Prediction of Protein Conformational Distributions with Subsampled AlphaFold2. Nat. Commun. 15, 2464 (2024).

29. Wayment-Steele, H. K. et al. Predicting Multiple Conformations via Sequence Clustering and AlphaFold2. Nature 625, 832–839 (2024).

30. Schafer, J. W. et al. Sequence Clustering Confounds AlphaFold2. Nature 638, E8–E12 (2025).

31. Wayment-Steele, H. K., Ovchinnikov, S., Colwell, L. & Kern, D. Does Sequence Clustering Confound AlphaFold2? J. Mol. Biol. 437, 169376 (2025).

32. Figliuzzi, M., Barrat-Charlaix, P. & Weigt, M. How Pairwise Coevolutionary Models Capture the Collective Residue Variability in Proteins? Mol. Biol. Evol. 35, 1018–1027 (2018).

33. Russ, W. P. et al. An Evolution-Based Model for Designing Chorismate Mutase Enzymes. Science 369, 440–445 (2020).

34. Alexander, P. A., He, Y., Chen, Y., Orban, J. & Bryan, P. N. A Minimal Sequence Code for Switching Protein Structure and Function. Proc. Natl Acad. Sci. USA 106, 21149–21154 (2009).

35. Tian, P. & Best, R. B. Exploring the Sequence Fitness Landscape of a Bridge between Protein Folds. PLoS Comput. Biol. 16, e1008285 (2020).

36. Rao, R. M. et al. MSA Transformer in Proc. 38th Int. Conf. Mach. Learn. 139 (PMLR, 2021), 8844–8856.

37. Potts, R. B. Some Generalized Order-Disorder Transformations. Math. Proc. Camb. Philos. Soc. 48, 106–109 (1952).

38. Wu, F. Y. The Potts Model. Rev. Mod. Phys. 54, 235–268 (1982).

39. Dempster, A. P., Laird, N. M. & Rubin, D. B. Maximum Likelihood from Incomplete Data via the EM Algorithm. J. R. Stat. Soc. B 39, 1–22 (1977).

40. Lange, K. A Gradient Algorithm Locally Equivalent to the EM Algorithm. J. R. Stat. Soc. B 57, 425–437 (1995).

41. Hopf, T. A. et al. Mutation Effects Predicted from Sequence Co-Variation. Nat. Biotechnol. 35, 128–135 (2017).

42. Chang, Y.-G. et al. A Protein Fold Switch Joins the Circadian Oscillator to Clock Output in Cyanobacteria. Science 349, 324–328 (2015).

43. Tseng, R. et al. Structural Basis of the Day-Night Transition in a Bacterial Circadian Clock. Science 355, 1174–1180 (2017).

44. Chakravarty, D. et al. AlphaFold Predictions of Fold-Switched Conformations Are Driven by Structure Memorization. Nat. Commun. 15, 7296 (2024).

45. Belogurov, G. A. et al. Structural Basis for Converting a General Transcription Factor into an Operon-Specific Virulence Regulator. Mol. Cell 26, 117–129 (2007).

46. Burmann, B. M. et al. An α Helix to β Barrel Domain Switch Transforms the Transcription Factor RfaH into a Translation Factor. Cell 150, 291–303 (2012).

47. Zuber, P. K., Schweimer, K., Rösch, P., Artsimovitch, I. & Knauer, S. H. Reversible Fold-Switching Controls the Functional Cycle of the Antitermination Factor RfaH. Nat. Commun. 10, 702 (2019).

48. Ramírez-Sarmiento, C. A., Noel, J. K., Valenzuela, S. L. & Artsimovitch, I. Interdomain Contacts Control Native State Switching of RfaH on a Dual-Funneled Landscape. PLoS Comput. Biol. 11, e1004379 (2015).

49. Galaz-Davison, P. et al. Differential Local Stability Governs the Metamorphic Fold Switch of Bacterial Virulence Factor RfaH. Biophys. J. 118, 96–104 (2020).

50. Cai, M., Ying, J., Lopez, J. M., Huang, Y. & Clore, G. M. Unraveling Structural Transitions and Kinetics along the Fold-Switching Pathway of the RfaH C-Terminal Domain Using Exchange-Based NMR. Proc. Natl Acad. Sci. USA 122, e2506441122 (2025).

51. Shen, Y. & Bax, A. SPARTA+: A Modest Improvement in Empirical NMR Chemical Shift Prediction by Means of an Artificial Neural Network. J. Biomol. NMR 48, 13–22 (2010).

52. Shirts, M. R. & Chodera, J. D. Statistically Optimal Analysis of Samples from Multiple Equilibrium States. J. Chem. Phys. 129, 124105 (2008).

53. Ding, X. Bayesian Multistate Bennett Acceptance Ratio Methods. J. Chem. Theory Comput. 20, 1878–1888 (2024).

54. Haldane, A. & Levy, R. M. Mi3-GPU: MCMC-Based Inverse Ising Inference on GPUs for Protein Covariation Analysis. Comput. Phys. Commun. 260, 107312 (2021).

55. Muntoni, A. P., Pagnani, A., Weigt, M. & Zamponi, F. adabmDCA: Adaptive Boltzmann Machine Learning for Biological Sequences. BMC Bioinformatics 22, 528 (2021).

56. Kingma, D. & Ba, J. Adam: A Method for Stochastic Optimization in Proc. 3rd Int. Conf. Learn. Represent. (ICLR) (2015).

57. Varadi, M. et al. AlphaFold Protein Structure Database: Massively Expanding the Structural Coverage of Protein-Sequence Space with High-Accuracy Models. Nucleic Acids Res. 50, D439–D444 (2022).

58. Dunn, S., Wahl, L. & Gloor, G. Mutual Information without the Influence of Phylogeny or Entropy Dramatically Improves Residue Contact Prediction. Bioinformatics 24, 333–340 (2008).

59. Mirdita, M. et al. ColabFold: Making Protein Folding Accessible to All. Nat. Methods 19, 679–682 (2022).

60. Henikoff, S. & Henikoff, J. G. Amino Acid Substitution Matrices from Protein Blocks. Proc. Natl Acad. Sci. USA 89, 10915–10919 (1992).

61. Suzek, B. E., Huang, H., McGarvey, P., Mazumder, R. & Wu, C. H. UniRef: Comprehensive and Non-Redundant UniProt Reference Clusters. Bioinformatics 23, 1282–1288 (2007).

62. Minh, B. Q. et al. IQ-TREE 2: New Models and Efficient Methods for Phylogenetic Inference in the Genomic Era. Mol. Biol. Evol. 37, 1530–1534 (2020).

63. Minh, B. Q., Dang, C. C., Vinh, L. S. & Lanfear, R. QMaker: Fast and Accurate Method to Estimate Empirical Models of Protein Evolution. Syst. Biol. 70, 1046–1060 (2021).

64. Kalyaanamoorthy, S., Minh, B. Q., Wong, T. K. F., von Haeseler, A. & Jermiin, L. S. ModelFinder: Fast Model Selection for Accurate Phylogenetic Estimates. Nat. Methods 14, 587–589 (2017).

65. Word, J., Lovell, S. C., Richardson, J. S. & Richardson, D. C. Asparagine and Glutamine: Using Hydrogen Atom Contacts in the Choice of Side-Chain Amide Orientation. J. Mol. Biol. 285, 1735–1747 (1999).

66. Wishart, D. S., Bigam, C. G., Holm, A., Hodges, R. S. & Sykes, B. D. 1H, 13C and 15N Random Coil NMR Chemical Shifts of the Common Amino Acids. I. Investigations of Nearest-Neighbor Effects. J. Biomol. NMR 5, 67–81 (1995).

67. Kabsch, W. & Sander, C. Dictionary of Protein Secondary Structure: Pattern Recognition of Hydrogen-Bonded and Geometrical Features. Biopolymers 22, 2577–2637 (1983).

68. The UniProt Consortium. UniProt: The Universal Protein Knowledgebase in 2025. Nucleic Acids Res. 53, D609–D617 (2025).

## References

1. Schneider, T. D. & Stephens, R. Sequence Logos: A New Way to Display Consensus Sequences. Nucleic Acids Res. 18, 6097–6100 (1990).

2. Tareen, A. & Kinney, J. B. Logomaker: Beautiful Sequence Logos in Python. Bioinformatics 36, 2272–2274 (2020).

3. Jumper, J. et al. Highly Accurate Protein Structure Prediction with AlphaFold. Nature 596, 583–589 (2021).

4. Mirdita, M. et al. ColabFold: Making Protein Folding Accessible to All. Nat. Methods 19, 679–682 (2022).

5. Rao, R. M. et al. MSA Transformer in Proc. 38th Int. Conf. Mach. Learn. 139 (PMLR, 2021), 8844–8856.

6. Shirts, M. R. & Chodera, J. D. Statistically Optimal Analysis of Samples from Multiple Equilibrium States. J. Chem. Phys. 129, 124105 (2008).

7. Ding, X. Bayesian Multistate Bennett Acceptance Ratio Methods. J. Chem. Theory Comput. 20, 1878–1888 (2024).

8. Minh, B. Q. et al. IQ-TREE 2: New Models and Efficient Methods for Phylogenetic Inference in the Genomic Era. Mol. Biol. Evol. 37, 1530–1534 (2020).

9. The UniProt Consortium. UniProt: The Universal Protein Knowledgebase in 2025. Nucleic Acids Res. 53, D609–D617 (2025).

10. Shen, Y. & Bax, A. SPARTA+: A Modest Improvement in Empirical NMR Chemical Shift Prediction by Means of an Artificial Neural Network. J. Biomol. NMR 48, 13–22 (2010).

11. Cai, M., Ying, J., Lopez, J. M., Huang, Y. & Clore, G. M. Unraveling Structural Transitions and Kinetics along the Fold-Switching Pathway of the RfaH C-Terminal Domain Using Exchange-Based NMR. Proc. Natl Acad. Sci. USA 122, e2506441122 (2025).

12. Wishart, D. S., Bigam, C. G., Holm, A., Hodges, R. S. & Sykes, B. D. 1H, 13C and 15N Random Coil NMR Chemical Shifts of the Common Amino Acids. I. Investigations of Nearest-Neighbor Effects. J. Biomol. NMR 5, 67–81 (1995).

13. Kabsch, W. & Sander, C. Dictionary of Protein Secondary Structure: Pattern Recognition of Hydrogen-Bonded and Geometrical Features. Biopolymers 22, 2577–2637 (1983).

